# Orthogonal Memory Routing Preserves Long-range Regulatory Signals in DNA Sequence Models

**DOI:** 10.64898/2026.12.08.772424

**Authors:** Bruce Changlong Xu, Han Zhu, Min Seo Kim

## Abstract

Long sequence contexts benefit genomic models only if regulatory signals survive across intervening DNA. Yet in self-supervised recurrent models, pervasive background updates align along shared state directions, overwriting distal enhancer signals even as model scale increases. Here we introduce orthogonal memory routing (OrthoDNA), which isolates regulatory, insulator and background updates into mutually orthogonal memory subspaces paired with un-gated promoter readout at a matched write budget. Across scales up to one billion parameters, OrthoDNA preserves single-base perturbations across hundreds of kilobases, prevents context dilution as windows expand, and transfers to linear-attention and non-genomic recall tasks. Across held-out eQTLs, multi-cell CRISPRi screens, and immune and cardiovascular cohorts, OrthoDNA improves distal variant interpretation and links enhancers to target genes past closer bystanders. Scaling linearly to megabase windows on one GPU, OrthoDNA provides a compact, label-efficient complement to large multi-omics transformers.

## Introduction

A genetic variant need not act on its nearest gene^1–3^. In single-cell CRISPR interference screens, validated enhancers lie a median of 24.1 kb from their target transcription start site (TSS) and skip at least one closer expressed promoter in 33% of pairs^4^, while across fine-mapped complex-trait loci lead variants sit a median of ∼36 kb from the closest TSS^5^ and 23–40% of nominated causal genes are not the nearest annotated gene^6,7^. Single-cell eQTL studies across 1.27 million peripheral blood mononuclear cells (26,597 independent cis-eQTLs across 14 immune cell types) and over 500,000 memory T cells (where roughly one-third of cis-eQTLs are cell-state dependent) similarly show that context-specific and disease-colocalizing regulatory variants frequently act through distal enhancers rather than proximal promoters^8,9^.

This genome geometry creates a sharp tension for sequence models. A model must resolve single-base edits inside 5–15 bp motifs while carrying the resulting signal across DNA that is 49.8% repetitive^10–12^. Supervised multi-omics transformers such as Enformer^13^, Borzoi^14^ and AlphaGenome 1 and 2^15,16^ excel at regional epigenomic prediction inside 197 kb to 1 Mb windows. Yet transmitting single-variant effects to distant promoters beyond 100–250 kb remains difficult, and quadratic attention alongside thousands of training tracks limits scalability^15^. Self-supervised single-base models scale linearly through recurrences or long convolutions^17–24^. However, Feng et al.^25^ showed that expanding context from 2–6 kb to 131 kb actually hurts candidate causal variant accuracy through context dilution.

In a linear-time recurrence, most nucleotides between an enhancer and its target promoter carry no information about that specific regulatory pair, so self-supervised pretraining is dominated by background DNA. When updates write along a shared direction in state space, each intervening base partially overwrites earlier enhancer signals and erases the perturbation before it reaches the promoter. Here we introduce orthogonal memory routing (**OrthoDNA**), which partitions recurrent state into mutually orthogonal regulatory, insulator and background subspaces at a matched write budget and pairs directional Householder writes with un-gated promoter readout. We test whether orthogonal subspace partitioning prevents write-key collapse up to 1.01B parameters, overcomes context dilution across 1 Mb windows relative to supervised multi-omics transformers including AlphaGenome 1, and prioritizes distal target genes across held-out human loci and primary immune and cardiovascular cohorts.

## Results

### Fine-mapped human eQTLs frequently bypass the nearest gene

Across 13,486 unique fine-mapped GTEx v8 variant–gene pairs (PIP ≥ 0.85; 34,956 tissue–variant–gene pairs across 49 tissues), 37.2% lie more than 30 kb from their target TSS (83.9% >1 kb, 16.4% >100 kb and 7.7% >250 kb), 58.3% do not act on the nearest annotated gene (38.8% among protein-coding genes, versus 56.1% and 42.6% for distance-matched random pairs), and pairs beyond 30 kb span a median of 2 intervening genes (interquartile range [IQR] 1–6; Fig. 1a,b).

**Fig. 1.**
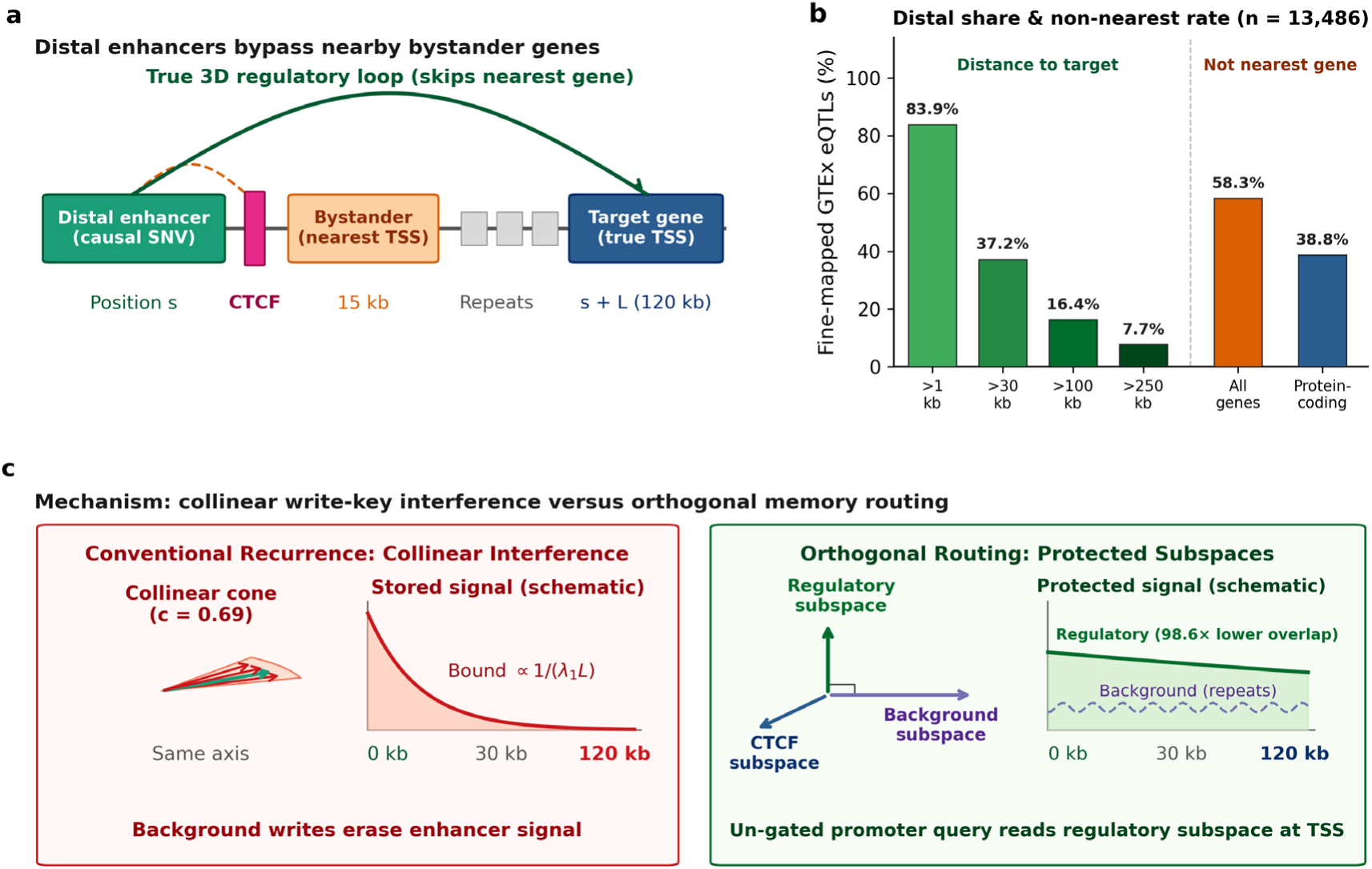
Distal gene regulation motivates protected memory in DNA sequence models. **a**, A regulatory variant in a distal enhancer at position *s* regulates a target promoter at *s* + *L* (30–250 kb away) across repetitive intergenic DNA while bypassing a closer bystander gene insulated by a CTCF boundary. **b,** Distance from the variant to its target TSS (>1, >30, >100 and >250 kb) and fraction of pairs in which the target is not the nearest gene across 13,486 unique fine-mapped GTEx v8 variant–gene pairs (PIP ≥ 0.85; 34,956 tissue–pair records across 49 tissues). Non-nearest rates are shown for all GENCODE genes and protein-coding genes; pairs >30 kb span a median of two intervening genes (interquartile range, 1–6). **c,** In a conventional delta recurrence (left), pretraining aligns write keys into a collinear cone, so intervening updates contract stored enhancer signals (principal-mode bound ∝ 1/(*λ*_1_*L*)). In orthogonal memory routing (right), regulatory, insulator and background updates occupy orthogonal subspaces at matched write strength *β̄*, and un-gated promoter queries read the regulatory subspace directly.

### Write-key interference and single-locus memory tomography

To understand why recurrent DNA models lose distal perturbations, we analyzed how intervening nucleotides transform a stored enhancer state inside a gated Householder delta recurrence^20,22^. At each base *t*, the state matrix *S_t_* ∈ ℝ*^K^*^×*V*^ updates with unit key *k_t_*, value *v_t_*, write strength *β_t_* and retention *α_t_*:

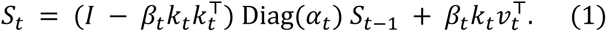

If intervening keys have second-moment matrix *M* = 𝔼[*k_t_k_t_*^T^] with largest eigenvalue *λ*_1_, the principal eigenmode contracts at rate (1 − *λ*_1_*β̄*)*^L^*. For any homogeneous write rate *β̄*, principal-mode recovery at distance *L* obeys

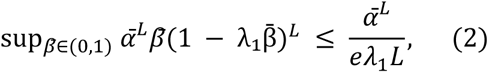

with interior optimum β̄* = 1/(*λ*_1_L) for the exponential envelope and *1/[λ*_1_(L *+ 1)]* at finite L (Methods and Supplementary Note 1). In pretrained bidirectional gated delta models (BiKDA), self-supervised training collapses write keys into a narrow cone (*λ*_1_ = 0.83, cross-overlap *ĉ*_cross_ = 0.69). This alignment wipes out the principal component within a kilobase, erasing 84% of stored query signal within 1 kb and leaving only a 0.4% transverse-mode residual by 246 kb (Supplementary Table 13). Because overlap is nearly identical on repetitive (0.693) and non-repetitive (0.690) DNA, masking RepeatMasker updates at matched write strength leaves 8 kb survival unchanged (Supplementary Table 1).

Orthogonal memory routing breaks this interference without changing the mean write strength (*β̄* = 0.01793). Each head splits its key space into orthogonal regulatory and background subspaces, ℝ*^K^*= *V*_reg_ ⊕ *V*_bg_ (or adds a third insulator subspace), weighted by local regulatory probability *p_t_*:

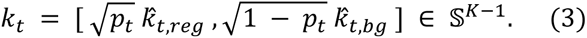

Every key stays unit-normalized while background writes enter *V*_bg_ ⊥ *V*_reg_. Throughout the paper we focus on two configurations (Extended Data Table 1). **OrthoDNA-Unsup** uses unsupervised sequence novelty with zero biological labels to test mechanism and scaling. **OrthoDNA** pairs a regulatory and CTCF router trained on the 13 training autosomes with un-gated promoter readout, evaluated from test-time DNA sequence alone or with reference chromatin tracks.

Tracking a single held-out enhancer–promoter span makes this protection visible base by base (Fig. 2). At the chr8 K562 CRISPRi locus *LINC00534*, a causal enhancer lies 23.9 kb from its target promoter across 57% RepeatMasker DNA (Fig. 2a). Driven solely by unsupervised 65 bp sequence novelty at matched write strength (Fig. 2b), BiKDA and Focal-gate lose over 95% of the enhancer signal before reaching the promoter (0.022 and 0.041 survival; Fig. 2c). OrthoDNA-Unsup cuts cross-overlap 114-fold on this locus, sustaining 0.370 survival at the TSS (17-fold above BiKDA) and a 23-fold stronger 12-layer promoter perturbation. Inserting an ectopic 57 bp CTCF cassette at the midpoint attenuates the protected signal by 95% at the boundary, whereas a neutral spacer leaves transport intact (Fig. 2d).

**Fig. 2.**
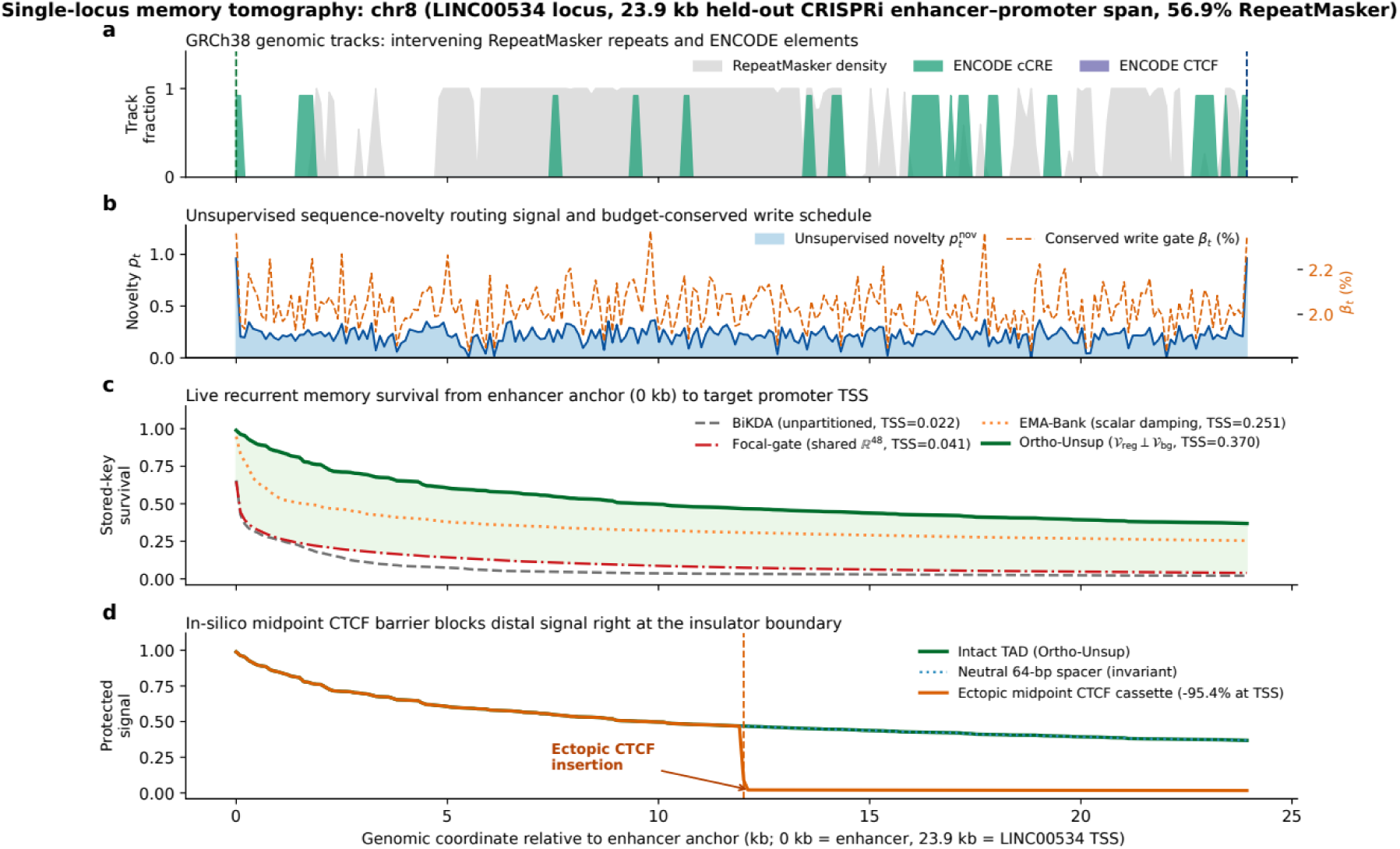
Single-locus 12-layer memory tomography on a held-out human enhancer–promoter span. **a**, GRCh38 RepeatMasker density (56.9%), ENCODE cCREs and CTCF sites across the 23.9 kb held-out positive K562 CRISPRi locus *LINC00534* (chr8; 0 kb, enhancer anchor; 23.9 kb, promoter TSS). **b**, Unsupervised 65 bp sequence-novelty routing probability *p_t_*^nov^ (left) and conserved write gate *β_t_* (right). **c**, Layer-0 stored-key survival from the enhancer anchor to the target TSS for unpartitioned BiKDA (0.022), Focal-gate (0.041), EMA-Bank (0.251) and OrthoDNA-Unsup (0.370; seed 42). **d**, Inserting an ectopic 57 bp CTCF cassette at the span midpoint attenuates protected transport by 95.4% right at the insulator boundary, whereas a neutral spacer leaves transport unchanged.

### Orthogonal separation drives retention across training, geometry, capacity and domains

We next tested whether subspace separation itself, rather than novelty detection, scalar write gating or model initialization, drives long-range retention. In three-seed 12-layer continuation runs sharing identical parameter count (23.6M), zero biological labels, novelty signal and write budget (Extended Data Table 2), OrthoDNA-Unsup cuts key overlap 110-fold and raises 8 kb survival eightfold over Focal-gate (0.60 versus 0.07). On unfiltered chr7–10 K562 CRISPRi pairs (*n* = 431), genomic distance (−ln(1 + *d*)), unmodified BiKDA and OrthoDNA-Unsup all sit near 0.78 AUROC because proximal pairs dominate. Beyond 60 kb, however, OrthoDNA-Unsup separates clearly from matched Focal-gate (0.69 overall, 0.50 beyond 60 kb) and EMA-Bank (0.62 overall, 0.46 beyond 60 kb), reaching 0.67 beyond 60 kb and leading across non-overlapping confirmatory screens (Fulco tiling 0.80 versus 0.52–0.70; Gasperini, Schraivogel and Nasser^2,4,7,26^ 0.75 versus 0.62–0.67; Extended Data Table 2 and Extended Data Fig. 6c).

Training from random initialization rules out an initialization artifact (Fig. 3a and Supplementary Table 18). After 4,000 steps (131M nucleotides, three seeds), held-out span-MLM loss falls below random guessing (ln 4 = 1.386) to 1.321 in BiKDA and 1.350 in OrthoDNA-Unsup. Yet training BiKDA worsens key collapse (*λ*_1_: 0.30 to 0.68; overlap 0.18 to 0.52; 7.7 kb survival 0.095) and degrades zero-shot *B* = 1 five-cell transport from 0.48 to 0.41. OrthoDNA-Unsup holds *λ*_1_ = 0.12, overlap 0.0034 and survival 0.83, lifting >60 kb CRISPRi from 0.58 (step 0) to 0.75 versus 0.59 in BiKDA, Fulco tiling from 0.67 to 0.78 versus 0.65, and five-cell transport from 0.57 to 0.64.

**Fig. 3.**
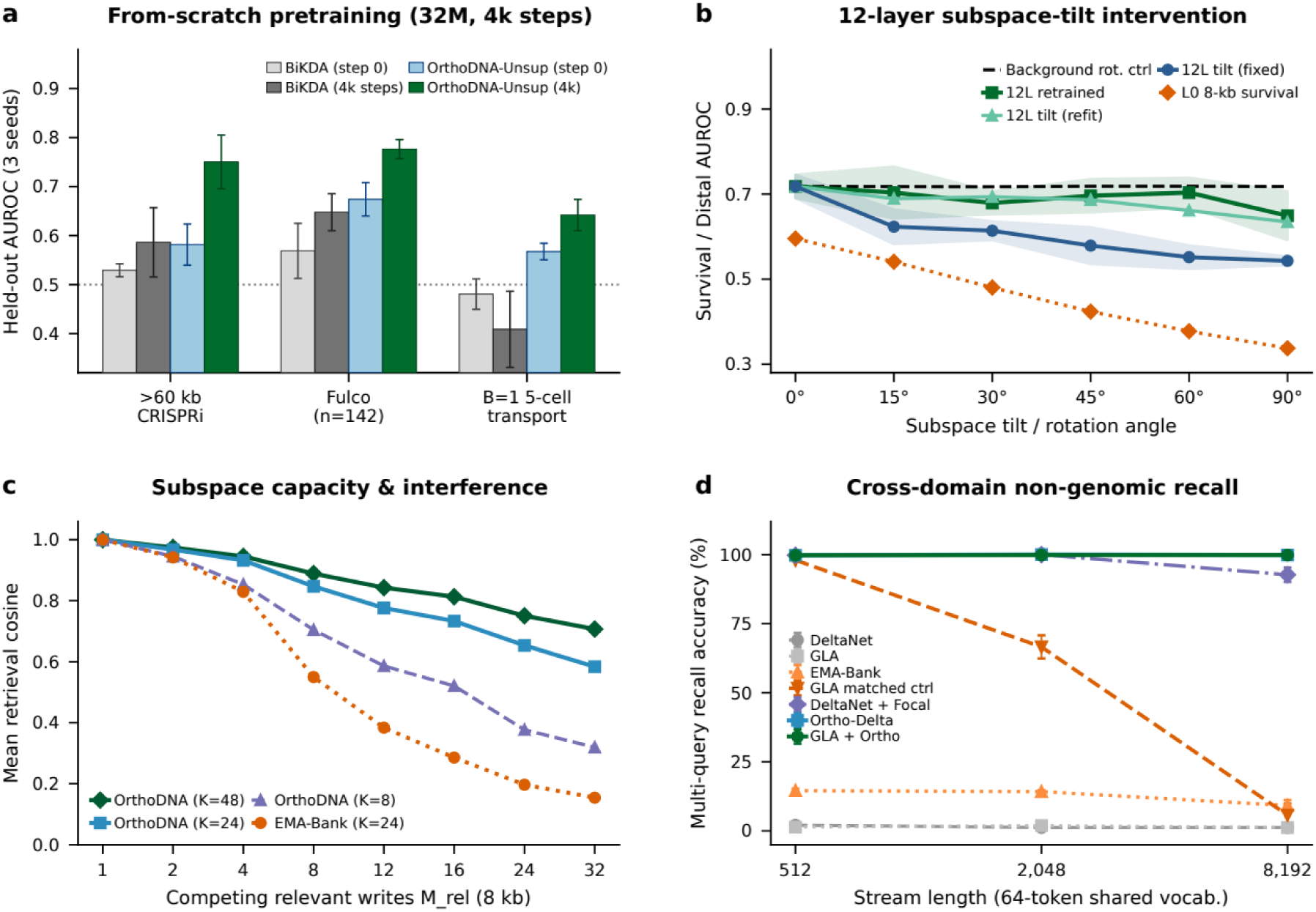
Mechanistic arc: from-scratch learning, geometric tilt, subspace capacity and cross-domain recall. **a**, Three-seed from-scratch pretraining (32M parameters, 4,000 steps, 131M nucleotides on 13 training chromosomes) versus step-0 random initialization across held-out >60 kb K562 CRISPRi (*n* = 229), Fulco tiling (*n* = 142) and zero-shot *B* = 1 five-cell enhancer transport (*n* = 212). **b**, Three-seed 12-layer subspace-tilt intervention (*θ* ∈ {0°..90°}; bands, ±1 s.d.) comparing Layer-0 8 kb survival and distal (≥20 kb) CRISPRi AUROC for frozen forward passes, retrained 12-layer backbones and within-background control rotations. **c**, Mean retrieval cosine across competing relevant writes (*M*_rel_ = 1..32) and regulatory subspace widths (*K*_reg_ = 8, 24, 48) at 8 kb background length (*n* = 64 trials). **d**, Cross-domain multi-query associative recall across seven three-layer recurrences (*n* = 3 seeds) buried in 95–99.8% correlated distractors over a shared 64-token vocabulary out to 8,192 tokens.

Tilting the background subspace toward the regulatory subspace from 0° to 90° across all 12 layers directly tests causality (Fig. 3b and Supplementary Table 14). Increasing overlap steadily cuts Layer-0 8 kb survival from 0.60 to 0.34 and drops frozen-weight distal (≥20 kb) CRISPRi AUROC from 0.72 to 0.54. Retraining all 12 layers at each fixed angle largely compensates up to 60° (0.70 overall) before falling at 90° (0.65 overall, 0.60 beyond 60 kb), whereas rotations confined within the background subspace leave accuracy invariant at 0.72.

Protected memory also reveals a clear finite-capacity boundary (Fig. 3c). For a single relevant anchor across 8 kb of background, both EMA-Bank (0.83) and OrthoDNA (0.87) prevent washout. Once competing relevant writes reach eight items in a 24-dimensional slot, scalar damping in EMA-Bank erodes earlier writes (0.52 mean cosine; 0.07 on the first write), whereas directional Householder updates sustain 0.82 before declining gradually beyond slot dimension. On high-write-density genomic spans, EMA-Bank falls from 0.65 to 0.48 AUROC while OrthoDNA holds 0.74, and keeping a ≥24-dimensional regulatory slot avoids crowding seen in 16-dimensional splits (Extended Data Fig. 2). A ten-feature baseline diagnostic built from overlap, survival and write load predicts per-locus paired benefit out-of-sample (Brier r = 0.33–0.35 and log-loss r = 0.36–0.37, n = 1,124; Extended Data Fig. 6a and Supplementary Table 23), enabling closed-loop gating and dynamic rank expansion (Extended Data Fig. 7a,b).

The same interference mechanism transfers across recurrent families and non-genomic sequences (Fig. 3d and Extended Data Table 2). On dual-objective multi-query recall^27^ buried in 95–99.8% distractors sharing a 64-token vocabulary, unpartitioned DeltaNet (1%), native gated linear attention (GLA, 1%)^28^, EMA-Bank (9%) and a matched non-orthogonal GLA control (6%) all collapse by 8,192 tokens, whereas Focal-gated DeltaNet reaches 92.7% and orthogonal partitioning sustains 99.8% in both DeltaNet and GLA. In 12-layer bidirectional GLA on ≥20 kb DNA (*n* = 360), adding orthogonal partitioning atop matched non-orthogonal controls lifts enhancer-perturbation transport AUROC from 0.55 to 0.69 (0.76 ensemble; +0.19 paired gain), and scalar-decay Bi-GDN^22^ improves from 0.52 to 0.58 (Extended Data Table 2).

### OrthoDNA preserves single-base signals across 250 kb and prevents context dilution

We next asked whether protected subspace memory resolves the classic genomic trade-off between single-base motif resolution and long-range reach without suffering context dilution (Fig. 4). Across intact 262 kb held-out windows, OrthoDNA-Unsup and OrthoDNA hold cross-overlap below the single-subspace floor 1/*K* (0.005–0.012 versus 0.70 in BiKDA) and sustain 12- to 23-fold higher survival at 246 kb (Fig. 4a and Extended Data Figs. 2, 3). By contrast, unpartitioned foundation models lose over 96% of perturbation magnitude within 1–10 kb (Supplementary Table 6).

**Fig. 4.**
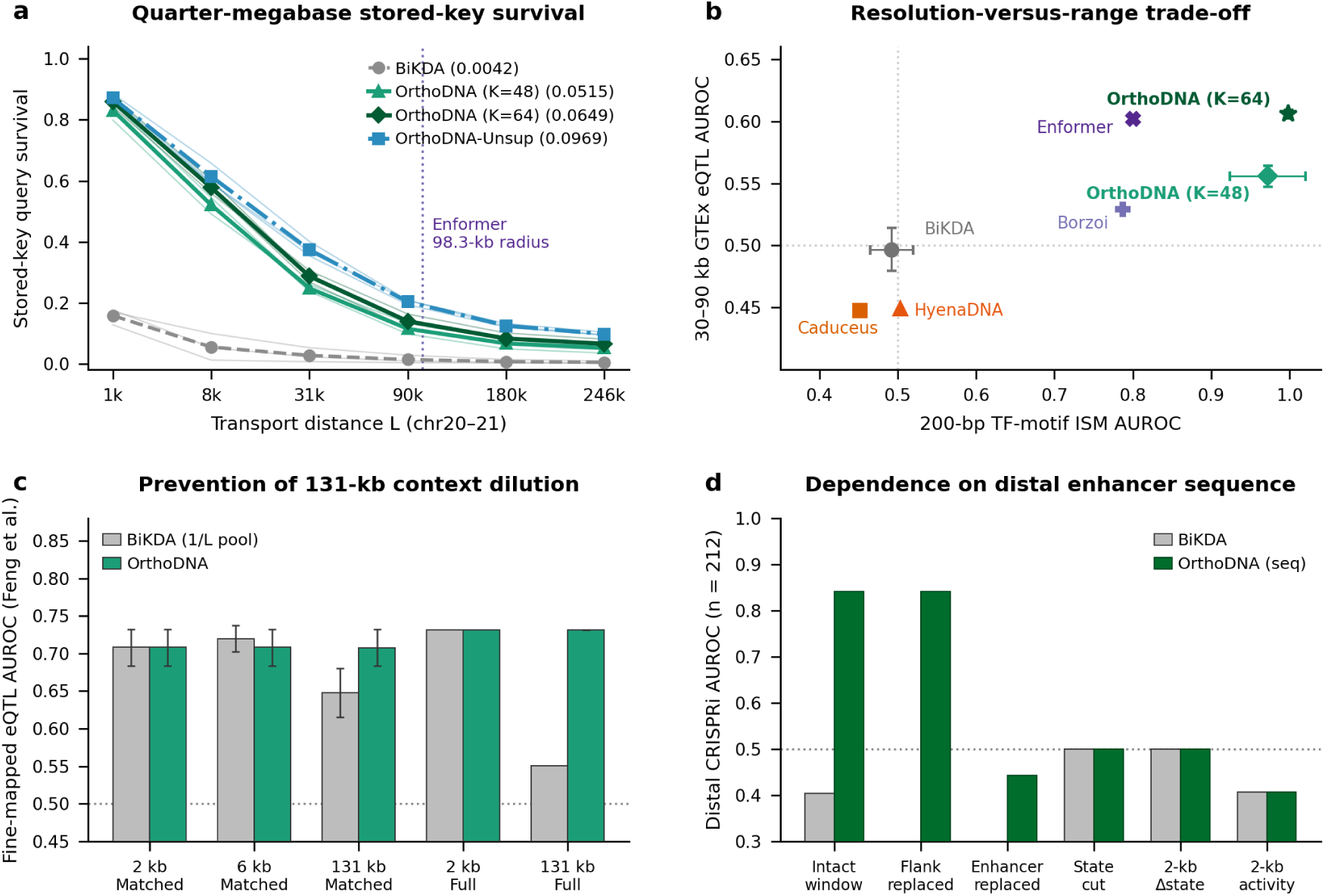
Long-range signal retention, single-base motif resolution, context-dilution mitigation and distal enhancer dependence. **a**, Stored-key survival from 1 kb to 246 kb across intact 262 kb windows on held-out chr20–21 (*n* = 3 seeds; dotted line, Enformer’s 98.3 kb one-sided radius). **b**, Joint 200 bp transcription-factor motif mutagenesis AUROC versus held-out 30–90 kb GTEx fine-mapped eQTL AUROC (chr7–10, *n* = 1,160; error bars, ±1 s.d.). **c**, Mitigation of 2 to 131 kb context dilution on the Feng et al.^25^ benchmark comparing BiKDA (1/*L* mean pooling) with OrthoDNA across both the matched cohort (Matched, *n* = 2,213) and the full Feng et al. leaderboard split (Full, *n* = 3,775). **d**, Sequence-replacement and cropping controls across *n* = 212 held-out distal (≥10 kb) five-cell CRISPRi pairs comparing full intact windows, matched flank replacement, distal enhancer replacement, midpoint state-cut, 2 kb promoter-only state difference (Δstate) and single-pass 2 kb promoter activity.

Combining orthogonal routing with a multi-scale motif head breaks the resolution-versus-range trade-off (Fig. 4b and Supplementary Tables 2–10). On held-out chromosomes, unpartitioned 1 bp models sit near chance on both 200 bp mutagenesis and 30–90 kb GTEx eQTLs, whereas binned transformers (Borzoi, Enformer) capture distal eQTLs (0.53–0.60) with moderate motif resolution (0.79–0.80). OrthoDNA matches Enformer on 30–90 kb eQTLs (0.61 zero-shot under paired reference-gate scoring, with nearly eightfold fewer parameters) while reaching 0.97–1.00 motif mutagenesis AUROC on held-out *HBB* LCR HS2 and *APOL1* enhancers (Extended Data Fig. 5).

OrthoDNA stops flanking DNA from diluting local signal while still using distal enhancer sequence when it matters (Fig. 4c,d). On the 2 to 131 kb benchmark of Feng et al.^25^, expanding context drops BiKDA from 0.73 to 0.55 (mirroring Caduceus-Ph, 0.65 to 0.58), whereas OrthoDNA holds at 0.73. In a single-pass (*B* = 1) 2 × 2 factorial ablation without reference-gate locking (*n* = 221 eQTLs; Extended Data Fig. 1c and Supplementary Table 19), BiKDA stays at 0.53 even with target-site readout and Symmetric-readout stays at 0.55, whereas OrthoDNA holds 0.63. Across 212 distal (≥10 kb) five-cell CRISPRi pairs, cropping to a 2 kb promoter window excludes the enhancer and leaves state-difference scoring at 0.50 (local promoter activity scores 0.41). Restoring the full window lifts sequence-only OrthoDNA to 0.84 versus 0.40 for BiKDA; replacing the 256 bp enhancer core collapses accuracy to 0.44 and a midpoint state-cut yields 0.50, whereas replacing a matched midpoint flank leaves accuracy at 0.84 (Fig. 4d). Expanding TSS expression windows from 1 kb to 98 kb on chr7–10 (*n* = 320) raises correlation by Δ*r* = +0.14 versus +0.03 in BiKDA.

### Billion-parameter ab initio scaling, 1 Mb horizon and comparison with AlphaGenome 1

A central question for any architectural mechanism is whether standard models outgrow key collapse at billion-parameter scale, and how compact orthogonal models compare directly against large supervised multi-omics transformers. We therefore trained matched 300M (2.05B tokens) and 1.01B-parameter (2.10B tokens) models from scratch across two seeds on the 13 training chromosomes at 8,192 bp context (Fig. 5a and Supplementary Table 21). At 1.01B parameters, held-out span-MLM loss converges well below random guessing to 1.249–1.271. Yet unpartitioned BiKDA-1B collapses even more severely than at 32M (*λ*_1_ rising from 0.68 at 32M to 0.83 at 300M and 0.88 at 1.01B; 246 kb survival 0.028). By contrast, both zero-label OrthoDNA-Unsup-1B (*λ*_1_ = 0.13, 7.7 kb survival 0.83, 246 kb survival 0.209, unforced Fulco tiling 0.81) and cCRE-routed OrthoDNA-1B (*λ*_1_ = 0.05, two-seed mean MLM loss 1.260 [1.271 and 1.249], mean 246 kb survival 0.162 [0.111 and 0.212], held-out cCRE-versus-repeat AUROC 0.70) prevent collapse natively at billion-parameter scale, with seed-to-seed router variance reflecting the ∼2.1 tokens-per-parameter training regime.

**Fig. 5.**
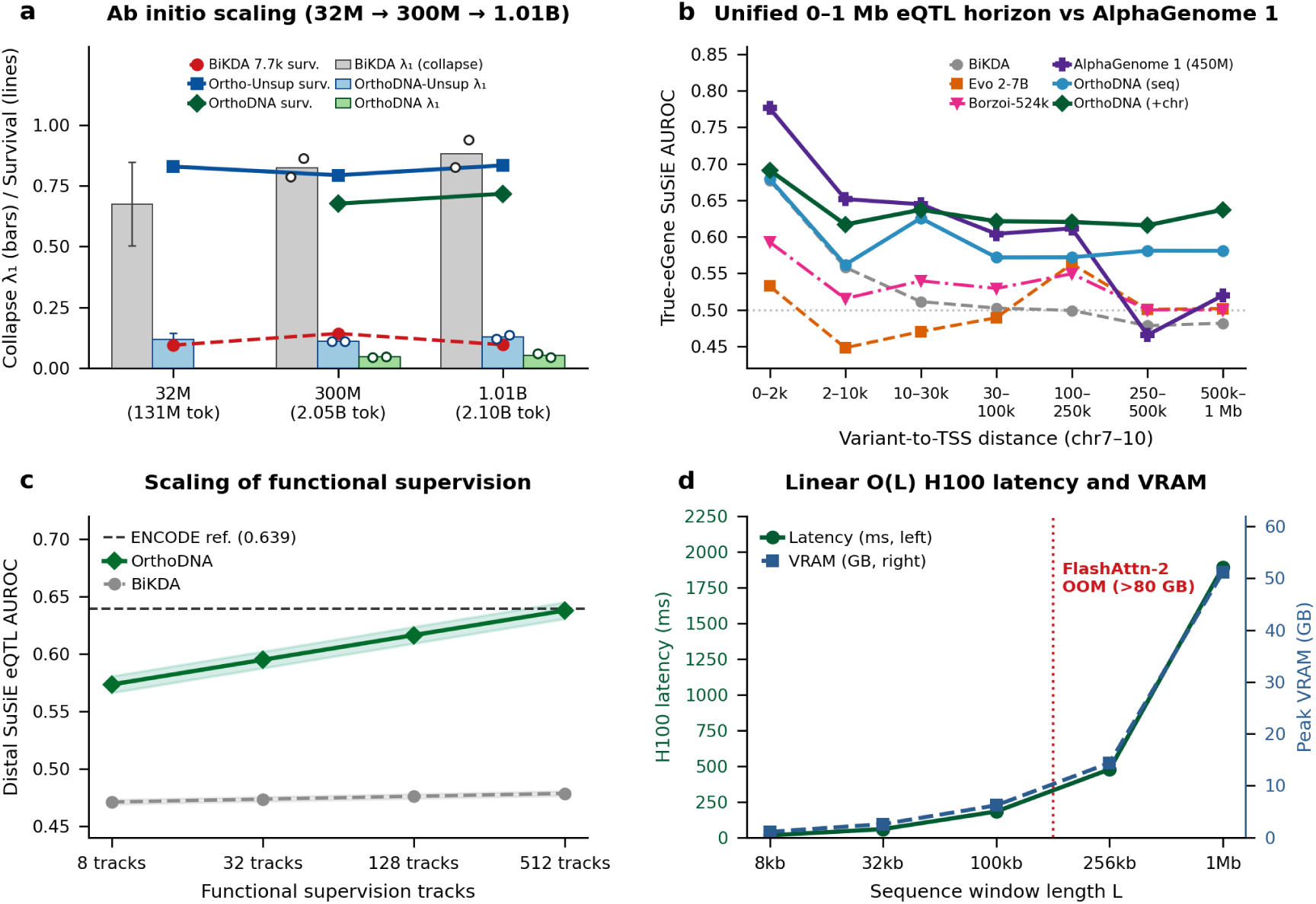
Billion-parameter ab initio scaling, unified 0–1 Mb horizon versus AlphaGenome 1, supervision scaling and linear H100 efficiency. **a,** Ab initio pretraining from 32M (131M tokens, *n* = 3 seeds) to 300M (2.05B tokens, *n* = 2 seeds) and 1.01B parameters (2.10B tokens, *n* = 2 seeds): bars show intervening key-cone collapse λ1(M_int_) (lower is better; error bars show ±1 s.d. at 32M [n = 3] and open circles show individual seeds at 300M and 1.01B [n = 2]); lines show 7.7 kb stored-key survival (higher is better). **b,** Unified continuous 0–1 Mb True-eGene SuSiE AUROC across seven distance bins on held-out chr7–10 comparing BiKDA, Evo 2-7B, Borzoi-524k, pretrained AlphaGenome 1 (450M, CAGE max TSS), OrthoDNA (sequence-only) and OrthoDNA (chromatin-conditioned). **c,** Scaling of functional supervision tracks (8, 32, 128 and 512) on held-out distal SuSiE AUROC across three seeds (shaded band, ±1 s.d.; dashed line, 0.64 pan-tissue ENCODE reference). **d,** Single-H100 latency (left) and peak VRAM (right) from 8 kb to 1 Mb compared with FlashAttention-2 memory limits.

We next benchmarked compact 24–33M OrthoDNA directly against Google DeepMind’s publicly released 450M AlphaGenome 1 model^15^, Borzoi^14^, Enformer^13^ and Evo 2-7B^19^ across the same held-out GRCh38 spans (Fig. 5b, Extended Data Table 3 and Supplementary Table 22). Trained across thousands of multi-omics tracks on 256 TPUv3 and 64 H100 chips, AlphaGenome 1 excels locally, reaching 0.78 on proximal 0–2 kb SuSiE eQTLs and 0.79 on Feng et al. variants across 16 kb to 1 Mb (note that all direct H100 benchmarks here evaluate the publicly released AlphaGenome 1 weights, whereas the newly introduced single-cell multitask AlphaGenome 2 [524 kb E2G horizon] is summarized separately in Extended Data Table 3 and was not directly benchmarked). Because OrthoDNA was trained strictly on 13 autosomes whereas Evo 2, Enformer, Borzoi and all-folds AlphaGenome 1 observed reference sequences spanning all human chromosomes (in addition to multi-assay track supervision for supervised models), our held-out benchmarks are conservative for OrthoDNA; all external models were evaluated zero-shot on reference-versus-alternate deltas without eQTL label training. Even so, OrthoDNA matched AlphaGenome 1 across 10–250 kb (0.59–0.64 sequence-only and 0.63 chromatin-conditioned versus 0.60–0.64 for AlphaGenome 1 CAGE TSS) while requiring an order of magnitude fewer parameters and no multi-omics distillation. Between 250 kb and 1 Mb (*n* = 398 chr7–10 pairs), AlphaGenome 1 retains local variant DNase sensitivity (0.62–0.65, averaging 0.64, which assigns the same score to every nearby gene) yet its target-TSS predictions drop to 0.47–0.52 across CAGE, RNA-seq and DNase TSS, reflecting loss of distal promoter transmission. OrthoDNA sustains 0.58–0.64 AUROC out to 1 Mb (Fig. 5b), scales linearly from 15.2 ms (1.09 GB) at 8 kb to 1.89 s (51.2 GB) at 1 Mb on one H100 where 1 bp FlashAttention-2 exceeds 80 GB at 256 kb (Fig. 5d), and scales monotonically from 0.57 to 0.64 AUROC as supervision grows from 8 to 512 tracks (Fig. 5c). Grafting an orthogonal head onto frozen Caduceus-Ph-131k lifts 7.7 kb survival 136-fold (0.692 versus 0.0051) and 1:1 distance-matched CRISPRi (0.632 versus 0.601), while showing that full distal accuracy requires native in-backbone routing (Extended Data Fig. 1d and Supplementary Table 20).

### Promoter-specific readout prioritizes target genes and aligns with 3D chromatin boundaries

Preserving a variant signal across hundreds of kilobases is useful in human genetics only if a model can tell which distant promoter responds and which variants within a locus drive that response. Across 0–250 kb held-out variants, OrthoDNA accuracy collapses to 0.48 when evaluated at the misassigned nearest TSS and to 0.50 under a midpoint state-cut, confirming promoter-specific transport. Visualizing a held-out >100 kb human disease locus illustrates how un-gated promoter readout links distal variants across intervening genes (Fig. 6a and Supplementary Table 22). At the held-out chr8 8q24.21 colorectal and prostate cancer super-enhancer (rs6983267), which lies 334.4 kb upstream of *MYC* (beyond both Enformer at 98.3 kb and Borzoi at 262.1 kb), OrthoDNA carries a 0.87 perturbation signal cleanly past the closer bystander *POU5F1B* (13.2 kb) to prioritize *MYC* Top-1 (6.1-fold above BiKDA at 0.14 and 57-fold above Symmetric-readout at 0.015). The same holds at the held-out chr10 atrial-appendage eQTL for *BMPR1A* (112.0 kb, SuSiE PIP = 0.80), where OrthoDNA carries 1.39 perturbation (10.1-fold above BiKDA) past closer *MMRN2* and *SNCG* bystanders to rank *BMPR1A* Top-1 (Supplementary Table 22).

**Fig. 6.**
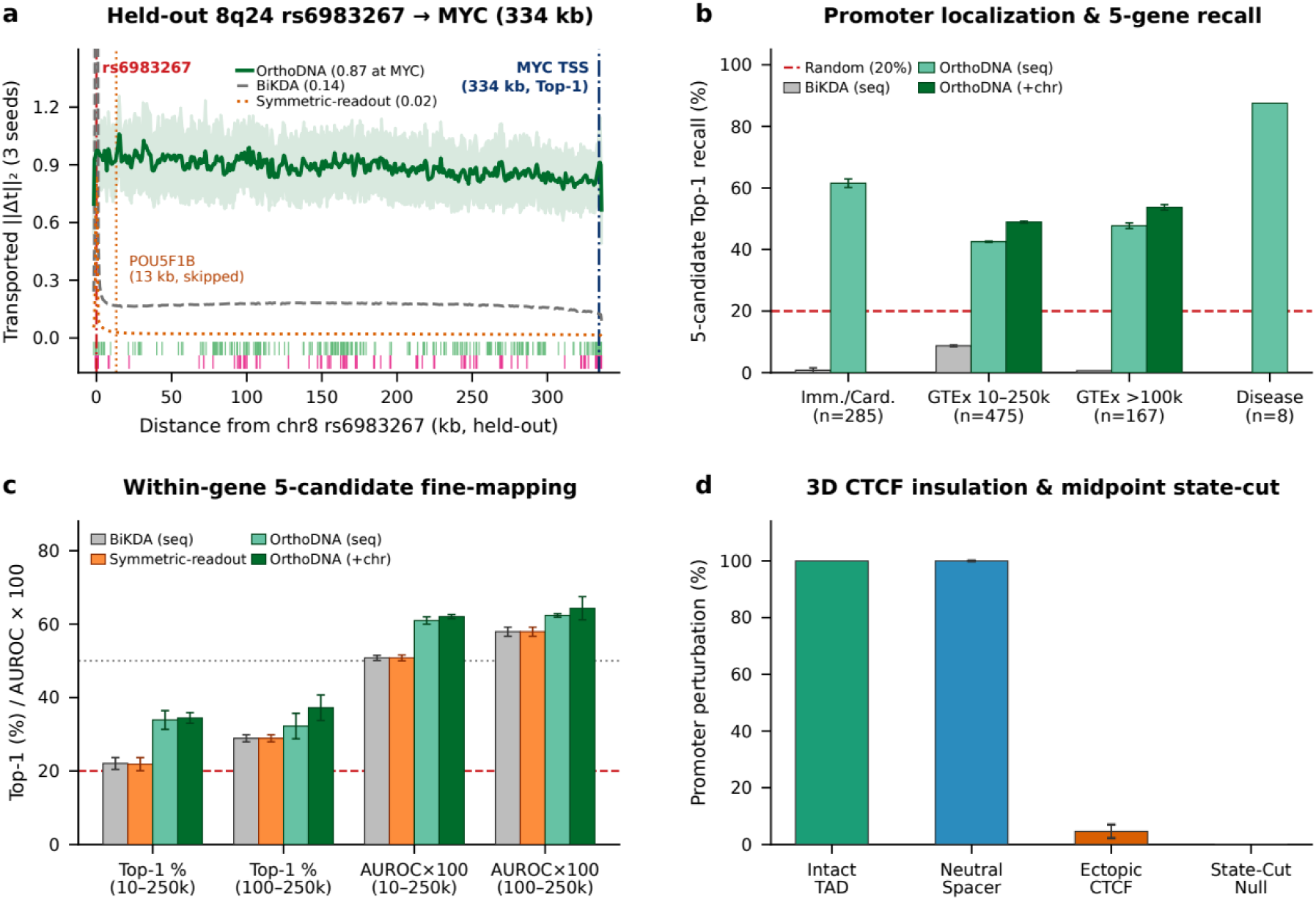
Held-out 334 kb clinical locus track, target-gene prioritization, within-gene fine-mapping and CTCF insulation. **a**, Three-seed 12-layer transported perturbation track ‖Δ*t*_accum_(*x*)‖_2_ across the held-out chr8 8q24.21 cancer super-enhancer locus (rs6983267 to *MYC*, 334.4 kb; bands, ±1 s.d.). OrthoDNA carries 0.87 perturbation past the closer bystander *POU5F1B* (13.2 kb) to prioritize *MYC* Top-1 (6.1-fold above BiKDA, 57-fold above Symmetric-readout); bottom ticks mark ENCODE cCREs (green) and CTCF sites (magenta). **b**, Five-candidate Top-1 recall (*n* = 3 seeds) at bystander loci across immune/cardiovascular promoter localization (*n* = 285; sequence-only OrthoDNA shown, chromatin-conditioned 62–65% in Supplementary Table 12), bulk GTEx five-gene ranking (*n* = 475 and *n* = 167; BiKDA sequence-only 9% shown, chromatin-conditioned 13% in Supplementary Fig. 8a) and illustrative >100 kb disease loci (*n* = 8; sequence-only OrthoDNA shown; dashed line, 20% random reference). **c**, Three-seed 12-layer within-gene five-candidate fine-mapping (one SuSiE PIP ≥ 0.85 versus four PIP ≤ 0.01 variants) Top-1 recall (%) and AUROC (×100) across distal 10–250 kb and 100–250 kb loci (dashed line, 20% random; dotted line, 50 AUROC). **d**, Transported promoter perturbation across 12–48 kb loci under intact DNA, a 64 bp neutral spacer, in-silico ectopic midpoint CTCF insertion (−95.4%) and midpoint state-cut.

Across cohorts, multiplying transported perturbation norm by sequence-inferred or chromatin-conditioned promoter accessibility prioritizes nominated target genes well above the 20% random reference (Fig. 6b). On 285 immune and cardiovascular bystander loci, BiKDA collapses onto the proximal bystander (0.8% Top-1), whereas OrthoDNA prioritizes the nominated eGene in 56–62% of loci from sequence alone and 62–65% with chromatin conditioning. Across 475 bulk GTEx bystander loci, it ranks the nominated eGene first in 43% (sequence) and 49% (chromatin) of loci, and in 7 of 8 illustrative >100 kb disease loci, versus nearest-TSS (0.4% on bystander loci; 14% across all unstratified 10–250 kb pairs), BiKDA (9% sequence; 13% chromatin) and Activity-by-Contact^2,7^ (29%). Sequence-only gain over a modal distance-rank heuristic (40%) is modest on unstratified sets, whereas rank-balanced macro recall reaches 45–51% versus the 25% single-rank ceiling (Supplementary Table 16). Within held-out 10–250 kb five-candidate genes (n = 180 distal genes out of n = 278 across 0–250 kb; one PIP ≥ 0.85 versus four PIP ≤ 0.01 SNVs; Fig. 6c and Supplementary Table 11), OrthoDNA lifts three-seed Top-1 recall from 22% (BiKDA and Symmetric-readout) to 34% (37% at 100–250 kb) and AUROC from 0.51 to 0.61–0.62 (0.64 at 100–250 kb).

Long-range transport also aligns with annotated 3D chromatin contacts and insulation (Fig. 6d and Supplementary Table 16). On 519 test ENCODE ChIA-PET/Hi-C loops^12,29^, OrthoDNA reaches 0.88 AUROC versus 0.59 for BiKDA and 0.85 without CTCF, matching an explicit CTCF-count baseline (0.88); on 296 cross-insulator decoys it reaches 0.92 versus 0.91. In-silico ectopic midpoint CTCF insertion blocks 95% of distal signal (26-fold recovery on excision; Extended Data Fig. 4), while dual-enhancer co-activation retains 81% versus 22% in BiKDA.

### Confirmatory CRISPRi, immune and cardiovascular cohorts and repetitive regulatory syntax

Finally, we tested whether OrthoDNA generalizes to independent perturbation screens, primary immune and cardiovascular eQTL cohorts and repeat-embedded regulatory DNA (Extended Data Figs. 1, 6). On the non-overlapping confirmatory K562 CRISPRi cohort (*n* = 667), OrthoDNA-Unsup reaches 0.75 *z*-standardized pooled AUROC versus 0.54 (Focal-gate), 0.53 (EMA-Bank) and 0.65 (BiKDA), recovering 20/50 top-ranked positives versus 6–14 for controls (Extended Data Fig. 6c,d and Supplementary Table 15). Across the five-cell ENCODE CRISPRi benchmark (Extended Data Fig. 1a), OrthoDNA lifts held-out AUROC from 0.51 (BiKDA) and 0.47–0.52 (Borzoi, Enformer) to 0.78 (sequence) and 0.84 (chromatin), matching 450M AlphaGenome 1 overall (0.79 CAGE max pooled, 0.74 equal-cell; 0.55–0.56 on HCT116 and WTC11) and reaching 0.85–0.97 in zero-shot transfer to four unseen cell types.

Across 570 distal variants (523 unique; 234 independent 500 kb loci) spanning 25 immune-cell datasets^8,9,30,31^ and four bulk GTEx cardiovascular tissues evaluated on unbroken GRCh38 spans (Extended Data Fig. 1b and Supplementary Table 12), native 1 bp baselines stay near chance (0.50–0.53) and AlphaGenome 1 target-TSS readout reaches 0.52 (CAGE max TSS) to 0.59 (RNA max TSS), whereas OrthoDNA reaches 0.62 from sequence alone (locus-clustered 95% CI 0.56–0.68) and 0.66 with chromatin (0.61–0.71), comparable to the pan-tissue ENCODE reference (0.65; 0.61–0.70; Unbroken-570 cohort). Control ablations clarify the division of labor: without recurrence, the local 513 bp 32-track router’s reference-versus-alternate delta scores 0.48 (0.50 for scalar potential delta), whereas static reference cCRE activity at the variant site reaches 0.65 (analogous to AlphaGenome 1’s 0.68 local variant DNase) but is promoter-blind and assigns the same score to every nearby gene; zero-label symmetric OrthoDNA-Unsup scores 0.51 (Supplementary Table 12), showing that Unbroken-570 target-TSS discrimination requires pairing regulatory routing with un-gated recurrent transport. A 1 bp census of GRCh38 shows that 31.2% (88.4 Mb) of ENCODE cis-regulatory bases lie inside RepeatMasker repeats (Supplementary Fig. 9); gating by regulatory syntax preserves discrimination across young primate repeats (0.64 sequence, 0.74 chromatin versus 0.53 BiKDA) and resolves the held-out chr11 β-globin (*HBB*) HS2 GATA motif and CTCF boundaries while routing RepeatMasker DNA into the background subspace (Extended Data Fig. 5).

## Discussion

Nominal context length does not guarantee that a sequence model preserves long-range biological information. When self-supervised recurrences train on genome-scale DNA dominated by intervening background sequence, unconstrained writes collapse into a directional cone, a failure that worsens rather than disappears as models scale up to 1.01B parameters. Prior analyses of sub-quadratic sequence models have shown that compressing long contexts into a fixed-size recurrent state creates an associative-recall bottleneck relative to full attention^27,32^. Genomic pretraining makes this bottleneck far more acute than natural language: over a four-nucleotide alphabet whose k-mer spectrum is heavily skewed toward low-complexity intergenic sequence^10,33^, masked-token objectives reward reusing a shared principal write axis across millions of background bases. Routing regulatory, insulator and background updates into orthogonal subspaces eliminates this interference in both continuation and ab initio pretraining, transferring across delta, additive and non-genomic recurrences while remaining governed by passive decay and finite per-subspace capacity.

Our ablations also clarify why simpler memory modifications fall short on long genomic spans. Amplifying write gates at novel k-mers inside a shared state space (Focal-gate) or down-weighting annotated repeats leaves surviving updates collinear, so intervening writes still overwrite earlier enhancers under a fixed write budget. Even after splitting state into separate subspaces, replacing Householder updates^20–22^ with scalar exponential damping (EMA-Bank)^28,32^ uniformly erodes earlier enhancer writes whenever several regulatory elements sit upstream of the same gene. By retaining directional rank-one Householder updates inside the protected regulatory subspace, OrthoDNA avoids this uniform washout: each new enhancer write erases only along its own key direction, preserving multiple distinct upstream enhancers up to the rank of the regulatory subspace (Fig. 3c). At the readout stage, leaving promoter queries un-gated is equally important. In the 2 to 131 kb dilution benchmark^25^, symmetric gating multiplies the promoter query by local novelty or regulatory probability, which suppresses incoming distal signals at poised or low-complexity TSSs; un-gated readout queries the protected regulatory subspace directly and removes context dilution.

These architectural choices align closely with the organization of mammalian cis-regulatory DNA. Nearly one-third of human ENCODE candidate cis-regulatory nucleotides reside inside RepeatMasker transposable elements^11,12^, including primate-specific retrotransposons co-opted to supply lineage-specific transcription factor binding sites in immune and metabolic tissues^34^. Treating repetitive sequence as uniform noise therefore discards functional regulatory syntax, whereas routing by local motif and chromatin grammar retains exapted repeat enhancers while sending surrounding AT-rich repeats into the background subspace. Similarly, modeling CTCF sites through a sparse rectified reset rather than an unthresholded decay gate prevents small background probabilities from accumulating across tens of kilobases while still blocking cross-boundary signal transport. At the same time, a one-dimensional rectified reset remains a simplified approximation of three-dimensional nuclear architecture, where boundary permeability is shaped dynamically by cohesin-mediated loop extrusion and convergent CTCF motif orientation^29,35^ and where promoter responsiveness also depends on intrinsic enhancer–promoter biochemical compatibility^36^.

For human genetics, preserving single-base perturbations across hundreds of kilobases addresses a core non-coding bottleneck where LD-correlated variants, multiple candidate genes and cell-state specificity obscure distal mechanisms. This long-range regime is particularly relevant for complex human traits because genome-wide association hits are enriched at distal enhancers of selectively constrained genes that standard cis-eQTL mapping systematically under-discovers^5^. Direct comparison against 450M AlphaGenome 1^15^, Borzoi^14^ and Enformer^13^ shows how linear-time orthogonal memory complements large supervised multi-omics transformers. Models supervised across thousands of experimental tracks excel at proximal expression prediction and local variant chromatin scoring, yet their target-promoter readout decays beyond 250 kb even on chromosomes included in their training splits. Compact OrthoDNA models require no multi-omics distillation, sustain 1 bp promoter-directed transport out to 1 Mb on a single GPU and can be paired with local attention layers inside hybrid SSM–attention backbones^27,32^ (Extended Data Table 3).

In practice, target-promoter transport offers a sequence-based feature to link fine-mapped non-coding variants^3,37,38^ to effector genes when several bystander promoters sit closer to the candidate causal variant than the true target. Local chromatin accessibility or motif-disruption scores at the variant site assign the same value to every nearby gene and cannot tell which promoter responds, whereas combining transported state perturbations at each candidate TSS with promoter accessibility separates distal targets from proximal bystanders across primary immune and cardiovascular cohorts^8,9,30,31^ and complements integrative locus-to-gene pipelines^2,6,7^ in cell states lacking perturbation maps. Because single-GPU linear scaling makes megabase inference practical across tens of thousands of loci, companion full-GRCh38 deployment checkpoints (OrthoDNA-Full, 56.6M to 1.01B parameters across chr1–22 and chrX; Supplementary Table 24) trained alongside the held-out 13-autosome benchmark checkpoints are designed to support variant-to-gene prioritization and non-coding rare-variant burden analyses across population-scale whole-genome sequencing cohorts such as the UK Biobank^39^ and the All of Us Research Program^40^ without compromising benchmark reproducibility.

Several caveats apply to our results. First, while we validated native ab initio orthogonal routing up to 1.01B parameters on human chromosomes (2.1B tokens), scaling pretraining across multi-species alignments and evolutionary corpora^19,24,41^ remains to be tested and should both reduce seed-to-seed router variance at billion-parameter scale and combine deep evolutionary conservation with megabase transport. Second, our primary two-allele counterfactual score holds non-mutated write gates fixed to the reference sequence at inference. Uncoupled single-pass (*B* = 1) scoring of 1 bp distal variants still experiences downstream threshold jitter (0.54 AUROC at 24M, and a two-seed mean of 0.533 [up to 0.572] at 1.01B versus 0.486 [up to 0.501] in BiKDA-1B), and Euclidean state norms capture perturbation magnitude rather than signed cross-individual transcriptional direction, a known challenge even for supervised reference-trained sequence models^42^ that motivates smoother input-conditional routers and personal-genome expression heads. Third, translating nominated loci into biological or clinical findings requires both functional validation (endogenous CRISPRi, base editing or allele-specific expression measuring target and bystander genes^2,4^) and clinical validation in independent, ancestry-diverse genotyped cohorts^40^.

## Methods

### Backbone architecture and chunkwise WY solver

All native 12-layer delta models share an identical bidirectional backbone (*d*_model_ = 384, *H* = 8 heads per direction, value dimension *V* = 48), totaling 23.62M parameters at key dimension *K* = 48 and 32.51M at *K* = 64 (Extended Data Table 1). Each layer updates forward and reverse streams via equation (1) in *O*(*T*) time on NVIDIA H100 GPUs using a compact chunkwise WY solver with chunk size *C* = 64^21,22,43^. To separate transported regulatory state from single-step self-copying, each layer subtracts the instantaneous diagonal write (*q_t_*^T^*k_t_*)*β_t_v_t_* to form *t*_out_^(*ℓ*)^ and accumulates *t*_accum_ = ∑*_ℓ_*_=1_^12^ *t*_out_^(*ℓ*)^ alongside the residual hidden state *h_t_*.

When an anchor at position *s* writes a unit value along *k_s_*, the response evolves via the ordered product *P_s_*_,*s*+*L*_ = ∏*_t_*_=*s*+1_*^s^*^+*L*^ (*I* − *β_t_k_t_k_t_*^T^) Diag(*α_t_*). Under independent intervening keys with covariance *M*_int_, constant *β̄* and *ᾱ*, the principal eigenmode decays as *ᾱ^L^*(1 − *β̄λ*_1_)*^L^*≤ *ᾱ^L^*/(*eλ*_1_*Lβ̄*) (Supplementary Note 1). On real 262 kb windows (32 intact held-out chr20–21 spans), survival also reflects paired anchor-to-intervening cross-overlap *ĉ*_cross_ = 𝔼[(*k_t_*^T^*k_s_*)^2^] (which drops below the single-subspace floor 1/*K* = 0.0208 to 0.0051–0.0115 under orthogonal routing) and transverse eigenmodes, summarized by a descriptive multi-mode fit *Q̄*_spec_(*L*) matching measured survival within 7.1% from 1 kb to 245.8 kb (Supplementary Table 13). For Evo 2 spectral diagnostics, we extracted all 589,824 modal IIR filter poles across the nine long-convolution layers of unmodified Evo 2-7B (6.48B) and Evo 2-1B (1.11B)^19^, yielding exact modal half-lives of 468.3 bp and 582 bp.

### Pretraining corpus, continuation curriculum and ab initio scaling to 1.01B parameters

All pretraining, router supervision, linear probing and Platt calibration were restricted exclusively to 13 human GRCh38 autosomes (chr1–6, 12–16, 18 and 19; ∼1.62 Gb), holding out chr20–21 for validation and hyperparameter selection, chr7–10 as the primary fresh test split and chr11, 17, 22 and X as the secondary standard test split. DNA sequences were tokenized at single-nucleotide resolution with 50% reverse-complement augmentation under a self-supervised span-masked language modeling objective (2.5% center sampling rate with ±2 bp contiguous 5 bp masks, yielding ∼12% masked nucleotides per window). The initial 8,192 bp BiKDA backbone checkpoint was pretrained from scratch on the 13 training autosomes for 10,000 AdamW steps (peak learning rate 3 × 10−4, linear warmup over 200 steps with cosine decay, weight decay 0.01, β1 = 0.9, β2 = 0.95). For curriculum continuation runs across context windows of 8,192 bp, 32,768 bp, 98,304 bp and 262,144 bp (Supplementary Tables 1–10), matched 12-layer arms were initialized from the shared pretrained 13-autosome BiKDA checkpoint and trained identically across seeds 42, 43 and 44.

At 32.46M parameters (12 layers, *d* = 384, *H* = 8, *K* = 48), fresh randomly initialized models were trained from step 0 for 4,000 AdamW steps (131.1M nucleotides on the 13 training autosomes, *B* = 8, *L* = 4,096) across seeds 42–44, alongside an earlier 400-step (13.1M-nucleotide) sweep with unforced 15 bp convolutional routers (Fig. 3a and Supplementary Table 18). To test billion-parameter scaling, we trained 12 additional ab initio models using FSDP (‘SHARD_GRAD_OP’, bf16) and Hopper Triton chunkwise KDA kernels (‘fla.ops.kda.chunk_kda’, cosine 0.999988 versus FP32 WY) across two seeds (42 and 43) on the 13 training autosomes with 50% reverse-complement augmentation at *L* = 8,192: six 300M models (16 layers, *d* = 1,024, *H* = 16, *K* = 64; 2,600 steps, 2.05B tokens) and six 1.01B models (24 layers, *d* = 1,536, *H* = 24, *K* = 64; 4,000 steps, 2.10B tokens), comparing BiKDA, OrthoDNA-Unsup and OrthoDNA with a train-only learned cCRE router and dynamic-bracket write-budget bisection (Fig. 5a and Supplementary Table 21).

### Budget-conserved focal gating, orthogonal subspaces and sparse CTCF resets

Across all budget-conserved arms, the write gate *β_b_*_,*h*,*t*_ at sequence *b*, head *h* and base *t* is projected onto the exact per-sequence, per-layer, per-head mean write rate *β̄_b_*_,*h*_ of baseline BiKDA (β̄ = 0.01793 across all main 8 kb–262 kb and 32M–1.01B runs; Supplementary Table 1 also reports an earlier initial 8 kb budget-swap checkpoint at β̄ = 0.03203) by bisecting a monotonic logit shift *δ_b_*_,*h*_:

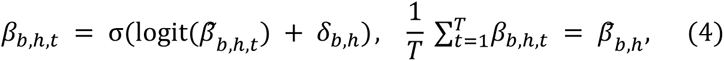

matching *β̄_b_*_,*h*_ to ≤5.22 × 10^−8^ across all 8 kb to 262 kb runs. For two-subspace routing (ℝ^48^ = *V*_reg_^(24)^ ⊕ *V*_bg_^(24)^), keys and queries are split into two 24-dimensional halves, mean-centered across the window, L2-normalized and weighted by √*p_t_* and √(1 − *p_t_*) as in equation (3). In OrthoDNA-Unsup, *p_t_* ∈ [0.002, 0.962] comes strictly from an unsupervised 65 bp sequence-novelty signal with zero biological labels, reducing expected incoherent overlap to (2/*K*)[*p_t_p_s_*+ (1 − *p_t_*)(1 − *p_s_*)] = 0.00166 at *K* = 48. In Reg-Ortho, *p_t_* combines a 129/513 bp cis-regulatory envelope with a 3/5/7/11 bp motif-core convolutional head supervised on vertebrate TF motifs and training-chromosome ENCODE DNase ∩ TFBS footprints.

In three-subspace routing, an unthresholded sigmoid CTCF gate (*p*_CTCF,*t*_ = σ(*ℓ*_CTCF,*t*_) with background floor *p̄*_bg_ ≈ 1.32 × 10^−3^ and decay boost *γ*_CTCF_ = 0.06) accumulates ∼2.43 nats of passive attenuation across 30,720 bp (exp(−2.433) = 0.088, reducing 30.7 kb survival from 0.379 to 0.033; Supplementary Note 1 and Supplementary Table 4). Sparse-CTCF therefore uses an asymmetric split *V*_enh_^(24)^ ⊕ *V*_prom_^(8)^ ⊕ *V*_bg_^(16)^ with a thresholded insulator reset Δ ln *α_t_*_,enh_ = −0.28 ReLU(*p*_CTCF,*t*_ − 0.35) so non-insulator bases incur zero added decay, restoring 30.7 kb survival 6.5-fold to 0.216. Unified-64d expands to *K* = 64 = 24_enh_ ⊕ 16_prom/CTCF_ ⊕ 24_bg_ (generalized to *K* ∈ {32, 48, 64, 96, 128} in the 3:2:3 capacity sweep in Supplementary Table 9) with query scaling √(*K*/48) and span-interior CTCF resets that protect anchor-proximal tethering peaks within ±512 bp.

### Asymmetric promoter readout, target-gene prioritization and within-gene fine-mapping

For fine-mapped eGene variant transport (Asym-Ortho at *K* = 48 and Unified-64d at *K* = 64), local write probabilities *p_t_* are produced inside a causal ≤513 bp receptive field by a shared 32-track functional head trained strictly on the 13 training chromosomes (0.7100 held-out mean AUROC across all compared arms). Thresholding *w_t_* = I[*p_t_* ≥ 0.50] makes the Householder operator strictly block-diagonal between *V*_enh_ and *V*_bg_. Every variant is scored zero-shot via two 12-layer passes on reference (*x*^ref^) and alternate (*x*^alt^) DNA: *s*_var_ = ‖*t*_accum_^alt^(*t*_TSS_) − *t*_accum_^ref^(*t*_TSS_)‖_2_, using un-gated queries *q_t_*_TSS,enh_ ∈ *V*_enh_ (versus gated √ *p_t_*_TSS,enh_ *q_t_*_TSS,enh_ in Sym-Ortho). To isolate recurrent channel transport across 10–250 kb from intervening write-gate jitter, the primary distal SNV protocol runs a paired counterfactual impulse probe that holds non-mutated write gates fixed to the reference trajectory; we separately evaluate strict single-sequence (*B* = 1) autonomous inference on intact GRCh38 spans with independent reference and alternate forward passes, no write locking and no coordinate forcing (Supplementary Table 11). Multi-candidate target-gene ranking scores candidate promoters *g* ∈ {1, …, 5} via

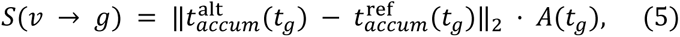

where *A*_seq_(*t_g_*) = *r̄_t_*_g_ + 0.8 *p̄_t_*_g_,_{Pol2,CAGE,H3K4me3}_ + 1.5 GC*_t_*_g_ + 4.0 CpG*_t_*_g_ over *t_g_* ± 256 bp (and *A*_chr_(*t_g_*) = 0.4 *A*_seq_(*t_g_*) + 1.8 *f̄*_32_(*t_g_*) in chromatin-conditioned mode), shared identically across all compared models. Five-candidate Top-1 target-gene recall (random = 20%) was evaluated on three held-out bystander benchmarks where the nearest TSS was not the nominated target (Fig. 6b and Supplementary Tables 12, 16, 22): (1) *n* = 285 immune (*n* = 249, binary true-over-nearest accuracy 78.7%) and cardiovascular (*n* = 36, binary accuracy 83.3%) bystander loci; (2) *n* = 475 bulk GTEx v8 bystander loci (*n* = 167 at >100 kb; *n* = 281 interior distance ranks R2–R4), comparing the nominated eGene against the four closest GENCODE v26 canonical TSSs on the same chromosome alongside nearest-TSS and Activity-by-Contact^2,7^ controls; and (3) *n* = 8 illustrative >100 kb disease loci (including unbroken base-by-base profiles at chr8 8q24.21 rs6983267 → *MYC* [334.4 kb], chr10 atrial *BMPR1A* [112.0 kb] and chr17 left-ventricular *RASD1* [119.2 kb]). Within-gene fine-mapping covered *n* = 278 held-out genes (1,390 SNVs: one SuSiE PIP ≥ 0.85 variant versus four PIP ≤ 0.01 variants sharing the same target TSS across five distance bins: *n* = 38 at 0–2 kb and *n* = 60 each at 2–10, 10–30, 30–100 and 100–250 kb, totaling *n* = 180 distal genes across 10–250 kb).

### Controlled subspace-overlap tilt, matched controls, Bi-GLA/Bi-GDN transfer and associative recall

To isolate subspace geometry across all 12 layers and three seeds (*s* ∈ {42, 43, 44}; Fig. 3b), we tilt the 24-dimensional background basis toward *V*_reg_ by *θ* ∈ {0°, 15°, 30°, 45°, 60°, 90°}. Using the anchor-free salience-weighted mean regulatory key *û_b_*_,*h*,reg_ and pretrained cone alignment *c*_0_ = 0.68, we define

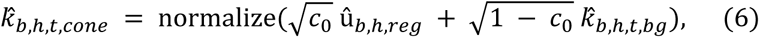

and renormalize the tilted 48-dimensional key at every nucleotide:

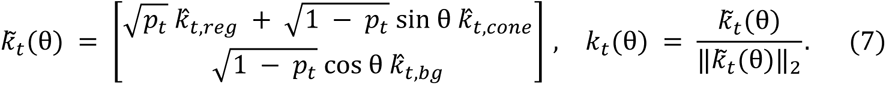

The combined basis span retains full rank 48 for *θ* ≤ 60° (cos *θ* ≥ 0.5) and collapses to rank 24 at *θ* = 90°. Four conditions were evaluated across 18 H100 runs (Supplementary Table 14): (i) Layer-0 recorded-transition replay on 32 intact chr20–21 windows holding *θ* = 0° gates fixed; (ii) frozen-checkpoint 12-layer tilted forward passes across all 3,142 CRISPRi pairs and 1,600 eQTLs scored with both the fixed *θ* = 0° probe and a refitted probe trained on tilted 13-autosome features; (iii) full 12-layer continuation retraining at each fixed *θ* (200 AdamW steps, 6.55 Mb on the 13 training autosomes); and (iv) within-*V*_bg_ rotation controls rotating 12 disjoint planes inside *V*_bg_ ⊥ *V*_reg_ by *ϕ* = *θ*. Single-locus tomography on held-out chr8 *LINC00534* (*d* = 23,931 bp, 56.9% RepeatMasker; seed 42; Fig. 2) profiled Layer-0 projections *k_s_*^T^*S_t_*/*β_s_* and 12-layer enhancer-perturbation norms ‖Δ*h*(*t*)‖_2_.

Three matched 12-layer continuation arms (23.62M parameters) shared identical 13-autosome training, zero labels, novelty signal *p_t_*^nov^ and write budget *β̄* across seeds 42–44 (Extended Data Table 2): Focal-gate in unpartitioned ℝ^48^; EMA-Bank in *V*_reg_^(24)^ ⊕ *V*_bg_^(24)^ with additive outer-product writes and scalar damping *α_t_*_,reg_(1 − *β_t_p_t_*^nov^); and OrthoDNA-Unsup with directional Householder updates. Scalar-decay Bi-GDN replaced channel decay with head-averaged scalar decay ln *ᾱ_b_*_,*h*,*t*_ = (1/*K*) ∑*_k_* ln *α_b_*_,*h*,*t*,*k*_. Four three-seed 12-layer additive Bi-GLA arms (*S_t_* = Diag(*α_t_*)*S_t_*_−1_ + *β_t_k_t_v_t_*^T^; lr ∈ {4, 8, 16} × 10^−5^ tuned on chr20–21) compared native Bi-GLA, Bi-GLA + Focal-gate, Bi-GLA + Matched-NonOrtho (holding key centering, background-suppressed writes *p*_clean,*t*_ = clamp((*p*_*t*_^nov^ − 0.002)/0.960, 0, 1), selective retention (0.02 + 0.98*p*_clean,*t*_) ln *α*_*t*_ and un-gated query readout fixed in shared ℝ^48^) and Bi-GLA + OrthoDNA-Unsup. Controlled selective-memory sweeps (*n* = 64 trials per cell; Fig. 3c) varied *L*_bg_ ∈ {1,024..16,384} at *M*_rel_ = 1 and competing writes *M*_rel_ ∈ {1..32} (*c*_rel_ = 0.22) across *K*_reg_ ∈ {8..48} at *L*_bg_ = 8,192. Shared-vocabulary associative recall^27^ (Fig. 3d and Supplementary Table 18) trained seven 3-layer recurrences (*d*_model_ = 192, *H* = 4, *K* = 48; seeds 42–44) out to *L* = 8,192 over an identical 64-token vocabulary buried in 95–99.8% distractors.

### Frozen predictive diagnostic, probability calibration and dynamic rank allocation

From frozen baseline checkpoints alone (BiKDA and Focal-gate), we defined three feature tiers (Extended Data Fig. 6a and Supplementary Table 23): (1) Strict10, using 10 baseline overlap, retention and write-load features without local regulatory strength or classifier probabilities: Layer-0 write-weighted overlap *ĉ*_base,*i*_, Layer-0 directional survival *q*_L0,*i*_, three-seed mean 12-layer enhancer–promoter endpoint cosine *Q*_ret,*i*_ = (*ā_i_*^T^*b̄_i_*)/(‖*ā_i_*‖_2_‖*b̄_i_*‖_2_), global competing write load *ρ*_load,*i*_ = *M*_write,*i*_^glob^/24 (*μ*_glob_ = 1.80, *σ*_glob_ = 0.60), nonlinear load terms *ρ*_load,*i*_*e*^−*ρ*load,*i*^/^1.8^ and max(0, *ρ*_load,*i*_ − 2), salient write density *w*_dens,*i*_, spectral crowding 1 − *R*_eff,*i*_/24 (*R*_eff_ = (Tr Σ_sal_)^2^/Tr(Σ_sal_^2^)) and anchor collision *c*_reg,coll,*i*_; (2) PureGeom14, adding four local enhancer/promoter strength features alongside ln(1 + *d_i_*); and (3) FullMech14, adding baseline probabilities and uncertainty exposure *p*(1 − *Q*_ret_) and *p*(1 − *R*_eff_/24). Five-fold chromosome-grouped out-of-fold 13-autosome logits (*n* = 1,926) and val logits (*n* = 92) were Platt-calibrated strictly on development records (*n* = 2,018: 311 positives, 1,707 negatives) under both class-balanced weights (*w*_1_ = 3.2444, *w*_0_ = 0.5911) and unweighted prevalence (15.41%), evaluating ΔBrier and Δ*ℓ* with equal unit weight 1/*N*_test_ on held-out (*n* = 1,124 across 400 gene clusters) and confirmatory (*n* = 667) sets. Closed-loop gating fitted *g_i_* = σ(*a*Δ̂_*i*_ + *b*) on *n* = 2,018 development loci, and online dynamic rank chose *K*_reg_(*M*_rel_) = clip(round(1.4*M*_rel_ + 8), 8, 40) inside *K* = 48 (Extended Data Fig. 7a,b).

### CRISPRi enhancer perturbation benchmarks and sequence-replacement controls

Enhancer–promoter perturbation validation covered four complementary CRISPRi Perturb-seq benchmarks split strictly by chromosome. First, primary K562 ENCODE CRISPRi pairs (*n* = 3,142, 538 positives) were partitioned into 13 training autosomes (*n* = 1,926), chr20–21 validation (*n* = 92), chr7–10 fresh test (*n* = 431 across 158 genes, including *n* = 360 at ≥20 kb and *n* = 229 at >60 kb) and chr11, 17, 22 and X standard test (*n* = 693 across 242 genes). In endpoint probing (‘Endpt.’ and ‘Seq’ CRISPRi columns in Extended Data Table 2 and Supplementary Tables 2, 4, 5, 7, 9), frozen 12-layer enhancer and promoter representations (a, b ∈ ℝd) were combined into the 4d-dimensional pair vector [a, b, a ⊙ b, |a − b|] (1,536 dimensions at d = 384) and scored with L2-regularized logistic probes fitted strictly on the 1,926 training-autosome pairs (regularization C ∈ {5 × 10−4..10} selected on chr20–21; stacked predictors combine the cross-validated neural logit with −ln(1 + d) and local GC, CpG and DNase/cCRE covariates). Second, to evaluate pure recurrent enhancer-to-promoter transport without local convolutional shortcuts (‘Transp.’ columns in Fig. 3a, Extended Data Table 2 and Supplementary Tables 11, 19, 20, 21), the 256 bp enhancer core (*t*_enh_ ± 128 bp) was complement-shifted in silico while keeping the promoter unchanged, scoring each pair zero-shot via ‖Δ*t*_accum_(*t*_prom_)‖_2_/√(*d*/1,000).

Third, the non-overlapping confirmatory K562 cohort (*n* = 667, 37 positives across 191 genes; 0/667 overlap with primary K562) pooled Fulco et al.^2^ tiling screens (*n* = 142, 28 positives) and ultra-distal Gasperini^4^, Schraivogel^26^ and Nasser^7^ screens (*n* = 525, 9 positives), evaluated with frozen checkpoints and 13-autosome probes on both intact spans (*L* = *d* + 1,024 bp) and 8,192 bp subsampled windows under raw and within-source *z*-standardized pooling (Extended Data Fig. 6c and Supplementary Table 15). Fourth, multi-cell transfer evaluated 4,378 held-out ENCODE CRISPRi pairs across K562, WTC11, HCT116, Jurkat and GM12878 (including *n* = 212 distal ≥10 kb pairs across 51 positives and 159 promoter clusters in Fig. 4d and Extended Data Fig. 1a) plus zero-shot transfer to the four non-K562 unseen cell types — WTC11 iPSCs (n = 1,921), HCT116 colorectal carcinoma (n = 396), Jurkat T cells (n = 75) and GM12878 lymphoblastoid cells (n = 68; n = 2,460 total, n = 388 at ≤96 kb; Supplementary Table 7). On the *n* = 212 distal five-cell subset (Fig. 4d), cropping to a 2 kb promoter window excluded the enhancer (*x*_2kb_^WT^ ≡ *x*_2kb_^pert^, tied AUROC 0.5000; single-pass 2 kb promoter activity 0.4063), while full-window replacement substituted either the 256 bp enhancer core (*t*_enh_ ± 128 bp) or a matched midpoint segment (*t*_mid_ ± 128 bp) with non-regulatory DNA sampled at +4,096 bp on the same chromosome.

### Fine-mapped GTEx eQTL, context-dilution, immune and cardiovascular cohort protocols

Bulk eQTL benchmarks were constructed from 238,817 GTEx v8 / EBI SuSiE^3,38^ credible-set pairs (49 tissues) plus 186,255 megabase pairs, matching fine-mapped candidate causal positives (PIP ≥ 0.85; statistical fine-mapping posterior probability rather than experimentally validated causality) 1:1 to same-chromosome low-PIP negatives (PIP ≤ 0.01) within ±2% of target-TSS distance (distance-alone AUROC = 0.500) across proximal 1.0–7.6 kb (*n* = 800), 10–30 kb (*n* = 1,360), 30–90 kb (*n* = 1,160 on chr7–10), 90–245 kb and continuous seven-bin 0 kb–1 Mb evaluation on held-out chr7–10 (n = 1,332 total: n = 134 at 0–2 kb, n = 200 at 2–10 kb, n = 600 across 10–250 kb [n = 200 each at 10–30, 30–100 and 100–250 kb], n = 202 at 250–500 kb and n = 196 at 500 kb–1 Mb; Fig. 5b and Supplementary Table 22) as well as pooled dual-holdout 0–1 Mb evaluation (*n* = 2,654 pairs across seven bins; Supplementary Fig. 8b). Context-dilution evaluation followed Feng et al.^25^ across 2 kb to 131 kb windows on both the matched subset (*n* = 2,213) and the full leaderboard split (*n* = 3,775; Fig. 4c), alongside the blind *B* = 1 2 × 2 memory-by-readout ablation on *n* = 221 held-out candidate causal eQTLs (Extended Data Fig. 1c and Supplementary Table 19).

Primary immune-cell and cardiovascular cohorts were curated from 1,916,160 EBI eQTL Catalogue records yielding 4,888 balanced pairs (4,355 unique variants, 4,464 variant–gene pairs and 2,734 genes) across 31 source datasets: 20 single-cell RNA-seq immune datasets (OneK1K^8^ and Nathan et al.^9^), seven FACS-sorted or stimulated bulk immune datasets (DICE^30^ and Alasoo et al.^31^) and four bulk GTEx v8 cardiovascular tissues (aorta, left ventricle, atrial appendage and coronary artery). Fine-mapped candidate causal positives (statistical posterior probability PIP ≥ 0.70, or ≥0.65 in CD8+ T and ≥0.25 in checkpoint T and IFN-γ macrophage subsets, rather than experimentally validated causal variants) were matched 1:1 within ±2% TSS distance to low-PIP negatives (PIP ≤ 0.03). Held-out 10–250 kb filtering retained 570 1:1 matched distal pairs (523 unique variants, 538 variant–gene pairs, 385 genes and 234 independent 500 kb loci; *n* = 66–72 per subgroup) across 29 datasets (18 single-cell immune, 7 sorted/bulk immune and 4 cardiovascular), evaluated across full unbroken contiguous GRCh38 spans with 512 bp flanks and 2,000-draw 500 kb locus-clustered bootstrap 95% CIs (Supplementary Table 12). Comparing DICE naive T cells (*n* = 47: 0.745 seq / 0.734 +chrom) with anti-CD3/CD28 TCR-stimulated T cells (*n* = 25: 0.556 seq / 0.857 +chrom) shows a larger chromatin-conditioning gain in the stimulated subset; because these two datasets share no evaluated variants, this difference may reflect differences in the evaluated variant sets rather than T-cell activation state alone.

### Saturation mutagenesis MPRA, Mendelian variants, 3D chromatin loops and repeat census

Additional functional and structural validations comprised: (1) Kircher et al.^44^ (CAGI5) saturation mutagenesis MPRA (44,647 single-base mutations across 29 disease-associated regulatory elements), evaluated at 30–90 kb and 90–245 kb offsets for high-effect AUROC (including same-element and motif-free subsets) and unsigned effect-size correlation (*r* and *ρ* against |Coeff|; Supplementary Tables 5–7, 10); (2) 200 bp TF-motif in-silico saturation mutagenesis on held-out chr11 *HBB* LCR HS2 (30.7 kb) and chr22 *APOL1* (14.5 kb) plus six 98.3 kb clinical locus profiles (Supplementary Table 8); (3) ClinVar^1^ and OMIM pathogenic Mendelian non-coding variants matched 1:5 to local benign controls (*n* = 288 across 48 loci, 0.5–90 kb), unfiltered 1 bp held-out deletions (*n* = 148) and OMIM exapted-repeat enhancers (Supplementary Tables 4, 5, 7, 10); (4) 1,814 ENCODE ChIA-PET/Hi-C loops^12,29^ (*n* = 519 held-out test; *n* = 296 cross-insulator active decoys; Supplementary Table 16), in-silico midpoint 57 bp CTCF cassette insertions versus 64 bp neutral spacers across 12–48 kb loci, CTCF structural-variant deletions versus neutral deletions (*n* = 240) and four-sequence dual-enhancer superposition (Supplementary Table 11); and (5) a 1 bp GRCh38 census across 3.03 Gb intersecting 5.68M RepeatMasker elements, 926,535 ENCODE cCREs, 10.57M ChIP-seq TFBS and 2.13M DNase clusters, plus primate (<100‰ divergence) versus ancient (≥200‰) repeat stratification (Supplementary Fig. 9 and Supplementary Table 12).

### External foundation model benchmarking, full-genome checkpoints and statistical analysis

Google DeepMind’s publicly released 450.45M-parameter AlphaGenome 1 weights (‘google/alphagenome-all-folds’, JAX/H100; distinct from the newly released single-cell AlphaGenome 2 preprint, which was not directly benchmarked)^15^ were evaluated across five held-out cohorts using 524 kb and 1 Mb sequence windows, extracting 1 bp CAGE (546 tracks, ±512 bp), RNA-seq (667 tracks, ±2,048 bp) and DNase (305 tracks, ±512 bp at the regulated TSS and at the variant site) log1p fold changes (Extended Data Table 3 and Supplementary Table 22). Pretrained Enformer (251.2M, 128 bp bins)^13^, Borzoi-524k (185.9M, 32 bp bins)^14^, Evo 2-1B and Evo 2-7B^19^, HyenaDNA-Medium-160k and Large-1M^17^, Caduceus-Ph-131k^18^ and Nucleotide Transformer v2-500M^24^ were evaluated zero-shot across identical held-out GRCh38 coordinates without eQTL label training. Specifically, Enformer (128 bp bins) and Borzoi-524k (32 bp bins) were scored via reference-versus-alternate human track-activity and trunk-embedding deltas at the variant and target-TSS bins (|Δtracks(var)|1 + |Δtracks(TSS)|1 + 0.1[‖Δe(var)‖2 + ‖Δe(TSS)‖2]), whereas 1 bp foundation models (Evo 2-1B/7B, HyenaDNA-160k/1M, Caduceus-Ph-131k and NT-v2-500M) were scored via final-layer hidden-state L2 deltas at the variant, ±32 bp local flank and target TSS (0.4‖Δh(var)‖2 + 0.4‖Δh(var ± 32 bp)‖2 + 0.2‖Δh(TSS)‖2). For cross-backbone portability (Extended Data Fig. 1d and Supplementary Table 20), identical two-layer 64-dimensional non-orthogonal and orthogonal delta heads (2.24M parameters, *β̄* = 0.01793, trained 1,200 steps on the 13 training autosomes) were grafted onto full-length hidden states of frozen pretrained Caduceus-Ph-131k, randomly initialized Caduceus or nucleotide embeddings.

The unit of replication for model training is the random seed: *n* = 3 seeds (42, 43 and 44) across 24M–33M and cross-domain experiments, and *n* = 2 seeds (42 and 43) for the 300M and 1.01B scaling runs (with Fig. 2 profiled on seed 42). Summary metrics report multi-seed mean ± s.d. (or individual seed values where *n* = 2), ensemble scores and 1,000- to 2,000-draw gene- or 500 kb locus-clustered bootstrap 95% confidence intervals. Candidate prioritization is evaluated under chr20–21 validation-selected thresholding (*τ*_val_ maximizing validation recall at ≥50% precision) and retrospective fixed-budget recovery (Prec@*B* for *B* ∈ {10, 20, 30, 50}; Supplementary Table 15). For downstream biobank and clinical studies (for example, UK Biobank and All of Us) requiring coverage across all human chromosomes, we also trained companion full-GRCh38 deployment checkpoints (OrthoDNA-Full: 56.6M, 299.8M, 1.01B and zero-label 1.01B, 3.15B tokens each across chr1–22 and chrX, paired with a full-genome 32-track functional router and a 1 Mb VCF/TSV biobank scoring CLI; Supplementary Table 24), while keeping every manuscript benchmark, figure and confidence interval strictly on the 13-autosome OrthoDNA-Bench checkpoints to prevent test leakage.

## Use of large language models

Large language models were used as assistive tools during code development and manuscript preparation under the authors’ direction, and all outputs were reviewed and verified by the authors. The study design, interpretation and conclusions are the authors’ own.

## Data availability

All genomic assemblies and benchmark cohorts are publicly accessible via UCSC GRCh38, ENCODE^12^, EBI eQTL Catalogue^8,9,30,31^, GTEx v8^3^, ENCODE CRISPRi^2,4,7,26^, Genomics Long-Range Benchmark^25^ and Kircher et al.^44^.

## Code availability

Model implementations, chunkwise WY solvers, experimental and evaluation scripts, and associated model checkpoints are available to editors and referees for independent evaluation during peer review. Code and model checkpoints necessary to reproduce the reported findings will be made publicly available upon formal journal publication (Supplementary Tables 17 and 24).

## Acknowledgements

We thank colleagues and collaborators for constructive feedback on long-range genomic evaluation and mechanistic controls, and acknowledge public data contributions from the ENCODE, GTEx, EBI eQTL Catalogue, Kircher et al. and ClinVar consortia. H.Z. is supported by R01HL177581, R01HL174432, R03HL173146, K08HL161405, Stanford CVI Seed and the AHA Transformational Project Award (25TPA1480322). M.S.K is supported by an unrestricted philanthropic gift from COSMAX BTI. The funders had no role in study design, data collection and analysis, decision to publish or preparation of the manuscript.

## Author contributions

B.C.X. conceived the study, designed and implemented the orthogonal memory routing architectures and chunkwise WY solvers, executed all model training, mechanistic intervention and genomic benchmark experiments, and drafted the manuscript. H.Z. provided clinical and cardio-immunology study framing, cohort interpretation and critical manuscript revision. M.S.K. supervised this work and contributed human-genetics benchmarking strategy, cohort evaluation design, critical manuscript restructuring and editorial revision. All authors reviewed and approved the final manuscript.

## Extended Data

**Extended Data Table 1.**
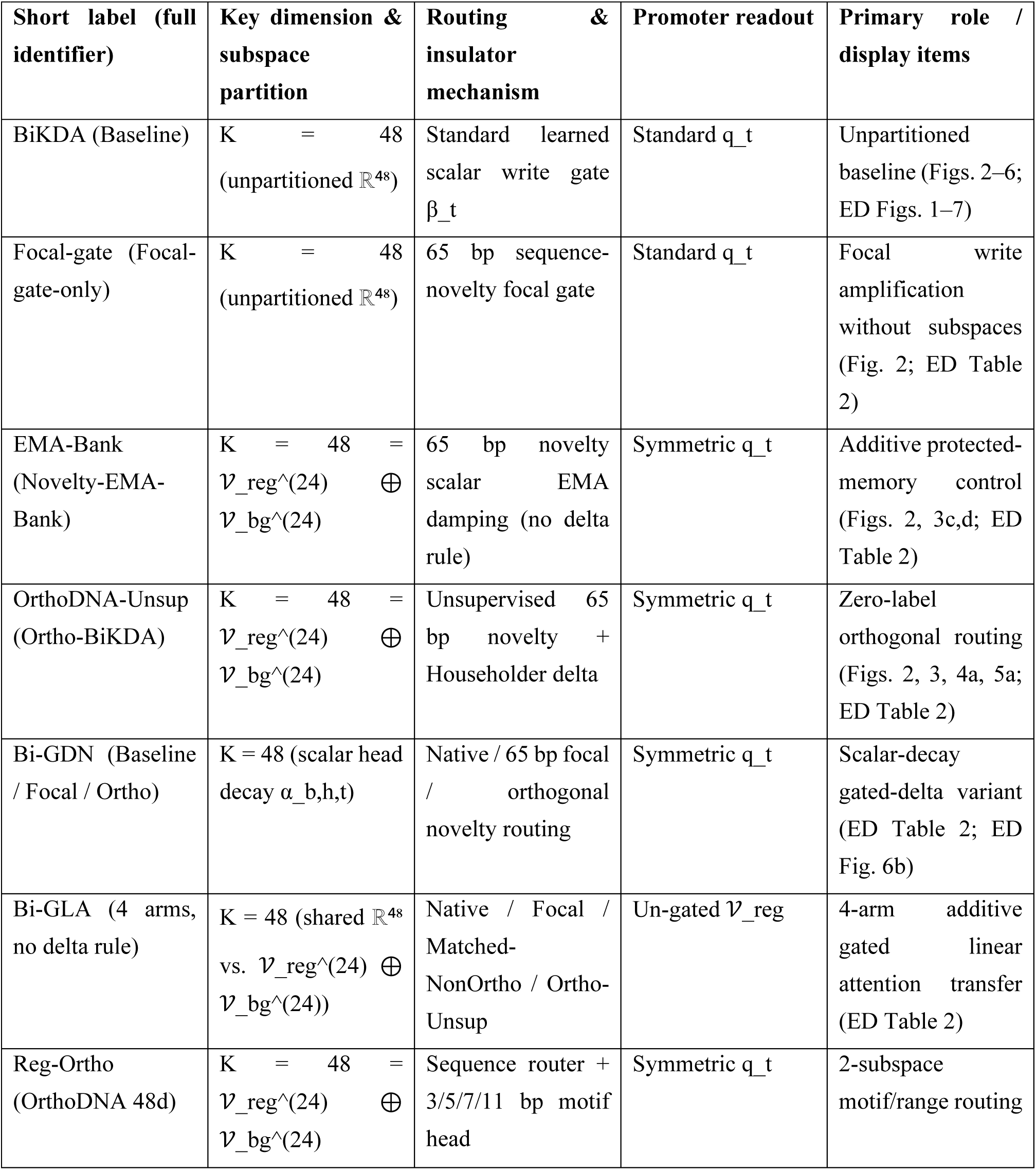
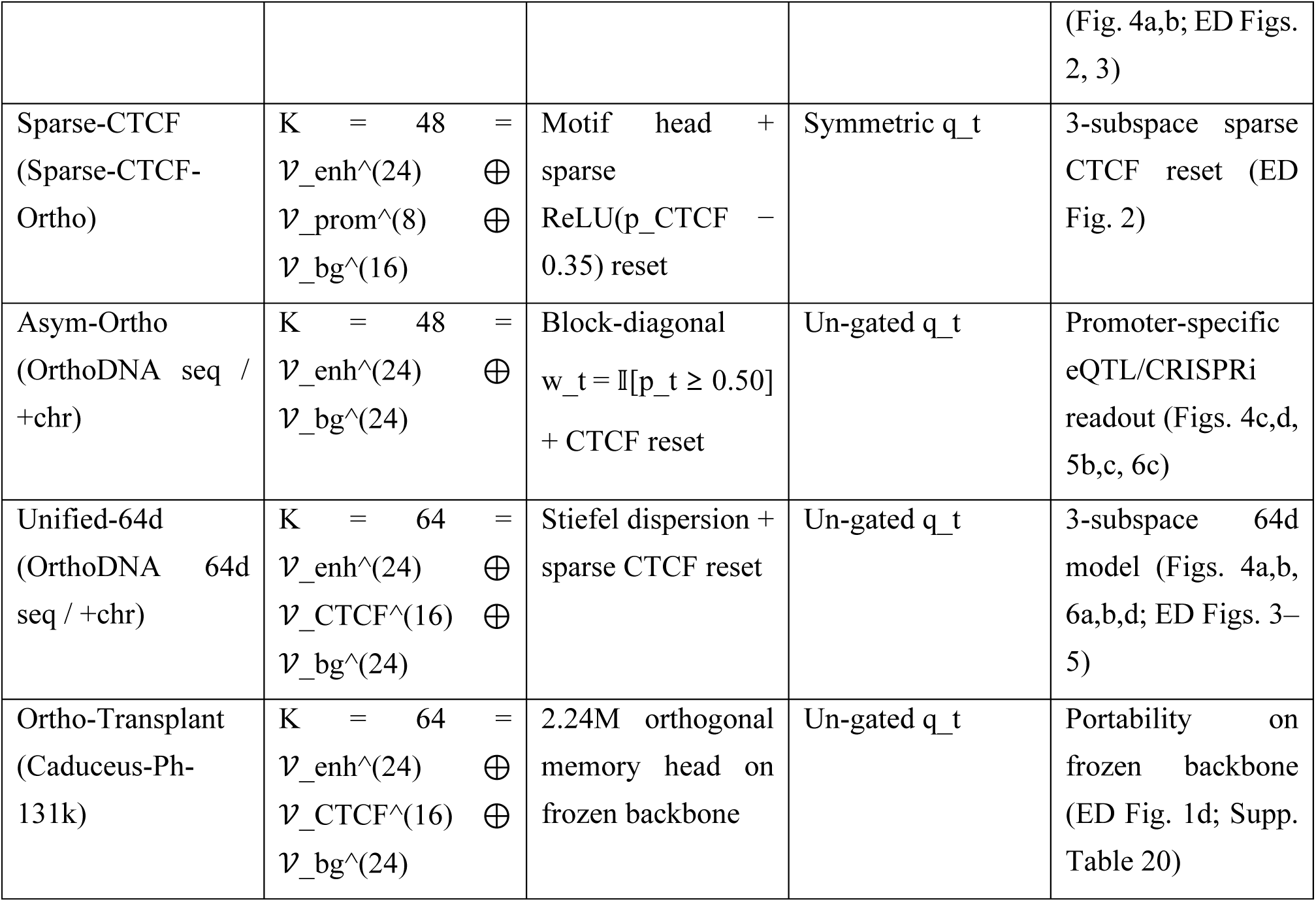
Summary of recurrent memory configurations and cross-backbone transplants. All native 12-layer delta configurations conserve the exact per-sequence, per-layer, per-head mean write strength (*β̄* = 0.01793, maximum discrepancy ≤5.22 × 10^−8^) at fixed value dimension *V* = 48 (8 heads, 12 layers; 23.62M parameters at *K* = 48 and 32.51M parameters at *K* = 64). Suffixes ‘(seq)’ and ‘(+chr)’ denote sequence-only inference and chromatin-conditioned inference, respectively.

| **Short label (full identifier)** | **Key dimension & subspace partition** | **Routing & insulator mechanism** | **Promoter readout** | **Primary role / display items** |
|---|---|---|---|---|
| BiKDA (Baseline) | K = 48 (unpartitioned ℝ<sup>48</sup>) | Standard learned scalar write gate β_t | Standard q_t | Unpartitioned baseline (Figs. 2–6; ED Figs. 1–7) |
| Focal-gate (Focal-gate-only) | K = 48 (unpartitioned ℝ<sup>48</sup>) | 65 bp sequence-novelty focal gate | Standard q_t | Focal write amplification without subspaces (Fig. 2; ED Table 2) |
| EMA-Bank (Novelty-EMA-Bank) | K = 48 = 𝒱_reg^(24) ⊕ 𝒱_bg^(24) | 65 bp novelty scalar EMA damping (no delta rule) | Symmetric q_t | Additive protected-memory control (Figs. 2, 3c,d; ED Table 2) |
| OrthoDNA-Unsup (Ortho-BiKDA) | K = 48 = 𝒱_reg^(24) ⊕ 𝒱_bg^(24) | Unsupervised 65 bp novelty + Householder delta | Symmetric q_t | Zero-label orthogonal routing (Figs. 2, 3, 4a, 5a; ED Table 2) |
| Bi-GDN (Baseline / Focal / Ortho) | K = 48 (scalar head decay α_b,h,t) | Native / 65 bp focal / orthogonal novelty routing | Symmetric q_t | Scalar-decay gated-delta variant (ED Table 2; ED Fig. 6b) |
| Bi-GLA (4 arms, no delta rule) | K = 48 (shared ℝ<sup>48</sup> vs. 𝒱_reg^(24) ⊕ 𝒱_bg^(24)) | Native / Focal / Matched-NonOrtho / Ortho-Unsup | Un-gated 𝒱_reg | 4-arm additive gated linear attention transfer (ED Table 2) |
| Reg-Ortho (OrthoDNA 48d) | K = 48 = 𝒱_reg^(24) ⊕ 𝒱_bg^(24) | Sequence router + 3/5/7/11 bp motif head | Symmetric q_t | 2-subspace motif/range routing (Fig. 4a,b; ED Figs. 2, 3) |
| Sparse-CTCF (Sparse-CTCF-Ortho) | K = 48 = 𝒱_enh^(24) ⊕ 𝒱_prom^(8) ⊕ 𝒱_bg^(16) | Motif head + sparse ReLU(p_CTCF − 0.35) reset | Symmetric q_t | 3-subspace sparse CTCF reset (ED Fig. 2) |
| Asym-Ortho (OrthoDNA seq / +chr) | K = 48 = 𝒱_enh^(24) ⊕ 𝒱_bg^(24) | Block-diagonal w_t = 𝕀[p_t ≥ 0.50] + CTCF reset | Un-gated q_t | Promoter-specific eQTL/CRISPRi readout (Figs. 4c,d, 5b,c, 6c) |
| Unified-64d (OrthoDNA 64d seq / +chr) | K = 64 = 𝒱_enh^(24) ⊕ 𝒱_CTCF^(16) ⊕ 𝒱_bg^(24) | Stiefel dispersion + sparse CTCF reset | Un-gated q_t | 3-subspace 64d model (Figs. 4a,b, 6a,b,d; ED Figs. 3–5) |
| Ortho-Transplant (Caduceus-Ph-131k) | K = 64 = 𝒱_enh^(24) ⊕ 𝒱_CTCF^(16) ⊕ 𝒱_bg^(24) | 2.24M orthogonal memory head on frozen backbone | Un-gated q_t | Portability on frozen backbone (ED Fig. 1d; Supp. Table 20) |

**Extended Data Table 2.**
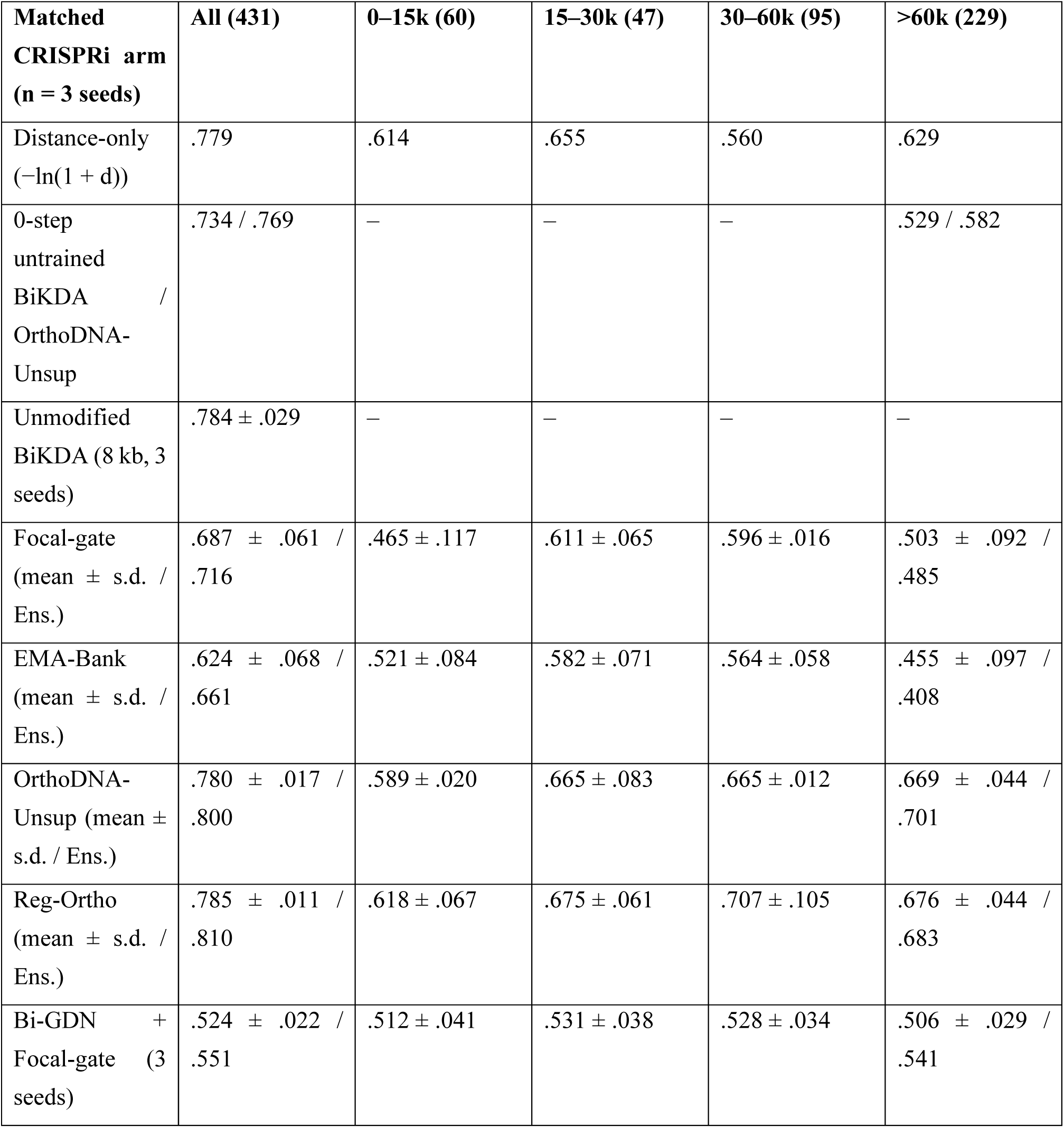
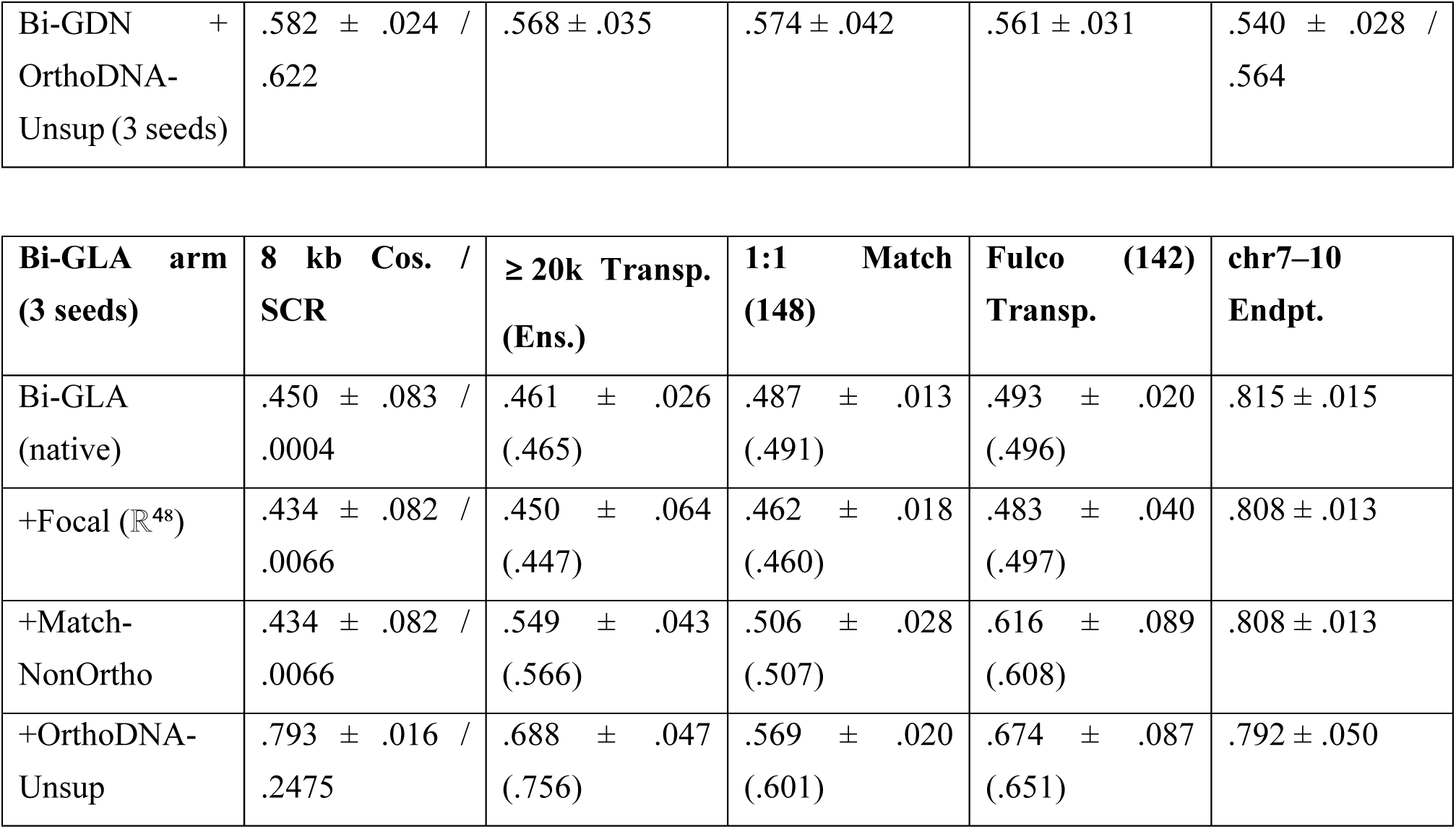
Three-seed matched CRISPRi comparison, scalar-decay Bi-GDN and four-arm Bi-GLA architectural transfer. Top, matched unsupervised K562 CRISPRi AUROC across held-out chr7–10 (*n* = 431) distance bins (three-seed mean ± s.d. / ensemble). Bottom, four-arm 12-layer additive Bi-GLA transfer (no delta erasure) comparing 8 kb signal-to-crosstalk ratio (SCR), distal ≥20 kb in-silico enhancer-perturbation transport AUROC (*n* = 360), 1:1 distance-matched transport (*n* = 148), Fulco tiling transport (*n* = 142) and ordinary full-residual endpoint probe AUROC.

**Extended Data Table 3.** Direct head-to-head comparison of compact OrthoDNA against large supervised multi-omics transformers. AlphaGenome 1 (‘google/alphagenome-all-folds’, 450.45M parameters, ref. 15) was evaluated directly on held-out GRCh38 spans using 524 kb and 1 Mb windows (CAGE max and RNA-seq max at the regulated TSS; local DNase at the variant site). Enformer, Borzoi and all-folds AlphaGenome 1 had full-genome training exposure including our test chromosomes, whereas OrthoDNA was trained strictly on 13 autosomes (*published supervised value from ref. 25; AlphaGenome 2 [ref. 16] specifications are listed for context and were not directly benchmarked; two-seed means [seed 42, seed 43] shown for 1.01B models).

| **Model** | **Params / res.** | **Supervision & compute** | **Feng 131 kb** | **5-cell CRISPRi** | **chr7–10 10–250 kb** | **chr7–10 250 kb–1 Mb** | **Unbroken-570 TSS** |
|---|---|---|---|---|---|---|---|
| Enformer | 251M / 128 bp | 5,313 tracks; 64 TPUv3 | 0.77* | 0.52 | 0.53 (98 kb max) | OOR | 0.524 |
| Borzoi | 186M / 32 bp | 7,611 tracks; GPU cluster | 0.77* | 0.47 | 0.54 (262 kb max) | 0.50 | 0.525 |
| AlphaGenome 1 | 450M / 1–128 bp | 5,930 tracks; 256 TPUv3 + 64 H100 | 0.785 | 0.789 (0.741 eq.) | 0.60–0.64 | 0.47–0.52 (0.64 var) | 0.518 CAGE / 0.589 RNA (0.679 var) |
| AlphaGenome 2 | Multitask U-Net | 3,977 sc tracks + 107M cells; TPUv4 | – | – | – | 524 kb E2G cap | – |
| OrthoDNA (24–33M) | 24–33M / 1 bp | 13 autosomes + 32 tracks; ≤ 8 H100s | 0.73 (0.63 B=1) | 0.78 seq / 0.84 +chr | 0.59 seq / 0.63 +chr | 0.58–0.64 | 0.623 seq / 0.662 +chr |
| OrthoDNA-Unsup-1B | 1.01B / 1 bp | Ab initio 2.1B nt (0 labels, n = 2); 8 H100s | 0.567 [0.568, 0.567] B=1 | 0.568 [0.623, 0.513] B=1 | 0.453 [0.427, 0.478] B=1 | 250–500k: 0.511 [0.510, 0.512] B=1 (246k surv. 0.209) | 0.469 [0.461, 0.477] B=1 |
| OrthoDNA-1B (cCRE) | 1.01B / 1 bp | Ab initio 2.1B nt (13-chr cCRE, n = 2); 8 H100s | 0.533 [0.562, 0.503] B=1 | 0.521 [0.560, 0.481] B=1 | 0.510 [0.533, 0.487] B=1 | 250–500k: 0.544 [0.459, 0.628] B=1 (246k surv. 0.162) | 0.533 [0.493, 0.572] B=1 (vs 0.486 BiKDA) |

**Extended Data Fig. 1.**
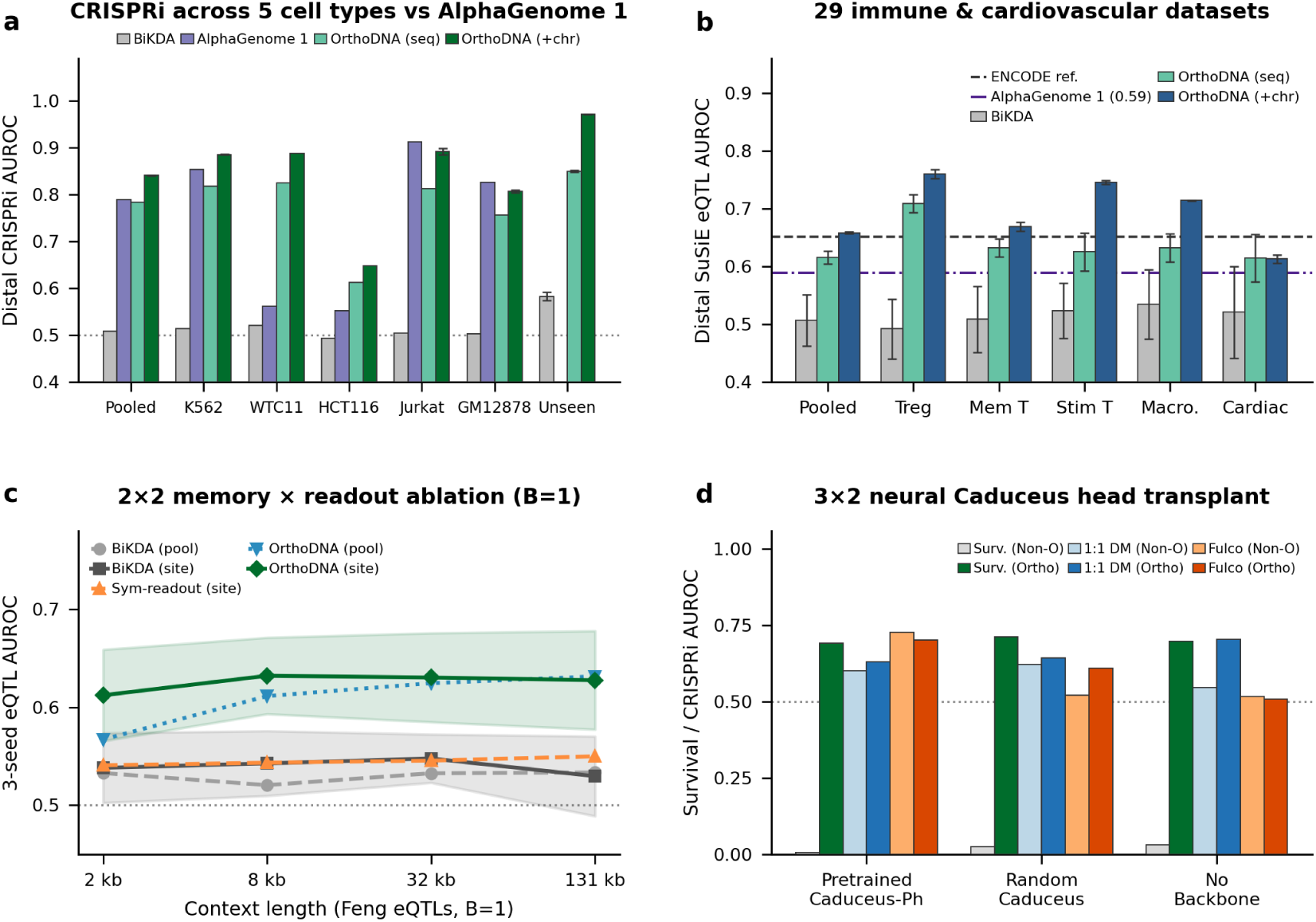
Generalization across five-cell CRISPRi screens, immune and cardiovascular cohorts, 2 × 2 readout ablation and Caduceus head transplant. **a**, Held-out distal ENCODE CRISPRi AUROC across five cell types (K562, WTC11, HCT116, Jurkat and GM12878) and zero-shot transfer to four unseen cell types (*n* = 3 seeds, mean ± s.d.; AlphaGenome 1 is omitted on the unseen-cell transfer bar because it is trained on multi-assay tracks across all five evaluated cell types rather than held out from K562 calibration). **b**, Distal 10–250 kb SuSiE eQTL AUROC across 25 immune-cell datasets and four GTEx cardiovascular tissues (*n* = 570 unbroken spans). **c**, Single-pass (*B* = 1) 2 × 2 factorial ablation across 2–131 kb (*n* = 221). **d**, Full-sequence 3 × 2 neural head transplant (2.24M 64-dimensional head, 1,200 steps) onto frozen Caduceus-Ph-131k, random Caduceus and no-backbone controls.

**Extended Data Fig. 2.**
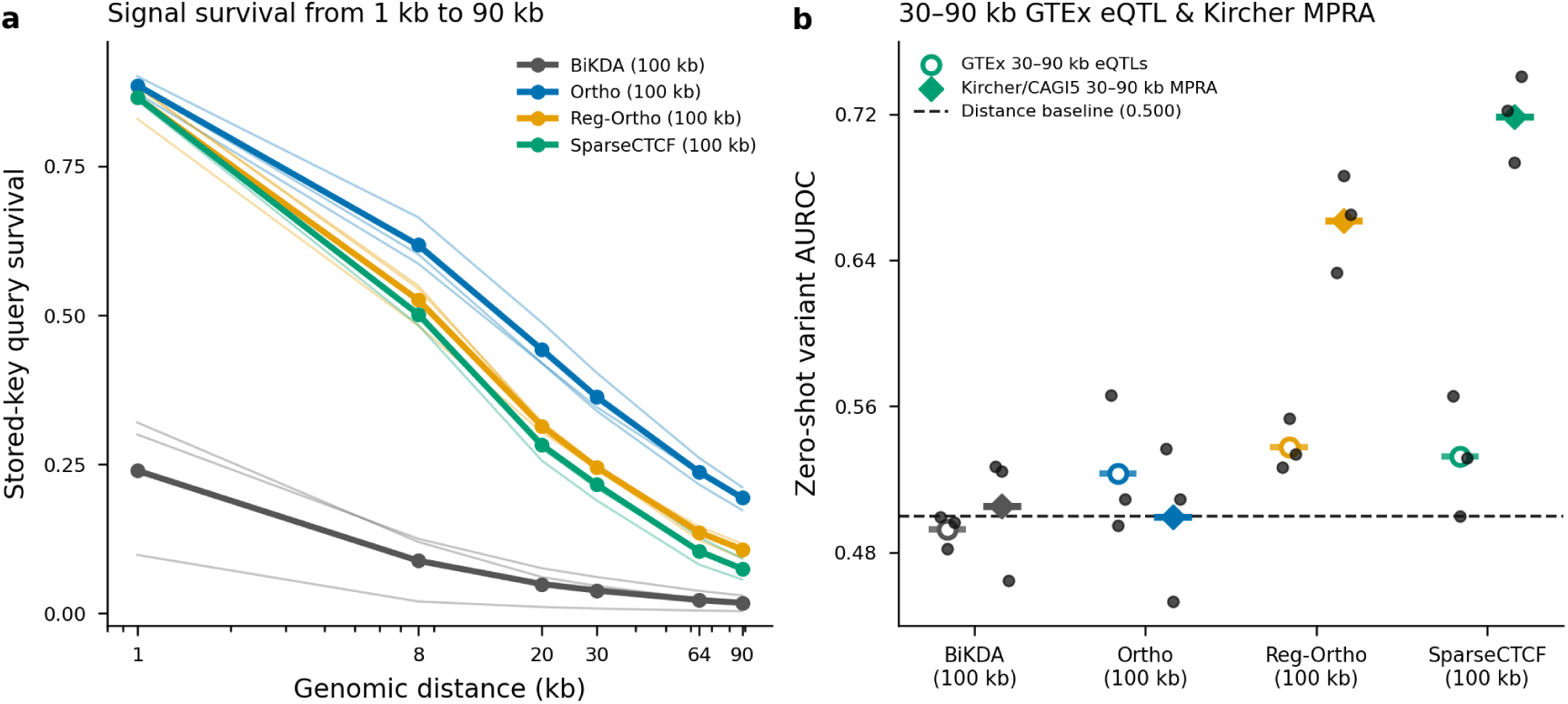
100 kb (98,304 bp) signal survival and 30–90 kb variant prioritization across three seeds at matched write strength β̄. **a,** Stored-key query survival from 1 kb to 90.1 kb on held-out chr20–21 windows. **b,** Zero-shot AUROC at 30–90 kb on 1:1 distance-matched GTEx SuSiE eQTLs and Kircher/CAGI5 MPRA variants.

**Extended Data Fig. 3.**
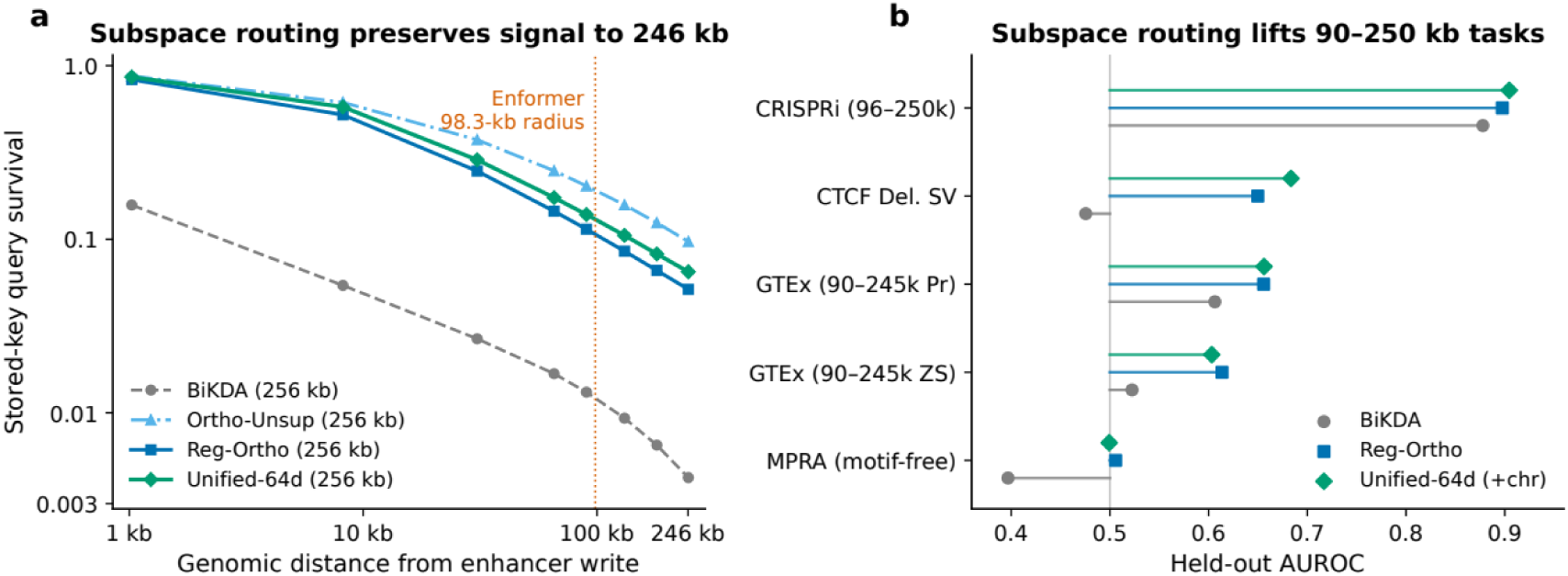
Quarter-megabase (262,144 bp) signal survival beyond Enformer’s 98.3 kb radius and 90–250 kb variant and structural-perturbation evaluation. **a**, Stored-key survival from 1.0 kb to 245.8 kb across intact 262,144 bp windows (*n* = 3 seeds). **b**, Held-out AUROC across motif-free 29-element Kircher MPRA, 90–245 kb GTEx SuSiE eQTLs, CTCF insulator deletions versus neutral deletions (*n* = 240) and 96–250 kb five-cell ENCODE CRISPRi.

**Extended Data Fig. 4.**
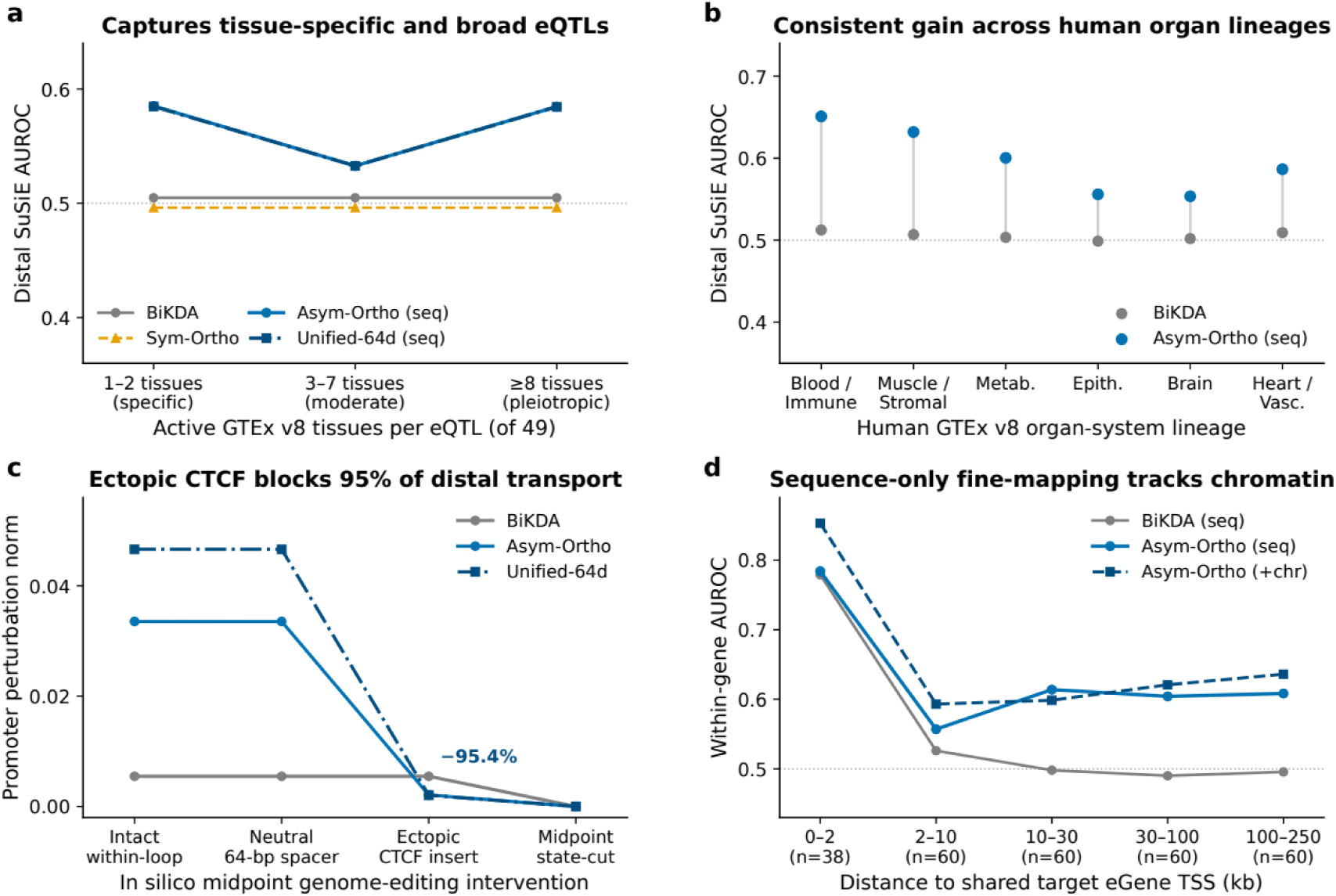
49-tissue GTEx v8 pleiotropy breadth, organ-system lineage generalization, in-silico TAD-boundary editing and within-gene fine-mapping. **a**, Distal 10–250 kb SuSiE AUROC stratified by active tissue breadth (1–2, 3–7 and ≥8 tissues). **b**, Distal 10–250 kb SuSiE AUROC across six organ-system lineages. **c**, Promoter perturbation norm ‖Δ*t*_TSS_‖_2_ across held-out 12–48 kb loci under intact DNA, 64 bp neutral spacer, ectopic midpoint CTCF insertion (−93.9% to −95.4%) and midpoint state-cut (0.0). **d**, Within-gene multi-variant fine-mapping AUROC across 0–250 kb (*n* = 278 genes; *n* = 180 across 10–250 kb).

**Extended Data Fig. 5.**
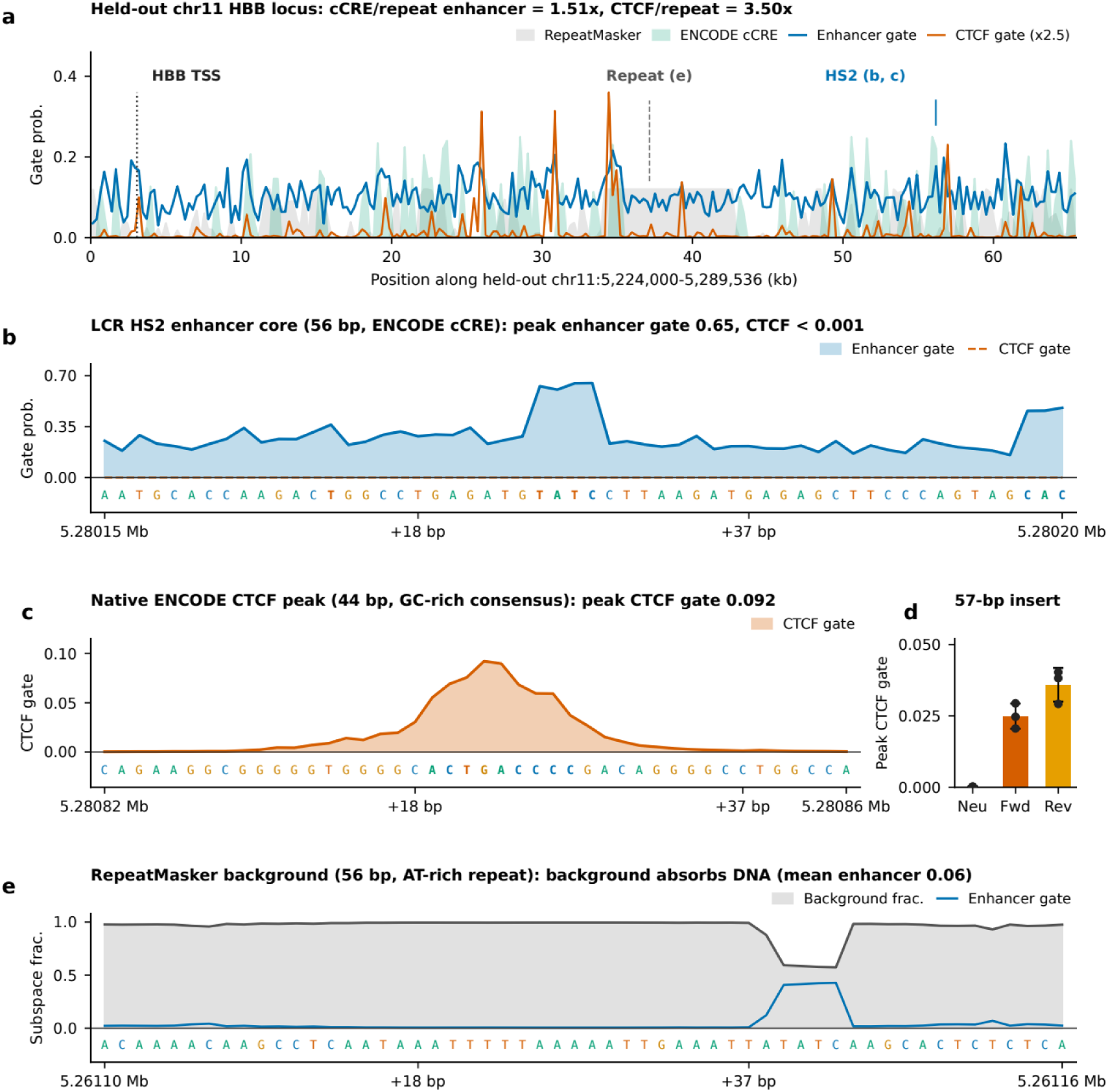
Base-resolution subspace routing along the held-out human β-globin (HBB) locus (chr11:5,224,000–5,289,536). **a**, Locus-wide 65.5 kb overview comparing ENCODE cCRE and RepeatMasker density with three-seed Unified-64d enhancer (1.51× cCRE/repeat) and CTCF boundary (3.50× CTCF/repeat) gates. **b–e**, Zoomed 56 bp LCR HS2 GATA (‘TATC’) core (**b**, peak 0.65, p_CTCF_ < 0.001), 44 bp native CTCF peak (**c**, 0.092), three-seed peak p_CTCF_ response to 57 bp neutral (0.0002), forward CTCF (0.025) and reverse CTCF (0.036) midpoint insertions (**d**) and 56 bp RepeatMasker AT-rich background (**e**, mean enhancer gate 0.06, pCTCF = 0.00).

**Extended Data Fig. 6.**
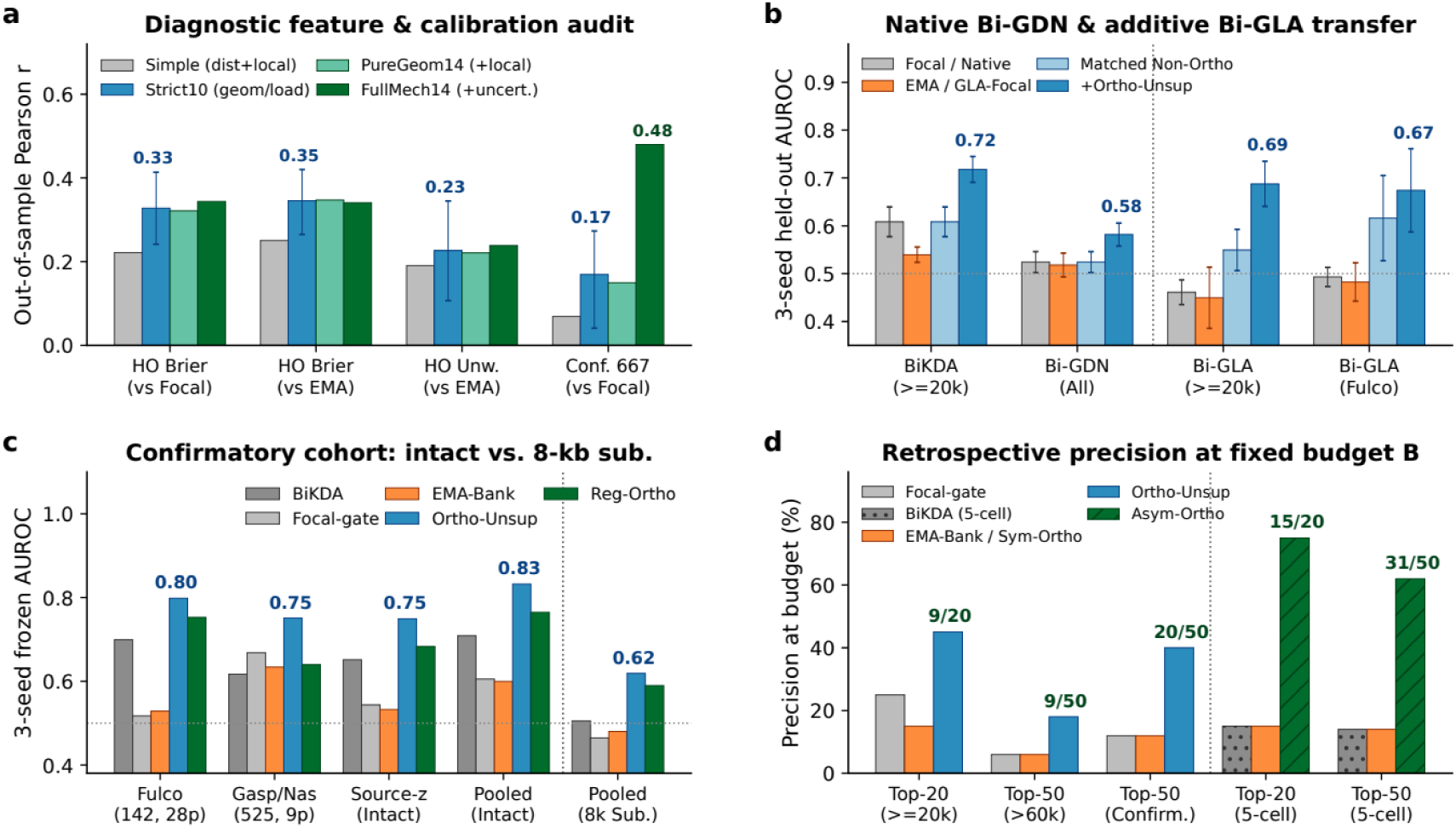
Diagnostic calibration audit, four-arm Bi-GLA and Bi-GDN transfer, confirmatory cohort and fixed-budget precision. **a**, Out-of-sample Pearson *r* on ΔBrier (*n* = 1,124 held-out; *n* = 667 confirmatory) across Simple, Strict10, PureGeom14 and FullMech14. **b**, Three-seed CRISPRi AUROC across BiKDA, Bi-GDN and Bi-GLA. **c**, Confirmatory K562 CRISPRi cohort (*n* = 667: Fulco *n* = 142, Gasperini/Schraivogel/Nasser *n* = 525) on intact versus 8 kb subsampled spans. **d**, Retrospective precision at fixed budgets *B* ∈ {20, 50}.

**Extended Data Fig. 7.**
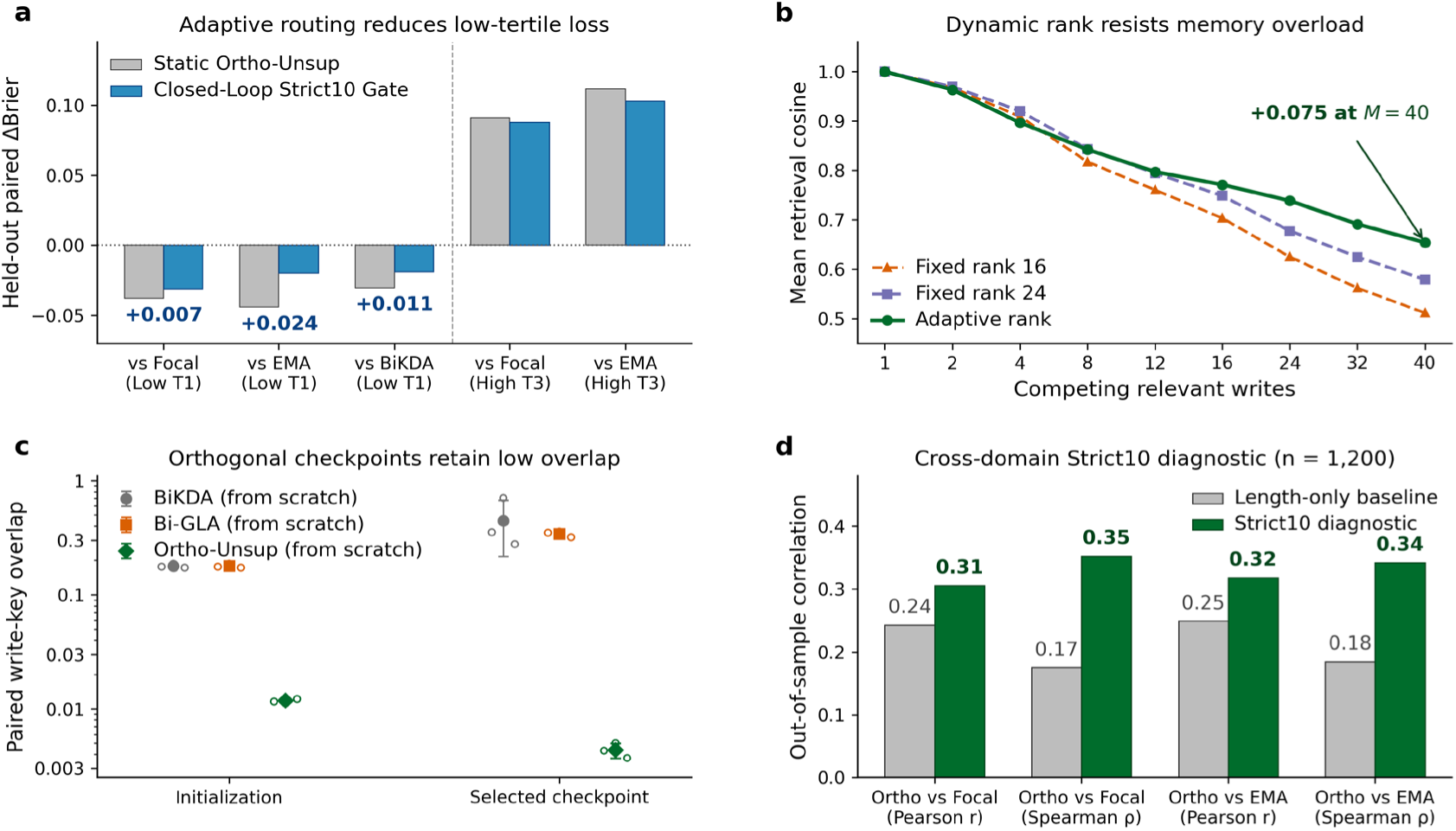
Closed-loop adaptive gating, dynamic subspace-rank allocation and ab initio key overlap. **a**, Out-of-sample paired Brier reduction (*n* = 1,124) for closed-loop Strict10 gating. **b**, Mean retrieval cosine across *M*_rel_ ∈ {1..40} (*K*_tot_ = 48, *L*_bg_ = 8 kb) for static *K*_reg_ = 16, 24 versus online dynamic rank *K*_reg_(*M*_rel_) ∈ [8, 40]. **c**, Paired write-key cross-overlap *ĉ*_cross_ at initialization and after from-scratch pretraining (*n* = 3 seeds). **d,** Cross-domain Strict10 predictive diagnostic on non-genomic associative recall (n = 1,200 held-out streams), comparing Strict10 against a length-only baseline across Pearson r and Spearman ρ for Ortho versus Focal-gate and Ortho versus EMA-Bank.

## References

1. Landrum MJ. ClinVar: improvements to accessing data. Nucleic Acids Research 2020; 48: D835–D44.

2. Fulco CP. Activity-by-contact model of enhancer-promoter regulation from thousands of CRISPR perturbations. Nature Genetics 2019; 51: 1664–9.

3. Consortium TG. The GTEx Consortium atlas of genetic regulatory effects across human tissues. Science 2020; 369: 1318–30.

4. Gasperini M. A genome-wide framework for mapping gene regulation via cellular genetic screens. Cell 2019; 176: 377–90.

5. Mostafavi H, Spence JP, Naqvi S, Pritchard JK. Systematic differences in discovery of genetic effects on gene expression and complex traits. Nature Genetics 2023; 55: 1866–75.

6. Mountjoy E. An open approach to systematically prioritize causal variants and genes at all published human GWAS trait-associated loci. Nature Genetics 2021; 53: 1527–33.

7. Nasser J. Genome-wide enhancer maps link risk variants to disease genes. Nature 2021; 593: 238–43.

8. Yazar S. Single-cell eQTL mapping identifies cell type-specific genetic control of autoimmune disease. Science 2022; 376: eabf3041.

9. Nathan A. Multimodal single-cell portal of human memory T cells identifies eQTLs across cell states. Nature 2022; 606: 120–8.

10. Lander ES. Initial sequencing and analysis of the human genome. Nature 2001; 409: 860–921.

11. Chuong EB, Elde NC, Feschotte C. Regulatory activities of transposable elements: from conflicts to benefits. Nature Reviews Genetics 2017; 18: 71–86.

12. Consortium TEP. Expanded encyclopaedias of DNA elements in the human and mouse genomes. Nature 2020; 583: 699–710.

13. Avsec Z. Effective gene expression prediction from sequence by integrating long-range interactions. Nature Methods 2021; 18: 1196–203.

14. Linder J. Predicting RNA-seq coverage from DNA sequence as a unifying model of gene regulation. Nature Genetics 2025; 57: 105–16.

15. Avsec Z. Advancing regulatory variant effect prediction with AlphaGenome. Nature 2026.

16. Gayoso A. AlphaGenome 2 predicts regulatory activity and variant effects across cell states. bioRxiv 2026.

17. Nguyen E. HyenaDNA: Long-range genomic sequence modeling at single nucleotide resolution. Advances in Neural Information Processing Systems (NeurIPS); 2023.

18. Schiff Y. Caduceus: Bi-directional equivariant long-range DNA sequence modeling. International Conference on Machine Learning (ICML); 2024.

19. Brixi G. Genome modelling and design across all domains of life with Evo 2. Nature 2026; 652: 1349–61.

20. Schlag I, Irie K, Schmidhuber J. Linear Transformers are secretly fast weight programmers. International Conference on Machine Learning (ICML); 2021.

21. Yang S, Wang B, Zhang Y, Shen Y, Kim Y. Parallelizing linear Transformers with the delta rule over sequence length. Advances in Neural Information Processing Systems (NeurIPS); 2024.

22. Yang S, Kautz J, Hatamizadeh A. Gated Delta Networks: Improving Mamba2 with delta rule. International Conference on Learning Representations (ICLR); 2025.

23. Zhang Y. Kimi Linear: An expressive, efficient attention architecture. arXiv preprint arXiv:251026692 2025.

24. Dalla-Torre H. Nucleotide Transformer: Building and evaluating robust foundation models for human genomics. Nature Methods 2025; 22: 287–97.

25. Feng H. Benchmarking DNA foundation models for genomic and genetic tasks. Nature Communications 2025; 16: 10780.

26. Schraivogel D. Targeted Perturb-seq enables genome-scale genetic screens in single cells. Nature Methods 2020; 17: 629–35.

27. Arora S. Zoology: Measuring and improving recall in efficient language models. International Conference on Learning Representations (ICLR); 2024.

28. Yang S, Wang B, Shen Y, Panda R, Kim Y. Gated linear attention Transformers with hardware-efficient training. International Conference on Machine Learning (ICML); 2024.

29. Rao SSP. A 3D map of the human genome at kilobase resolution reveals principles of chromatin looping. Cell 2014; 159: 1665–80.

30. Schmiedel BJ. Impact of genetic polymorphisms on human immune cell gene expression. Cell 2018; 175: 1701–15.

31. Alasoo K. Shared genetic effects on chromatin and gene expression indicate a role for enhancer priming in immune response. Nature Genetics 2018; 50: 424–31.

32. Dao T, Gu A. Transformers are SSMs: Generalized models and efficient algorithms through structured state space duality. International Conference on Machine Learning (ICML); 2024.

33. Sanabria M, Hirsch J, Joubert PM, Poetsch AR. DNA language model GROVER learns sequence context in the human genome. Nature Machine Intelligence 2024; 6: 911–23.

34. Fueyo R, Judd J, Feschotte C, Wysocka J. Roles of transposable elements in the regulation of mammalian transcription. Nature Reviews Molecular Cell Biology 2022; 23: 481–97.

35. Sanborn AL. Chromatin extrusion explains key features of loop and domain formation in wild-type and engineered genomes. Proceedings of the National Academy of Sciences 2015; 112: E6456–E65.

36. Martinez-Ara M, Comoglio F, van Arensbergen J, van Steensel B. Systematic analysis of intrinsic enhancer-promoter compatibility in the mouse genome. Molecular Cell 2022; 82: 2519–31.

37. Benegas G, Albors C, Aw AJ, Ye C, Song YS. Benchmarking DNA sequence models for causal regulatory variant prediction in human genetics. Nature Genetics 2025.

38. Wang G, Sarkar A, Carbonetto P, Stephens M. A simple new approach to variable selection in regression, with application to genetic fine mapping. Journal of the Royal Statistical Society: Series B 2020; 82: 1273–300.

39. Halldorsson BV. The sequences of 150,119 genomes in the UK Biobank. Nature 2022; 607: 732–40.

40. Investigators TAoURPG. Genomic data in the All of Us Research Program. Nature 2024; 627: 340–6.

41. Benegas G. A DNA language model based on multispecies alignment predicts the effects of genome-wide variants. Nature Biotechnology 2025; 43: 1960–5.

42. Huang C. Personal transcriptome variation is poorly explained by current genomic deep learning models. Nature Genetics 2023; 55: 2056–9.

43. Bischof C, Van Loan C. The WY representation for products of Householder matrices. SIAM Journal on Scientific and Statistical Computing 1987; 8: s2–s13.

44. Kircher M. Saturation mutagenesis of twenty disease-associated regulatory elements at single base-pair resolution. Nature Communications 2019; 10: 3583.

