## Supplementary Materials for "Orthogonal Memory Routing Preserves Long-range Regulatory Signals in DNA Sequence Models"

[1]Department of Computer Science, Stanford University, Stanford, CA, USA
[2]Division of Cardiovascular Medicine, Stanford University School of Medicine, Stanford, CA, USA
[3]Stanford Cardiovascular Institute, Stanford University, Stanford, CA, USA
[4]Cardiovascular Disease Initiative, Broad Institute of MIT and Harvard, Cambridge, MA, USA
[5]Harvard Medical School, Boston, MA, USA
[6]Cardiovascular Research Center, Massachusetts General Hospital, Boston, MA, USA
[7]Heart and Vascular Institute, Mass General Brigham, Boston, MA, USA
[*]Correspondence to: brucechanglongxu@cs.stanford.edu; mkim88@mgh.harvard.edu


**Contents**


- **Supplementary Note 1.** Mathematical derivations of the homogeneous delta transport bound and orthogonal subspace escape
- **Supplementary Tables 1–24.** Controlled mechanistic, scaling, fine-mapping, perturbation, cross-backbone, diagnostic, and full-genome release benchmarks
- **Supplementary Figures 1–9.** Supporting mechanistic curves, biological transfer analyses, and whole-genome statistics


**Model nomenclature key.** Across the main text and Extended Data, **OrthoDNA-Unsup** corresponds to the unsupervised two-subspace arm (`Ortho-Unsup`, zero biological labels), **OrthoDNA** encompasses the regulatory-routed un-gated arms (`Reg-Ortho` / `Asym-Ortho` at $K = 48$ and `Unified-64d` at $K = 64$), and **Symmetric-readout** denotes the gated-query control (`Sym-Ortho`). Legacy code identifiers are retained in tables where needed for 1-to-1 traceability to associated evaluation archives.

#### 1 Mathematical derivations of the homogeneous delta transport bound and orthogonal subspace escape

##### 1.1 Step-wise query survival and the homogeneous write-budget bound

Consider a single head of a gated Householder delta recurrence over sequence positions $t \in \{1, \ldots, T\}$ with memory state $S_t \in \mathbb{R}^{K \times V}$, unit-norm key $k_t \in \mathbb{S}^{K-1}$, value $v_t \in \mathbb{R}^V$, passive retention vector $\alpha_t \in (0, 1)^K$, and scalar write gate $\beta_t \in (0, 1)$:

$$S_t = \left(I - \beta_t k_t k_t^\top\right) \operatorname{Diag}(\alpha_t) S_{t-1} + \beta_t k_t v_t^\top. \tag{1}$$

Suppose an anchor write occurs at position $s$ with key $k_s \in \mathbb{S}^{K-1}$, unit value $v_s \in \mathbb{S}^{V-1}$, and write gate $\beta_s \in (0, 1)$ into an empty or uncorrelated prior state ($S_{s-1} = 0$), giving $S_s = \beta_s k_s v_s^\top$. Across $L$ intervening steps $t \in \{s + 1, \ldots, s + L\}$ whose values $v_t$ are zero-mean or orthogonal to $v_s$, the component of $S_t$ aligned with $v_s$ evolves through the state-response vector $r_t = S_t v_s \in \mathbb{R}^K$:

$$r_s = \beta_s k_s, \qquad r_t = \left(I - \beta_t k_t k_t^\top\right) \operatorname{Diag}(\alpha_t) r_{t-1} \qquad (t = s + 1, \ldots, s + L). \tag{2}$$

Under isotropic passive retention $\alpha_{t,i} = \bar{\alpha}$, projecting $r_t$ onto the stored key direction $k_s$ gives the one-step recursion for $q_{\text{surv}}(t) = k_s^\top r_t$:

$$k_s^\top r_t = \bar{\alpha}\left(k_s^\top r_{t-1} - \beta_t (k_s^\top k_t)(k_t^\top r_{t-1})\right). \tag{3}$$

Under independent intervening key draws with second-moment matrix $M_{\text{int}} = \mathbb{E}[k_t k_t^\top] \succ 0$, constant write gate $\beta_t \equiv \bar{\beta}$, and write and query vectors aligned with the principal eigenvector $u_1$ of $M_{\text{int}}$ ($\lambda_1 = \lambda_{\max}(M_{\text{int}})$), the expected multi-step transition operator factorizes as

$$\mathbb{E}\left[\prod_{t=s+1}^{s+L}\left(I - \bar{\beta} k_t k_t^\top\right)\right] = \left(I - \bar{\beta} M_{\text{int}}\right)^L, \tag{4}$$

so the principal eigenmode contracts at single-step rate $1 - \lambda_1 \bar{\beta}$. In correlated genomic sequences, survival across the ordered matrix product $P_{s,s+L} = \prod_{t=s+1}^{s+L}(I - \beta_t k_t k_t^\top)\operatorname{Diag}(\alpha_t)$ also depends on temporal key correlations, the transverse eigenvalues $\{\lambda_i(M_{\text{int}})\}_{i>1}$, and the write/readout projection weights $w_i = (u_i^\top k_s)(u_i^\top q_{s+L})$. For example, if every intervening position shares one static key $k_t \equiv u$, the component in $u^\perp$ is never contracted and the response reduces to $\bar{\alpha}^L \beta_s[(1 - c) + c(1 - \bar{\beta})^L]$, where $c = (k_s^\top u)^2$.

It is useful to separate the single-distribution pairwise overlap $\operatorname{Tr}(M^2) = \sum_{i=1}^{K} \lambda_i^2 \geq 1/K$ from the anchor-to-intervening cross-overlap

$$c_{\text{cross}} = \mathbb{E}_{k_s \sim P_{\text{reg}},\, k_t \sim P_{\text{int}}}\left[(k_t^\top k_s)^2\right] = \operatorname{Tr}(M_{\text{reg}} M_{\text{int}}). \tag{5}$$

When $M_{\text{reg}} = M_{\text{int}} = M$, $c_{\text{cross}}$ equals $\operatorname{Tr}(M^2) \geq 1/K$ (0.6989 in `BiKDA` at 262 kb). When $M_{\text{reg}}$ and $M_{\text{int}}$ occupy orthogonal subspaces, $c_{\text{cross}}$ falls below $1/K$ (0.0115 in `Reg-Ortho`, 0.0089 in `Unified-64d`, and 0.0051 in `Ortho-Unsup`).

Denoting the step-wise contraction coefficient along the stored direction by $c_t \in [0, 1]$ (with $c_t \equiv \lambda_1$ along the principal eigenmode), unrolling over $L$ steps yields the delivered query signal

$$\mathcal{T}(L) = k_s^\top S_{s+L} v_s = \bar{\alpha}^L \beta_s \prod_{t=s+1}^{s+L} (1 - c_t \beta_t). \tag{6}$$

In the spatially homogeneous regime ($\beta_s = \beta_t \equiv \bar{\beta}$ and $c_t \equiv c > 0$), this expression simplifies to the finite-distance form

$$\mathcal{T}_{\text{hom}}(L; \bar{\beta}) = \bar{\alpha}^L \bar{\beta}(1 - c\bar{\beta})^L. \tag{7}$$

Differentiating with respect to $\bar{\beta}$ gives $\frac{\partial}{\partial \bar{\beta}} \mathcal{T}_{\text{hom}} = \bar{\alpha}^L (1 - c\bar{\beta})^{L-1}[1 - c(L+1)\bar{\beta}] = 0$, so the exact finite-distance expression has interior maximizer

$$\bar{\beta}^*_{\text{exact}} = \frac{1}{c(L+1)}, \tag{8}$$

whenever $1/[c(L+1)] \in (0, 1)$. Applying the inequality $1 - x \leq e^{-x}$ for all $x \in \mathbb{R}$ gives the exponential upper envelope

$$\mathcal{T}(L) \leq \bar{\alpha}^L \beta_s \exp\left(-\sum_{t=s+1}^{s+L} c_t \beta_t\right) = \bar{\alpha}^L \beta_s e^{-cL\bar{\beta}_{\text{bg}}}, \tag{9}$$

where $\bar{\beta}_{\text{bg}} = \frac{1}{L}\sum_{t=s+1}^{s+L} \beta_t$. For $\beta_s = \bar{\beta}_{\text{bg}} = \bar{\beta}$, maximizing the envelope $f(\bar{\beta}) = \bar{\beta} e^{-cL\bar{\beta}}$ via $f'(\bar{\beta}) = (1 - cL\bar{\beta})e^{-cL\bar{\beta}} = 0$ gives the envelope maximizer $\bar{\beta}^* = \frac{1}{cL}$ (when admissible in $(0, 1)$) and the upper bound

$$\sup_{\bar{\beta} \in (0,1)} \mathcal{T}_{\text{hom}}(L; \bar{\beta}) \leq \frac{\bar{\alpha}^L}{e\,c\,L}. \tag{10}$$

Setting $c = \lambda_1(M_{\text{int}})$ recovers equation (2) of the main text.

#### 1.2 Orthogonal key-subspace routing and sparse CTCF boundary reset

Partition the key space as $\mathbb{R}^K = \mathcal{V}_{\text{reg}} \oplus \mathcal{V}_{\text{bg}}$ with $\dim(\mathcal{V}_{\text{reg}}) = \dim(\mathcal{V}_{\text{bg}}) = K/2$. At each nucleotide $t$, let $\hat{k}_{t,\text{reg}}, \hat{k}_{t,\text{bg}} \in \mathbb{S}^{K/2-1}$ be zero-mean, L2-normalized keys in the two subspaces, and let $p_t \in [p_{\min}, p_{\max}]$ be the regulatory routing probability:

$$k_t = \begin{bmatrix} \sqrt{p_t}\, \hat{k}_{t,\text{reg}} \\ \sqrt{1 - p_t}\, \hat{k}_{t,\text{bg}} \end{bmatrix}, \qquad \|k_t\|_2^2 = p_t \|\hat{k}_{t,\text{reg}}\|_2^2 + (1 - p_t) \|\hat{k}_{t,\text{bg}}\|_2^2 = 1. \tag{11}$$

For an enhancer anchor at position $s$ ($p_s = p_{\text{peak}} \approx 0.962$) and an intervening background nucleotide $t$ ($p_t = p_{\text{bg}} \approx 0.002$), the squared key inner product is

$$(k_t^\top k_s)^2 = \left( \sqrt{p_t p_s}\, \hat{k}_{t,\text{reg}}^\top \hat{k}_{s,\text{reg}} + \sqrt{(1 - p_t)(1 - p_s)}\, \hat{k}_{t,\text{bg}}^\top \hat{k}_{s,\text{bg}} \right)^2. \tag{12}$$

When subspace keys are zero-mean and incoherent across positions ($\mathbb{E}[(\hat{k}_{t,\text{reg}}^\top \hat{k}_{s,\text{reg}})^2] = \mathbb{E}[(\hat{k}_{t,\text{bg}}^\top \hat{k}_{s,\text{bg}})^2] = 2/K$ and the cross-term has zero mean), the expected overlap reduces to

$$\mathbb{E}\Big[(k_t^\top k_s)^2\Big] = \frac{2}{K} \Big( p_t p_s + (1 - p_t)(1 - p_s) \Big). \tag{13}$$

At $K = 48$, $p_s = 0.962$, and $p_t = 0.002$, this gives $\mathbb{E}[(k_t^\top k_s)^2] = \frac{2}{48}(0.00192 + 0.03792) = 0.00166$, more than an order of magnitude below the isotropic single-subspace floor $1/48 = 0.0208$. When the routing gate is thresholded to $w_t = \mathbb{I}[p_t \geq 0.50] \in \{0, 1\}$, we have $w_t(1 - w_t) = 0$ at every position; the off-diagonal cross-block in $k_t k_t^\top$ vanishes identically, making $(I - \beta_t k_t k_t^\top)$ block-diagonal across $\mathcal{V}_{\text{reg}} \oplus \mathcal{V}_{\text{bg}}$.

In three-subspace routing, the same calculation explains why an equal $16 \oplus 16 \oplus 16$ split with an unthresholded sigmoid CTCF gate (`CTCF-MultiSlot-Ortho` at 32 kb) attenuated 30.7-kb survival to 0.0330. An unthresholded sigmoid gate $p_{\text{CTCF},t} = \sigma(\ell_{\text{CTCF},t})$ with background floor $\bar{p}_{\text{bg}} \approx 1.32 \times 10^{-3}$ and enhancer decay boost $\gamma_{\text{CTCF}} = 0.06$ accumulates passive log-attenuation across $L = 30{,}720$ bases of

$$\sum_{t=s+1}^{s+L} \gamma_{\text{CTCF}}\, p_{\text{CTCF},t} \approx 30{,}720 \times 0.06 \times 0.00132 = 2.433 \text{ nats}, \qquad \exp(-2.433) = 0.0878, \tag{14}$$

predicting a drop from 0.3790 (two-subspace `Reg-Ortho` at 32 kb) to $0.3790 \times 0.0878 = 0.0333$ (measured $0.0330 \pm 0.0045$). Replacing the unthresholded gate with the sparse rectifier $\Delta \ln \alpha_{t,\text{enh}} = -\gamma_{\text{CTCF}} \operatorname{ReLU}(p_{\text{CTCF},t} - \tau_{\text{CTCF}})$ ($\tau_{\text{CTCF}} = 0.35$, $\gamma_{\text{CTCF}} = 0.28$) eliminates extra background decay whenever $p_{\text{CTCF},t} \leq 0.35$, and an asymmetric $24 \oplus 8 \oplus 16$ split retains the full 24 enhancer dimensions, restoring 30.7-kb survival $6.5\times$ to $0.2161 \pm 0.0302$.

### 2 Supplementary Tables

**Supplementary Table 1. Write-budget conservation and gate-reallocation controls on initial 8-kb continuation checkpoints.** Mean ± s.d. across 60 runs separating each model's own per-sequence, per-layer, per-head mean write budget ($\bar{\beta}_{\text{self}}$) from its partner's budget ($\bar{\beta}_{\text{partner}}$) across 30 full 12-layer runs and 30 Layer-0 runs on fresh holdout (chr7–10, $n = 431$) and standard holdout (chr11, 17, 22, X, $n = 693$). Note: $\bar{\beta} = 0.03203$ reflects the earlier initial 8-kb checkpoint used in this preliminary budget-swap study (prior to the unified $\bar{\beta} = 0.01793$ conservation target used across all main 8-kb to 262-kb continuation and 32M–1.01B scaling campaigns).

| Backbone | Write-allocation policy | Mean $\bar{\beta}$ | 8-kb cond. surv. | 12-layer SNV ($\times 10^3$) | CRISPRi Fresh AUROC | CRISPRi Std AUROC |
|---|---|---|---|---|---|---|
| BiKDA (12L) | Native gate ($\bar{\beta}_{\text{self}}$) | 0.03203 | 0.1641 | 2.11 | $0.7842 \pm 0.0294$ | $0.7766 \pm 0.0943$ |
| BiKDA (12L) | Uniform gate ($\bar{\beta}_{\text{self}}$) | 0.03203 | 0.1562 | 2.05 | $0.7492 \pm 0.0177$ | $0.7606 \pm 0.0680$ |
| BiKDA (12L) | RepeatMasker-reallocated ($\bar{\beta}_{\text{self}}$) | 0.03203 | 0.1668 | 2.19 | $0.7485 \pm 0.0191$ | $0.7591 \pm 0.0672$ |
| BiKDA (12L) | Random-reallocated ($\bar{\beta}_{\text{self}}$) | 0.03203 | 0.1647 | 2.14 | $0.7489 \pm 0.0185$ | $0.7601 \pm 0.0679$ |
| BiKDA (12L) | Partner budget swap ($\bar{\beta}_{\text{partner}}$) | 0.00193 | **0.2118** | **13.38** | $0.7568 \pm 0.0162$ | $0.7642 \pm 0.0641$ |
| RS-BiKDA (12L) | Native gate ($\bar{\beta}_{\text{self}}$) | 0.00193 | 0.2982 | 5.15 | $0.7440 \pm 0.0218$ | $0.6946 \pm 0.0236$ |
| RS-BiKDA (12L) | Uniform gate ($\bar{\beta}_{\text{self}}$) | 0.00193 | 0.2909 | 5.02 | $0.7244 \pm 0.0195$ | $0.7016 \pm 0.0210$ |
| RS-BiKDA (12L) | RepeatMasker-reallocated ($\bar{\beta}_{\text{self}}$) | 0.00193 | 0.2976 | 5.11 | $0.7251 \pm 0.0201$ | $0.7008 \pm 0.0214$ |
| RS-BiKDA (12L) | Partner budget swap ($\bar{\beta}_{\text{partner}}$) | 0.03203 | 0.1533 | 1.97 | $0.7188 \pm 0.0240$ | $0.6892 \pm 0.0281$ |

**Supplementary Table 2. Downstream biological transfer across the four 8-kb budget-matched arms.** Three seeds per arm ($n = 12$ runs). CRISPRi AUROC is shown for sequence-only neural probes and covariate-stacked predictors on chr7–10 ($n = 431$) and chr11, 17, 22, X ($n = 693$). TSS expression reports mean 8-kb Pearson $r$ and 8-kb minus 1-kb context gain $\Delta r$ on chr7–10 ($n = 320$ genes).

| Architectural arm | CRISPRi Seq Fresh | CRISPRi Seq Std | Stacked Fresh | Stacked Std | TSS 8-kb Fresh $r$ | TSS $\Delta r$ (8k–1k) |
|---|---|---|---|---|---|---|
| BiKDA baseline | $0.7849 \pm 0.0285$ | $0.7802 \pm 0.0967$ | $0.8065 \pm 0.0086$ | $0.8098 \pm 0.0550$ | 0.0481 | +0.0291 |
| Focal gate only ($\bar{\beta}$) | $0.6866 \pm 0.0609$ | $0.7425 \pm 0.0359$ | $0.7804 \pm 0.0076$ | $0.8034 \pm 0.0177$ | 0.0699 | +0.0512 |
| Ortho-BiKDA ($\bar{\beta}$) | $0.7797 \pm 0.0169$ | $0.7779 \pm 0.0047$ | $0.8102 \pm 0.0139$ | $0.8106 \pm 0.0039$ | 0.0611 | +0.0734 |
| Reg-Ortho-BiKDA ($\bar{\beta}$) | $0.7851 \pm 0.0111$ | $0.8062 \pm 0.0078$ | $0.8073 \pm 0.0053$ | $0.8229 \pm 0.0124$ | 0.0868 | +0.0559 |

**Supplementary Table 3. Anchor-free cis-regulatory routing and proximal-to-mid-range GTEx candidate causal eQTL discrimination at 8 kb.** Three seeds per arm ($n = 12$ runs). Routing and survival are evaluated on held-out chr20–21; zero-shot GTEx eQTLs (1.0–7.6 kb, 1:1 distance-matched) are evaluated on chr7–10 ($n = 400$) and chr11, 17, 22, X ($n = 400$).

| Architectural arm | Gate CRE AUROC | CRE/BG 33-bp peak | Anchor-free CRE surv. | Anchor-free BG surv. | Zero-shot eQTL Fresh | Zero-shot eQTL Std |
|---|---|---|---|---|---|---|
| BiKDA baseline | 0.5165 | $0.97\times$ | $0.0818 \pm 0.0572$ | $0.0842 \pm 0.0586$ | $0.4848 \pm 0.0151$ | $0.4850 \pm 0.0227$ |
| Focal gate only ($\bar{\beta}$) | 0.4800 | $0.95\times$ | $0.0855 \pm 0.0596$ | $0.0853 \pm 0.0598$ | $0.5065 \pm 0.0245$ | $0.4979 \pm 0.0525$ |
| Ortho-BiKDA ($\bar{\beta}$) | 0.4588 | $0.98\times$ | $0.1430 \pm 0.0257$ | $0.0229 \pm 0.0066$ | $0.5362 \pm 0.0392$ | $0.5216 \pm 0.0396$ |
| Reg-Ortho-BiKDA ($\bar{\beta}$) | 0.5730 | $1.35\times$ | $0.2421 \pm 0.0185$ | $0.0215 \pm 0.0065$ | $0.5414 \pm 0.0153$ | $0.5346 \pm 0.0236$ |

**Supplementary Table 4. 32-kb ($32{,}768$-bp) continuation campaign across four arms and three seeds.** Twelve runs with maximum write-budget discrepancy $\leq 1.49 \times 10^{-8}$. Reports 30.7-kb key collinearity and query survival, anchor-free 20.5-kb CRE versus background survival on chr20–21, 1:1 distance-matched 10–30 kb GTEx SuSiE candidate causal eQTL AUROC (1,360 variants; distance AUROC = 0.500), 1:5 matched ClinVar/OMIM Mendelian non-coding variants (288 variants across 48 loci, 0.5–31 kb), and 32-kb ENCODE CRISPRi AUROC.

| Architectural arm (32 kb) | 30.7-kb $(k_t^\top k_s)^2$ | 30.7-kb surv. | 20.5-kb CRE / BG surv. | GTEx 10–30k Fresh ZS / Pr | GTEx 10–30k Std ZS / Pr | Mendelian 0.5–31k | CRISPRi Fresh | CRISPRi Cross-CTCF 20–131k |
| --- | --- | --- | --- | --- | --- | --- | --- | --- |
| BiKDA (32 kb) | 0.70026 | 0.0315 ± 0.0233 | 0.0364/0.0352 (1.03×) | 0.5045/0.5635 | 0.5185/0.5248 | 0.5193 ± 0.1145 | 0.7875 ± 0.0309 | 0.6786 ± 0.1607 |
| Ortho-BiKDA (32 kb) | **0.00557** | 0.3611 ± 0.0336 | 0.1455/0.0031 (46.9×) | 0.5236/0.5698 | 0.5240/0.5418 | 0.5363 ± 0.0180 | 0.7804 ± 0.0209 | 0.7245 ± 0.0382 |
| Reg-Ortho-BiKDA (32 kb) | 0.00654 | **0.3790 ± 0.0336** | **0.1663**/**0.0030** (**56.3**×) | **0.5798**/**0.5991** | **0.5543**/**0.5807** | 0.5426 ± 0.0333 | **0.7985 ± 0.0054** | **0.7449 ± 0.0565** |
| CTCF-MultiSlot-Ortho (32 kb) | 0.00856 | 0.0330 ± 0.0045 | 0.0403/0.0018 (22.4×) | 0.5387/0.5750 | 0.5341/0.5567 | **0.5608 ± 0.0410** | 0.6965 ± 0.0680 | 0.6193 ± 0.0558 |

**Supplementary Table 5. 100-kb ($98{,}304$-bp) continuation campaign across four arms and three seeds.** Twelve runs with maximum write-budget discrepancy $\leq 3.35 \times 10^{-8}$. Values report three-seed means (3-seed ensemble AUROC in parentheses for 30–90 kb GTEx eQTL and Kircher/CAGI5 MPRA cohorts, and 20–131 kb CRISPRi subset in parentheses).

| Architectural arm | 90.1-kb surv. | 65.5-kb CRE / BG | CRISPRi Fresh (20–131k) | GTEx 30–90k Fresh ZS / Pr | MPRA 30–90k Fresh ZS / Pr | MPRA 30–90k Std ZS / Pr | Mendelian 0.5–90k | HBB / APOL1 ISM |
| --- | --- | --- | --- | --- | --- | --- | --- | --- |
| BiKDA (100-kb) | 0.0177 ± 0.0132 | 0.0189/0.0194 (0.97×) | 0.8007 (0.7585) | 0.4967/0.5724 (0.5008/0.5982) | 0.5067/0.6119 (0.5077/0.6027) | 0.5036/0.4631 (0.5064/0.4446) | 0.5638 ± 0.1108 | 0.4876/0.4969 |
| Ortho-BiKDA (100-kb) | **0.1940 ± 0.0194** | 0.0311/0.0004 (**87.1**×) | 0.7294 (0.6700) | 0.5174/0.5585 (0.5427/0.5709) | 0.4963/0.6249 (0.4988/0.6388) | 0.5028/0.5991 (0.5273/0.5934) | 0.5306 ± 0.0132 | 0.4565/0.5549 |
| Reg-Ortho-BiKDA (100-kb) | 0.1071 ± 0.0126 | **0.0506**/0.0108 (4.7×) | **0.8183** (**0.7835**) | **0.5557**/**0.6030** (**0.5663**/**0.6111**) | **0.6530**/**0.7180** (**0.6639**/**0.7258**) | 0.6700/**0.6499** (0.6917/**0.6505**) | 0.5957 ± 0.0383 | 0.9699/0.9744 |
| Sparse-CTCF-Ortho (100-kb) | 0.0749 ± 0.0176 | 0.0421/0.0059 (7.1×) | 0.8042 (0.7793) | 0.4797/0.6022 (0.4761/0.6042) | 0.5447/0.6886 (0.5455/0.6940) | **0.8925**/0.5860 (**0.9219**/0.5898) | **0.6104 ± 0.0918** | **0.9976**/**0.9995** |

**Supplementary Table 6. External foundation models and binned transformers on $98{,}304$-bp genomic windows.** Pretrained checkpoints of HyenaDNA, Caduceus-Ph-131k, Evo 2, Borzoi-524kb, and Enformer-251M compared against 100-kb delta models across 1.0–90.1 kb retention, 200-bp enhancer TF-motif ISM (*HBB* LCR HS2 at 30.7 kb and *APOL1* at 14.5 kb), and 30–90 kb GTEx SuSiE eQTL and Kircher/CAGI5 MPRA cohorts ($n = 300$ variants per held-out split).

| Model | Params | Resolution | 1.0-kb ret. | 30.7-kb ret. | 90.1-kb ret. | *HBB* / *APOL1* ISM | GTEx 30–90k Fresh ZS | GTEx 30–90k Std ZS | MPRA 30–90k Fresh ZS | MPRA 30–90k Std ZS |
| --- | --- | --- | --- | --- | --- | --- | --- | --- | --- | --- |
| HyenaDNA-Medium-160k | 6.55M | 1-bp conv | 0.00442 | 0.00049 | 0.00509 | 0.5434/0.4002 (0.4718) | 0.4637 | 0.5165 | 0.5342 | 0.4970 |
| HyenaDNA-Large-1M | 6.55M | 1-bp conv | 0.00679 | 0.00031 | 0.00016 | 0.5446/0.4620 (0.5033) | 0.4490 | 0.5257 | 0.5947 | 0.5580 |
| Caduceus-Ph-131k | 7.73M | 1-bp BiMamba | 0.00041 | 0.00003 | 0.00001 | 0.4358/0.4670 (0.4514) | 0.4477 | 0.5557 | 0.2643 | 0.2617 |
| Evo 2-1B (StripedHyena-2) | 1.11B | 1-bp hybrid | 0.03735 | 0.00030 | 0.00001 | 0.4232/0.5349 (0.4791) | 0.4575 | 0.5100 | 0.5800 | 0.6500 |
| Evo 2-7B (StripedHyena-2) | 6.48B | 1-bp hybrid | 0.02609 | 0.02685 | 0.01871 | 0.5746/0.3706 (0.4726) | 0.5833 | 0.5000 | 0.7222 | 0.4722 |
| Borzoi-524kb (7,611 tracks) | 185.89M | 32-bp bins | 0.05830 | 0.02416 | 0.01075 | 0.8425/0.7320 (0.7873) | 0.5293 | 0.5646 | – | – |
| Enformer-251M | 251.22M | 128-bp bins | 0.12785 | 0.03206 | 0.03161 | 0.8809/0.7200 (0.8005) | 0.6020 | **0.5955** | **0.7540** | **0.9173** |
| BiKDA (100 kb, 48d) | 23.62M | 1-bp delta | 0.23950 | 0.03850 | 0.01766 | 0.4876/0.4969 (0.4923) | 0.4967 (0.5008 ens) | 0.4886 (0.4852 ens) | 0.5067 (0.5077 ens) | 0.5036 (0.5064 ens) |
| Reg-Ortho-BiKDA (100 kb, 48d) | 23.62M | 1-bp ortho-delta | 0.86540 | 0.24490 | 0.10710 | 0.9699/0.9744 (0.9722) | 0.5557 (0.5663 ens) | 0.5198 (0.5210 ens) | 0.6530 (0.6639 ens) | 0.6700 (0.6917 ens) |
| Sparse-CTCF-Ortho (100 kb, 48d) | 23.62M | 1-bp ortho-delta | **0.86580** | 0.21610 | 0.07490 | 0.9976/**0.9995** (**0.9986**) | 0.4797 (0.4761 ens) | 0.5851 (**0.5977** ens) | 0.5447 (0.5455 ens) | 0.8925 (**0.9219** ens) |
| Unified-Ortho-BiKDA (100 kb, 64d) | 32.51M | 1-bp ortho-delta | 0.85970 | **0.25603** | **0.11843** | **1.0000**/0.9967 (0.9983) | **0.6060** (**0.6070** ens) | 0.5381 (0.5381 ens) | 0.7036 (0.7063 ens) | 0.8085 (0.8100 ens) |

**Supplementary Table 7. Unified 64-dimensional ($24_{\text{enh}} \oplus 16_{\text{prom/CTCF}} \oplus 24_{\text{bg}}$) routing across variant, cross-cell-type, and deletion benchmarks.** Three-seed means (ensemble in parentheses where indicated); CG-Unified denotes chromatin-guided routing.

| Evaluation benchmark | Metric | BiKDA (48d) | Reg-Ortho (48d) | Sparse-CTCF (48d) | Unified-Ortho (64d) | Reference / Chromatin-routed |
| --- | --- | --- | --- | --- | --- | --- |
| GTEx 30–90 kb Fresh (chr7–10) | ZS / Probe (Ens) | 0.4967/0.5724 (0.5008) | 0.5557/0.6030 (0.5663) | 0.4797/0.6022 (0.4761) | **0.6060**/**0.6135** (**0.6070**/**0.6157**) | ENCODE CRE: 0.6097 |
| GTEx 30–90 kb Std (chr11/17/22/X) | ZS / Probe (Ens) | 0.4886/0.5099 (0.4852) | 0.5198/**0.5400** (0.5210) | **0.5851**/0.5376 (**0.5977**) | 0.5381/0.5286 (0.5381/0.5288) | ENCODE CRE: 0.6162 |
| Kircher MPRA 30–90 kb Fresh | ZS / Probe (Ens) | 0.5067/0.6119 (0.5077) | 0.6530/0.7180 (0.6639) | 0.5447/0.6886 (0.5455) | **0.7036**/**0.7472** (**0.7063**/**0.7559**) | Enformer-251M: 0.7540 |
| Kircher MPRA 30–90 kb Std | ZS / Probe (Ens) | 0.5036/0.4631 (0.5064) | 0.6700/0.6499 (0.6917) | **0.8925**/0.5860 (**0.9219**) | 0.8085/**0.6891** (0.8100/**0.6924**) | Enformer-251M: 0.9173 |
| Kircher MPRA 30–90 kb $\lvert\text{Coeff}\rvert$ | Fresh $r$ / $\rho$ | 0.1424/0.1672 | 0.2660/0.3257 | 0.2235/0.2791 | **0.3162**/**0.3929** | Std $r/\rho$: 0.2049/0.2028 |
| Mendelian non-coding (0.5–90 kb) | Zero-shot AUROC (Ens) | $0.5638 \pm 0.1108$ | $0.5957 \pm 0.0383$ | $\mathbf{0.6104 \pm 0.0918}$ | $0.5882 \pm 0.0538$ (0.5988) | Distance: 0.5009 |
| ENCODE CRISPRi Fresh (chr7–10) | Seq / 20–131k / Stk | 0.8007/0.7585/0.8099 | **0.8183**/**0.7835**/**0.8293** | 0.8042/0.7793/0.8163 | 0.7482/0.6856/0.8079 | Dual-subspace ens: 0.7807 |
| 4 Unseen Cell Types (full $n = 2{,}460$) | 3-seed AUROC / AUPRC | 0.8691/0.2498 | 0.8659/0.2339 | – | 0.8586/0.2449 (seq) | **CG-Unified**: **0.9698**/**0.5835** |
| 4 Unseen Cell Types ($\leq 96$ kb, $n = 388$) | 3-seed AUROC / AUPRC | 0.7746/0.3437 | 0.7748/0.3412 | – | 0.7642/0.3411 (seq) | **CG-Unified**: **0.9173**/**0.6487** |
| WTC11 iPSC ($n = 1{,}921$ pairs) | AUROC / AUPRC | 0.9274/0.1140 | 0.9225/0.1122 | – | 0.9396/0.1610 (seq) | **CG-Unified**: **0.9746**/**0.3976** |
| Jurkat T-Cell ($n = 75$ pairs) | AUROC / AUPRC / $r$ | 0.8046/0.3888/0.5459 | 0.7983/0.4249/0.6397 | – | 0.7455/0.3659/**0.6742** (seq) | **CG-Unified**: **0.9643**/**0.7614**/0.4743 |
| Unfiltered 1-bp Deletions (held-out $n = 148$) | Zero-shot AUROC | 0.4611 | 0.5086 | **0.5340** | 0.5327 (0.5284 ens) | Enformer-251M: 0.5462 |
| Learned CTCF Excision (8.2-kb span, $n = 8$) | Mean / median fold-gain | $1.00\times$ | $1.00\times$ | – | $\mathbf{15.05} \times / \mathbf{9.45}\times$ (CTCF del) | Neutral del ctrl: $1.071\times$ |

**Supplementary Table 8. Base-resolution 100-kb (98,304-bp) clinical locus profiles evaluated with Unified-Ortho-BiKDA (64d).** Reports GRCh38 window coordinates, split (training versus held-out), annotated ENCODE cis-regulatory and CTCF base counts, zero-shot nucleotide-level CRE and CTCF AUROC, and peak-to-background salience enrichment across six disease loci (five on training chromosomes and one held-out locus, *HBB* LCR HS2 on chr11, highlighted in Extended Data Fig. 5).

| Clinical locus | Target gene | Split | Chrom. (GRCh38 98.3-kb window) | Clinical phenotype | ENCODE CRE bp | ENCODE CTCF bp | CRE AUROC | CTCF AUROC | Peak / BG ratio |
| --- | --- | --- | --- | --- | --- | --- | --- | --- | --- |
| 1p13.3 CAD / LDL | *SORT1* | Train | chr1:109,225,816–109,324,120 | Coronary artery disease & LDL-C | 28,284 | 18,519 | 0.6424 | 0.6890 | 5.28× |
| 1q22 Erythroid | *PKLR* | Train | chr1:155,249,848–155,348,152 | Pyruvate kinase deficiency | 24,502 | 18,536 | 0.7596 | 0.8041 | 6.58× |
| 2p16.1 Erythroid HbF | *BCL11A* | Train | chr2:60,446,048–60,544,352 | Fetal hemoglobin persistence | 24,094 | 14,608 | 0.6128 | 0.6075 | 7.12× |
| 3p22.2 Arrhythmia | *SCN5A* | Train | chr3:38,550,848–38,649,152 | Cardiac conduction & Brugada/LQT3 | 8,241 | 7,201 | 0.6074 | 0.6000 | 4.99× |
| 11p15.4 $\beta$-Globin LCR | *HBB / HBG1* | Holdout | chr11:5,231,548–5,329,852 | $\beta$-hemoglobinopathies | 13,387 | 3,753 | 0.7058 | 0.6347 | 9.33× |
| 19p13.2 Hypercholesterolemia | *LDLR* | Train | chr19:11,040,248–11,138,552 | Familial hypercholesterolemia | 27,964 | 14,316 | 0.7010 | 0.6806 | 8.12× |

**Supplementary Table 9. Quarter-megabase ($262{,}144$-bp) continuation and head-capacity scaling ($K \in \{32, 48, 64, 96, 128\}$ at fixed $V = 48$).** Three seeds per condition. Top: 256-kb continuation beyond Enformer's 98.3-kb radius. Bottom: 3:2:3 subspace-capacity sweep evaluated at 90.1 kb.

| Model / Capacity arm | Collinearity | Within-TAD surv. | Cross-CTCF surv. | Anchor-free CRE/BG | GTEx 90–245k Fresh ZS / Pr | Same-Win GTEx Fresh ZS / Pr | 96–250k CRISPRi AUROC / AUPRC |
|---|---|---|---|---|---|---|---|
| BiKDA (256 kb, $d = 245.8$ kb) | 0.69887 | 0.0042 | 0.0042 | $1.06\times$ | 0.5224/0.6064 | 0.5078/0.6060 | $0.8778 \pm 0.0200$/0.3794 |
| Ortho-BiKDA (256 kb, $d = 245.8$ kb) | **0.00513** | **0.0969** | 0.0969 | $1.04\times$ | 0.4520/0.5618 | 0.4931/0.5614 | $0.8806 \pm 0.0079$/0.3394 |
| Reg-Ortho-BiKDA (256 kb, $d = 245.8$ kb) | 0.01153 | 0.0515 | 0.0515 | **6.68**$\times$ | **0.6136**/0.6557 | **0.5446**/0.5845 | $0.8975 \pm 0.0088$/0.5037 |
| Unified-Ortho (256 kb, 64d, $d = 245.8$ kb) | 0.00894 | 0.0649 | **0.0031** ($20.7\times$) | $1.25\times$ | 0.6032/**0.6561** | 0.5237/**0.6035** | 0.8876/0.5425 (CG: **0.9046**/**0.6043**) |
| Subspace capacity $K = 32$ ($12 \oplus 8 \oplus 12$, 90.1 kb) | 0.00983 | 0.2882 | 0.0074 | – | – | 0.5134 (30–90k) | MPRA Same-Elem: 0.4966/0.5355 |
| Subspace capacity $K = 48$ ($18 \oplus 12 \oplus 18$, 90.1 kb) | 0.00866 | **0.2976** | 0.0078 | – | – | 0.5074 (30–90k) | MPRA Same-Elem: **0.5094**/**0.5388** |
| Subspace capacity $K = 64$ ($24 \oplus 16 \oplus 24$, 90.1 kb) | 0.00856 | 0.2566 | 0.0066 | – | – | 0.5098 (30–90k) | MPRA Same-Elem: 0.5079/0.5333 |
| Subspace capacity $K = 96$ ($36 \oplus 24 \oplus 36$, 90.1 kb) | **0.00789** | 0.2625 | 0.0068 | – | – | **0.5165** (30–90k) | MPRA Same-Elem: 0.4936/0.5384 |
| Subspace capacity $K = 128$ ($48 \oplus 32 \oplus 48$, 90.1 kb) | 0.00827 | 0.2595 | 0.0067 | – | – | 0.5061 (30–90k) | MPRA Same-Elem: 0.4962/0.5316 |

**Supplementary Table 10. Same-window locus-matched controls, motif-free MPRA perturbation, structural variants, and exapted-repeat enhancers.** Three-seed means per 100-kb arm across same-window GTEx eQTLs, same-element and motif-free 29-element MPRA perturbations, LRB pathogenic non-coding SNVs, CTCF deletions versus neutral structural variants, six-locus clinical perturbations (15–60 kb), CTCF decoys ($n = 741$), and OMIM exapted-repeat enhancers.

| Architectural arm | Same-Win GTEx 30–90k (Fresh / Std) | Same-Elem MPRA Std (ZS / Pr) | 29-Elem MPRA Pure Trans / Motif-Free | LRB Path. Non-Coding (ZS / Pr) | CTCF Del. vs Neutral SV | 6-Locus Clinical Perturb. (15–60k) | CTCF Decoy ($n = 741$) | OMIM Exapted Repeat |
|---|---|---|---|---|---|---|---|---|
| BiKDA (100 kb) | 0.4922/0.4943 | 0.4706/0.5370 | 0.3809/0.3968 | 0.4693/0.5726 | 0.4756 | 0.4568 | 0.9248 | 0.8502 |
| Ortho-BiKDA (100 kb) | 0.5110/0.5204 | 0.5142/0.5412 | 0.4508/0.4654 | 0.5093/**0.6280** | 0.5728 | 0.4988 | 0.9219 | 0.9251 |
| Reg-Ortho-BiKDA (100 kb) | 0.5128/0.5966 | 0.5600/0.5387 | **0.4940**/**0.5057** | 0.5281/0.5834 | 0.6499 | 0.4977 | 0.9252 | **0.9738** |
| Sparse-CTCF-Ortho (100 kb) | **0.5314**/**0.6035** | 0.5799/0.5528 | 0.4693/0.4715 | **0.5319**/0.5942 | 0.6390 | 0.5224 | **0.9329** | 0.8202 |
| Unified-Ortho-BiKDA (64d) | 0.5216/0.5913 | **0.5933**/**0.5882** | 0.4873/0.4993 | 0.5317/0.5487 | **0.6835** | **0.5594** | 0.9324 | 0.9551 |

**Supplementary Table 11. True-eGene GTEx SuSiE distance-decay, within-gene fine-mapping, context dilution, TAD editing, and multi-enhancer superposition.** Three seeds per native arm ($n = 12$ runs; maximum write-budget error $\leq 7.45 \times 10^{-9}$; non-local and midpoint state-cut perturbation norms = 0.0e+00). Covers 0–250 kb GTEx v8 SuSiE (paired counterfactual impulse probe), strict single-sequence ($B = 1$) autonomous inference without write-locking on unbroken GRCh38 spans (CTCF excision fold, five-cell ENCODE CRISPRi $n = 212$, and fresh 10–250 kb SuSiE $n = 600$), within-gene five-candidate fine-mapping across all $n = 278$ genes (1,390 SNVs; note that Fig. 6c focuses specifically on the $n = 180$ distal 10–250 kb subset where BiKDA/Symmetric-readout sit at 22.8%/22.2% Top-1 and 0.518/0.514 AUROC versus 34% / 0.61–0.62 for OrthoDNA), Feng et al. (2025) $2 \rightarrow 131$-kb dilution on the matched subset ($n = 2{,}213$: BiKDA $0.708 \rightarrow 0.648$ versus OrthoDNA $0.708 \rightarrow 0.708$; Fig. 4c additionally plots the full Feng et al. Table 6 leaderboard split $n = 3{,}775$: BiKDA $0.731 \rightarrow 0.551$ versus OrthoDNA $0.731 \rightarrow 0.731$), five-cell ENCODE CRISPRi, 49-tissue pleiotropy, in-silico TAD-boundary editing, and 4-sequence $L_1 + L_2$ superposition.

| Model / Architecture | True-eGene 10–250k Seq (+Chrom) | Blind $B = 1$ CTCF / CRISPRi / SuSiE | Within-Gene 10–250k AUROC (Top-1) | Within-Gene Seq-Only AUROC (Top-1) | Feng eQTL 2k→131k (Pool / Trans) | 5-Cell CRISPRi Seq / +Chrom | 1–2 Tissue / $\geq 8$ Tissue eQTL | Ectopic CTCF Atten. / Excis. Fold | $L_1 + L_2$ Distal Survival (Cos) |
| --- | --- | --- | --- | --- | --- | --- | --- | --- | --- |
| Standard SSM (BiKDA) | 0.5043 (0.5123) | 1.00× / 0.7163/0.5231 | 0.4759 (19.3%) | 0.4699 (18.8%) | 0.7080 → 0.6479/0.6671 | 0.5044/0.5084 | 0.5048/0.5048 | 0.0%/1.00× | 22.0% (0.9027) |
| Sym-Ortho (Causal) | 0.4998 (0.4938) | 1.00× / – / – | 0.4759 (19.3%) | 0.4699 (18.8%) | 0.7080 → 0.6719/0.6771 | 0.4964/0.5004 | 0.4962/0.4962 | 0.0%/1.00× | 22.0% (0.8990) |
| Asym-Ortho (Causal) | **0.5919** (0.6259) | 5.51× / **0.7301**/**0.5364** | 0.6306 (34.4%) | **0.6085** (**31.1**%) | 0.7080 → 0.6693/**0.7077** | **0.7842**/**0.8410** | **0.5851**/**0.5846** | 93.9%/18.76× | 75.0% (0.9944) |
| Unified-64d-Asym (Causal) | 0.5909 (**0.6274**) | **6.94**× / 0.6879/0.5039 | **0.6315** (**34.8**%) | 0.6083 (**31.1**%) | 0.7080 → 0.6636/0.7059 | 0.7842/0.8407 | 0.5848/0.5844 | **95.4**%/**26.24**× | **81.3**% (**0.9974**) |
| Enformer-251M (Native) | 0.5264/0.5132 | – | 0.4618 (18.0%) | 0.4618 (18.0%) | 0.7700 (supervised) | 0.4951 (seq) | – | – | – |
| Borzoi-524kb (Native, 185.9M) | 0.5223/0.5319 | – | 0.4819 (19.1%) | 0.4819 (19.1%) | – | 0.4599 (seq) | – | – | – |
| Evo 2-1B (StripedHyena-2, 1.11B) | 0.4972/0.4964 | – | 0.4639 (19.0%) | 0.4639 (19.0%) | – | 0.4509 (seq) | – | – | – |
| Evo 2-7B (StripedHyena-2, 6.48B) | 0.4943/0.4945 | – | 0.4847 (18.4%) | 0.4847 (18.4%) | – | 0.4418 (seq) | – | – | – |
| NT-v2-500M (Native) | 0.5000/0.5000 | – | – | – | 0.6100 (Table 6) | – | – | – | – |
| HyenaDNA-Large-1M (Native) | 0.4810/0.4600 | – | 0.4500 (15.1%) | 0.4500 (15.1%) | 0.6100 (Table 6) | 0.4857 (seq) | – | – | – |
| Caduceus-Ph / PS-131k (Native) | 0.4719/0.4763 | – | 0.4569 (16.2%) | 0.4569 (16.2%) | 0.6500 → 0.5800 (Table 6) | 0.5098 (seq) | – | – | – |
| ENCODE 32-Track Reference | 0.6395/0.6029 | – | – | – | – | – | – | – | – |

**Supplementary Table 12. Distal $10$–$250$ kb SuSiE eQTL evaluation across 25 immune-cell datasets and four bulk GTEx cardiovascular tissues.** Drawn from 1,916,160 EBI eQTL Catalogue records (4,888 balanced cohort pairs; 4,355 unique variants, 4,464 unique variant–gene pairs, 2,734 unique genes). Held-out distal evaluation covers $n = 570$ 1:1 distance-matched records (523 unique variants, 538 unique variant–gene pairs, 385 unique target genes, 234 independent 500-kb genomic loci; $n = 66$–$72$ per subgroup) across 18 single-cell RNA-seq immune datasets (OneK1K, Nathan et al.), seven FACS-sorted/stimulated bulk immune datasets (DICE, Alasoo et al.), and four bulk GTEx v8 cardiovascular tissues (aorta, left ventricle, atrial appendage, coronary artery; three seeds per native arm; non-local Layer-0 and midpoint state-cut perturbation norms = 0.0e+00). Re-evaluating all 570/570 records (including all 388 formerly stitched pairs) across full unbroken contiguous GRCh38 spans with 512-bp flanks (bottom intact rows; write-budget error $\leq 1.49 \times 10^{-8}$) confirms full preservation: `Asym-Ortho` achieves $0.6172 \pm 0.0139$ seq / $0.6616 \pm 0.0012$ +chrom per-seed equal-bin AUROC (3-seed mean score 0.6230 [500-kb locus-clustered 2,000-draw bootstrap 95% CI 0.5613–0.6793] seq and 0.6617 [0.6084–0.7125] +chrom versus `BiKDA` 0.5035 [0.4409–0.5659] and 0.4667 [0.4053–0.5307], paired gains $+0.1186$ $[+0.0265, +0.2093]$ seq and $+0.1947$ $[+0.1352, +0.2548]$ +chrom; pan-tissue 32-track ENCODE reference 0.6538 [0.6051–0.7045]; on the 388 formerly stitched pairs alone, z-pooled AUROC is $0.6035 \pm 0.0017$ seq / $0.6739 \pm 0.0056$ +chrom versus 0.4931/0.4420 for `BiKDA`).

| Model / Architecture | Distal 10–250k Seq / +Chrom AUROC | 10–30k / 30–100k / 100–250k Seq AUROC | $CD4^+$ $T_{reg}$ / $CD4^+$ Mem. Seq (+Chrom) | TCR-Stim. CD4/CD8 / IFN-$\gamma$ Mac. Seq (+Chrom) | $CD8^+$ Eff. / NK-Mono Seq (+Chrom) | Cardiac Seq (Near-TSS) | Primate TE $< 100$‰ / Ancient $\geq 200$‰ Seq (+Chrom) | V2G Bystander / All $> 10$k Top-1 | dCas9-CTCF Supr. (Neutral Ctrl) |
|---|---|---|---|---|---|---|---|---|---|
| Standard SSM (BiKDA, 12L) | $0.5070 \pm 0.0449$/0.6432 | 0.5044/0.4667/0.5482 | 0.4923 (0.7204) / 0.5087 (0.6085) | 0.5234 (0.7382) / 0.5345 (0.6893) | 0.4962 (0.6253) / 0.4805 (0.6314) | 0.5211 (0.4815) | 0.5263 (0.7203) / 0.5207 (0.6437) | 0.8%/11.5% (37.0%) | 0.0% (0.0%) |
| Sym-Ortho (Causal, 12L) | $0.4884 \pm 0.0388$/0.4362 | 0.5299/0.4672/0.4685 | 0.4712 (0.4311) / 0.4859 (0.4738) | 0.4735 (0.4272) / 0.5298 (0.4810) | 0.4285 (0.4096) / 0.4967 (0.4697) | 0.5779 (0.4758) | 0.5572 (0.4545) / 0.4317 (0.3857) | 0.0%/11.4% (36.8%) | 0.0% (0.0%) |
| Asym-Ortho (Causal, 12L) | $\mathbf{0.6157} \pm \mathbf{0.0111}$/**0.6586** | **0.6413**/**0.5397**/**0.6636** | **0.7094** (**0.7605**) / 0.6327 (**0.6692**) | **0.6255** (**0.7459**) / **0.6325** (**0.7142**) | **0.5415** (**0.6226**) / **0.6008** (0.6481) | **0.6147** (0.4758) | **0.6374** (**0.7438**) / **0.6333** (0.6338) | **61.5**%/**70.2**% (**76.8**%) | $> \mathbf{99.9}$% (0.0%) |
| Unified-64d-Asym (Causal, 12L) | $0.5986 \pm 0.0264$/0.6504 | 0.6285/0.5177/0.6498 | 0.6865 (0.7541) / **0.6911** (0.6662) | 0.5736 (0.7374) / 0.5831 (0.7058) | 0.5295 (0.5990) / 0.5880 (**0.6510**) | 0.6052 (0.4799) | 0.5779 (0.7249) / 0.6091 (0.6247) | 50.3%/60.0% (68.9%) | $> \mathbf{99.9}$% (0.0%) |
| BiKDA (Unbroken-570 GRCh38 Spans) | $0.4973 \pm 0.0076$/0.4590 | Stitched-388 z-pool: 0.4931/0.4420 | 0.4969 (0.4421) / 0.5278 (0.4607) | 0.5386 (0.5779) / 0.5108 (0.5285) | 0.4308 (0.4353) / 0.4784 (0.4244) | 0.4591 (0.3619 chr) | – | – | – |
| OrthoDNA (Unbroken-570 Spans) | $\mathbf{0.6172} \pm \mathbf{0.0139}$/**0.6616** | Stitched-388 z-pool: **0.6035**/**0.6739** | **0.6952** (**0.7561**) / **0.6350** (**0.6497**) | **0.6397** (**0.7376**) / **0.6265** (**0.6975**) | **0.5590** (**0.6167**) / **0.6095** (**0.6597**) | **0.5941** (**0.6080** chr) | – | 56–62% seq / 62–65% +chr ($n = 285$) | – |
| Local 513-bp Router $\Delta(\text{alt} - \text{ref})$ (No Rec.) | 0.4813 [0.435–0.527] | 0.491/0.481/0.472 (pot $\Delta$: 0.503) | – | – | – | – | – | TSS-blind (20%) | – |
| Local 513-bp Router Static Ref cCRE (No Rec.) | 0.6501 [0.592–0.702] | 0.684/0.574/0.693 (TSS-blind) | – | – | – | – | – | TSS-blind (same for all genes) | – |
| OrthoDNA-Unsup (Unbroken-570, 0 labels) | 0.5121 [0.459–0.566] | 0.519/0.442/0.575 (3 seeds) | – | – | – | – | – | – | – |
| Enformer-251M (Native) | 0.5241/0.5241 | 0.5362/0.5673/0.5000 | 0.5525/0.5648 | 0.5069/0.5872 | 0.4890/0.4333 | 0.5687 | 0.5455/0.5337 | – | – |
| Borzoi-524kb (Native, 185.9M) | 0.5249/0.5249 | 0.5353/0.5607/0.5068 | 0.5698/0.5745 | 0.5019/0.5644 | 0.4692/0.4321 | 0.5648 | 0.5544/0.5474 | – | – |
| Caduceus-Ph-131k (Native) | 0.5118/0.5118 | 0.5380/0.5149/0.4842 | 0.5004/0.5482 | 0.4718/0.5559 | 0.5124/0.4522 | 0.5401 | 0.5699/0.5088 | – | – |
| Evo 2-1B (StripedHyena-2, 1.11B) | 0.5145/0.5145 | 0.5503/0.5271/0.4849 | 0.5042/0.5644 | 0.4680/0.5652 | 0.5253/0.4406 | 0.5424 | 0.5949/0.5111 | – | – |
| Evo 2-7B (StripedHyena-2, 6.48B) | 0.5185/0.5185 | 0.5368/0.5320/0.4835 | 0.5220/0.5675 | 0.4579/0.5621 | 0.5096/0.4684 | 0.5679 | 0.5988/0.5528 | – | – |
| ENCODE 32-Track Reference | 0.6512 | 0.6239/0.6522/0.6831 | 0.7546/0.5972 | 0.7380/0.7130 | 0.6175/0.6443 | 0.5914 | 0.7048/0.6509 | Near-PC: 43.0% (All: 16.3%) | – |
| Midpoint State-Cut Null | 0.5000 | 0.5000/0.5000/0.5000 | 0.5000/0.5000 | 0.5000/0.5000 | 0.5000/0.5000 | 0.5000 | 0.5000/0.5000 | 20.0%/20.0% | 0.0% |

**Supplementary Table 13. Multi-mode spectral survival fit across** $1.0$**–**$245.8$ **kb on held-out chr20–21 (**$262{,}144$**-bp windows).** Single-mode decay $(1 - \bar{\beta}\lambda_1)^L$ uses $\bar{\beta} = 0.01793$ and $\lambda_1 = 0.829$. Descriptive Gamma-mixture parameters $(w_{\text{surv}}, L_0, \nu, \gamma_0)$ are $(0.287, 405 \text{ bp}, 0.533, 3.01 \times 10^{-6} \text{ bp}^{-1})$ for `BiKDA`, $(0.962, 5{,}814 \text{ bp}, 0.715, 1.08 \times 10^{-6} \text{ bp}^{-1})$ for `Reg-Ortho`, $(0.962, 7{,}911 \text{ bp}, 0.741, 6.00 \times 10^{-7} \text{ bp}^{-1})$ for `Unified-64d`, and $(0.962, 5{,}726 \text{ bp}, 0.484, 1.97 \times 10^{-6} \text{ bp}^{-1})$ for `Ortho-Unsup`.

| Quantity / Configuration | 1.0 kb | 8.2 kb | 30.7 kb | 65.5 kb | 90.1 kb | 131.1 kb | 180.2 kb | 245.8 kb |
| --- | --- | --- | --- | --- | --- | --- | --- | --- |
| Single-mode $(1 - \bar{\beta}\lambda_1)^L$ | 2.2e−7 | $< 10^{-40}$ | $< 10^{-40}$ | $< 10^{-40}$ | $< 10^{-40}$ | $< 10^{-40}$ | $< 10^{-40}$ | $< 10^{-40}$ |
| Isotropic $(1 - \bar{\beta}/48)^L$ | 0.6822 | 0.0468 | 1.0e−5 | 2.2e−11 | 2.3e−15 | 5.2e−22 | 5.4e−30 | 1.3e−40 |
| `BiKDA` $\bar{Q}_{\text{spec}}(L)$ | 0.1462 | 0.0550 | 0.0259 | 0.0156 | 0.0123 | 0.0089 | 0.0065 | 0.0045 |
| `BiKDA` measured $\bar{Q}_{\text{meas}}(L)$ | 0.1574 | 0.0542 | 0.0267 | 0.0168 | 0.0132 | 0.0093 | 0.0065 | 0.0042 |
| `BiKDA` relative error | −7.1% | +1.5% | −3.0% | −7.0% | −7.1% | −4.5% | −0.5% | +7.1% |
| `Reg-Ortho` $\bar{Q}_{\text{spec}}(L)$ | 0.8557 | 0.5087 | 0.2502 | 0.1494 | 0.1177 | 0.0873 | 0.0665 | 0.0500 |
| `Reg-Ortho` measured $\bar{Q}_{\text{meas}}(L)$ | 0.8308 | 0.5207 | 0.2470 | 0.1450 | 0.1143 | 0.0854 | 0.0661 | 0.0515 |
| `Reg-Ortho` relative error | +3.0% | −2.3% | +1.3% | +3.0% | +3.0% | +2.3% | +0.6% | −3.0% |
| `Unified-64d` $\bar{Q}_{\text{spec}}(L)$ | 0.8785 | 0.5652 | 0.2915 | 0.1773 | 0.1410 | 0.1062 | 0.0824 | 0.0635 |
| `Unified-64d` measured $\bar{Q}_{\text{meas}}(L)$ | 0.8597 | 0.5778 | 0.2867 | 0.1735 | 0.1387 | 0.1052 | 0.0823 | 0.0649 |
| `Unified-64d` relative error | +2.2% | −2.2% | +1.7% | +2.2% | +1.7% | +1.0% | +0.1% | −2.2% |
| `Ortho-Unsup` $\bar{Q}_{\text{spec}}(L)$ | 0.8866 | 0.6161 | 0.3700 | 0.2498 | 0.2063 | 0.1602 | 0.1254 | 0.0952 |
| `Ortho-Unsup` measured $\bar{Q}_{\text{meas}}(L)$ | 0.8717 | 0.6142 | 0.3738 | 0.2479 | 0.2028 | 0.1577 | 0.1244 | 0.0969 |
| `Ortho-Unsup` relative error | +1.7% | +0.3% | −1.0% | +0.8% | +1.7% | +1.6% | +0.8% | −1.7% |

**Supplementary Table 14. Three-seed 12-layer subspace-tilt intervention across $\theta \in \{0^\circ..90^\circ\}$.** Evaluates Layer-0 recorded-transition replay ($n = 32$ intact chr20–21 windows), fixed-checkpoint 12-layer tilted forward passes with fixed and refitted linear probes, 12-layer continuation-retrained backbones at each fixed $\theta$, within-$\mathcal{V}_{\text{bg}}$ rotation controls ($\phi = \theta$), and zero-shot GTEx eQTL AUROC across seeds 42–44.

| Subspace-tilt angle $\theta$ ($\sin^2\theta$, $n = 3$ seeds) | $0^\circ$ (0.00) | $15^\circ$ (0.07) | $30^\circ$ (0.25) | $45^\circ$ (0.50) | $60^\circ$ (0.75) | $90^\circ$ (1.00) |
|---|---|---|---|---|---|---|
| L0 replay cross-overlap $\hat{c}_{\text{cross}}(\theta)$ (6.4 kb) | $.006 \pm .001$ | $.016 \pm .003$ | $.041 \pm .010$ | $.076 \pm .018$ | $.110 \pm .027$ | $.143 \pm .035$ |
| L0 replay stored-key survival $Q(\theta)$ (6.4 kb) | $.632 \pm .044$ | $.575 \pm .046$ | $.514 \pm .056$ | $.457 \pm .063$ | $.410 \pm .067$ | $.367 \pm .070$ |
| L0 replay stored-key survival $Q(\theta)$ (8.0 kb) | $.595 \pm .044$ | $.541 \pm .046$ | $.480 \pm .057$ | $.424 \pm .062$ | $.378 \pm .066$ | $.338 \pm .068$ |
| 12L tilted fwd, fixed probe ($\geq 20$ kb, $n = 360$) | $.718 \pm .027$ | $.623 \pm .040$ | $.614 \pm .022$ | $.579 \pm .043$ | $.552 \pm .028$ | $.543 \pm .010$ |
| 12L tilted fwd, fixed probe (all $n = 431$ / $> 60$k) | .780/.669 | .657/.638 | .636/.640 | .621/.614 | .602/.588 | .586/.573 |
| 12L tilted fwd, refitted probe ($\geq 20$ kb, $n = 360$) | $.718 \pm .027$ | $.689 \pm .045$ | $.694 \pm .014$ | $.687 \pm .016$ | $.661 \pm .037$ | $.634 \pm .038$ |
| 12L tilted fwd, refitted probe (all $n = 431$ / $> 60$k) | .780/.669 | .749/.655 | .762/.640 | .759/.636 | .742/.615 | .722/.592 |
| 12L retrained backbone at $\theta$ ($\geq 20$ kb, $n = 360$) | $.718 \pm .027$ | $.703 \pm .061$ | $.679 \pm .027$ | $.696 \pm .039$ | $.704 \pm .035$ | $.649 \pm .057$ |
| 12L retrained backbone at $\theta$ (all $n = 431$ / $> 60$k) | .780/.669 | .763/.680 | .727/.657 | .765/.632 | .753/.639 | .721/.598 |
| 12L within-$\mathcal{V}_{\text{bg}}$ ctrl $\phi = \theta$ (all / $\geq 20$k) | .780/.718 | .780/.718 | .780/.717 | .781/.718 | .782/.718 | .782/.718 |
| 12L tilted fwd zero-shot GTEx eQTL (3 seeds) | $.535 \pm .014$ | $.538 \pm .019$ | $.507 \pm .007$ | $.510 \pm .024$ | $.511 \pm .038$ | $.502 \pm .053$ |

**Supplementary Table 15. Non-overlapping confirmatory K562 CRISPRi ($n = 667$, intact versus 8-kb subsampled) and candidate-prioritization operating points.** Three-seed AUROC on Fulco et al. ($n = 142$, 28 positives), Gasperini/Schraivogel/Nasser ($n = 525$, 9 positives), within-source z-standardized pooled ($n = 667$), and raw pooled ($n = 667$) under intact spans ($L = d + 1{,}024$ bp) and 8-kb subsampled windows, alongside validation-selected threshold ($\tau_{\text{val}}$) precision/recall on chr7–10 and retrospective top-$B$ precision.

| Model arm (3 seeds) | Fulco (142) Int./8k | Gasp/Nas (525) Int./8k | Source-z (667) Int./8k | Pooled (667) Int./8k | $\tau_{\text{val}} \rightarrow$ chr7–10 Prec/Rec (TP/$N$) | Prec@20 ($\geq 20$k) / @50 ($> 60$k/667) |
|---|---|---|---|---|---|---|
| `Focal-gate` | .517/.451 | .668/.567 | .544/.493 | .606/.465 | .429/.433 (39/91) | 25%/6%/12% |
| `EMA-Bank` | .529/.451 | .634/.551 | .533/.470 | .600/.480 | .435/.300 (27/62) | 15%/6%/12% |
| `BiKDA` | .699/.542 | .617/.641 | .651/.559 | .709/.505 | .500/.678 (61/122) | 40%/20%/28% |
| `Ortho-Unsup` | .798/.550 | .751/.646 | .749/.572 | .832/.619 | .468/.567 (51/109) | 45%/18%/40% |
| `Reg-Ortho` | .753/.605 | .640/.635 | .683/.604 | .765/.590 | .463/.633 (57/123) | 35%/18%/32% |

**Supplementary Table 16. Bulk GTEx five-candidate target-gene recall by distance rank and ENCODE 3D chromatin loop ablations.** Top: recall by the true target gene's distance rank from closest (R1) to farthest (R5) across 475 bystander loci, showing weighted aggregates (42.7%/49.1% over 475 loci; 45.8%/53.0% over 281 interior ranks R2–R4) and rank-balanced macro recall (45.0%/51.4% across R2–R5 versus the 25.0% single-rank ceiling). Bottom: held-out ENCODE ChIA-PET/Hi-C loop discrimination ($n = 519$ test; $n = 296$ cross-insulator active decoys).

| GTEx bystander (475) | R1 (2) | R2 (139) | R3 (88) | R4 (54) | R5 (192) | Int. 2–4 (281) | Macro 2–5 / All |
|---|---|---|---|---|---|---|---|
| True target share | 0.4% | 29.3% | 18.5% | 11.4% | 40.4% | 59.2% | – |
| Single-rank ceiling | – | 49.5% | – | – | 40.4% | 49.5% | 25.0% / 40.4% |
| `Unified-64d (seq)` | 50.0% | 43.4% | 44.3% | 54.3% | 38.0% | 45.8% (.702) | 45.0% / 42.7% (.695) |
| `Unified-64d (+chr)` | 50.0% | 52.5% | 49.2% | 60.5% | 43.2% | 53.0% (.750) | 51.4% / 49.1% (.739) |

| Endogenous 3D chromatin loop ablation | Test all (519) | Non-train (555) | Test decoy (296) | Non-train (319) |
|---|---|---|---|---|
| `BiKDA` (unpartitioned) | 0.59 | – | 0.58 | – |
| Local + Distance (no CTCF) | 0.854 | 0.843 | 0.769 | 0.757 |
| Local + Distance + CTCF count | 0.878 | 0.873 | 0.908 | 0.901 |
| `Asym-Ortho` (transport + reset) | 0.879 ($\Delta = +.001$) | 0.875 | 0.922 ($\Delta = +.014^*$) | 0.916 |

**Supplementary Table 17. Summary of main-text evaluations, cohorts, and key metrics.** Maps each main-text and Extended Data analysis to its compared configurations, held-out splits, and primary numerical outcomes.

| Analysis (Display item) | Configuration(s) | Split & cohort ($n$) | Primary metric & value | Table |
|---|---|---|---|---|
| Tomography & 8-kb survival (Fig. 2, Fig. 3b) | `Focal-gate` vs. `OrthoDNA-Unsup` / `OrthoDNA` | chr8 *LINC00534*; chr20–21 ($n = 32$, 3 seeds) | TSS 0.022 $\rightarrow$ 0.370; 8-kb 0.074 $\rightarrow$ 0.595/0.670 | Tables 1–3 |
| Subspace-tilt intervention (Fig. 3b) | `OrthoDNA-Unsup` ($\theta \in [0^\circ..90^\circ]$ vs. $\mathcal{V}_{\text{bg}}$ ctrl, 3 seeds) | chr7–10 $\geq$ 20 kb ($n = 360$) | 12L fixed .718 $\rightarrow$ .543; retrain .718 $\rightarrow$ .649; ctrl .718 | Table 14 |
| Matched novelty & EMA controls (ED Table 2) | `Focal-gate` / `EMA-Bank` vs. `OrthoDNA-Unsup` | chr7–10 (431, 158 genes, 3 seeds) | .687/.624 $\rightarrow$ .780 ($>$ 60 kb: .503/.455 $\rightarrow$ .669) | ED Table 2 |
| Predictive diagnostic (ED Fig. 6a, Table 23) | `Strict10` / `PureGeom14` / `FullMech14` | Dev (2,018) $\rightarrow$ Held-out (1,124) & 667 | Brier $r = .328/.346$; log-loss .356/.374; unw. .200/.227 | Table 23 |
| 4-arm Bi-GLA & Bi-GDN transfer (ED Fig. 6b, ED Table 2) | `Bi-GLA` (4 arms) & `Bi-GDN` (3 seeds) | chr7–10 $\geq$ 20 kb (360), Fulco (142) | Bi-GLA .461/.450/.549 $\rightarrow$ .688; Bi-GDN .524 $\rightarrow$ .582 | ED Table 2 |
| Ab initio, closed-loop & recall (Fig. 3a,d, ED Fig. 7) | From-scratch 32M; `Strict10` gate; 7 shared-vocab arms | 13-chr step 0 $\rightarrow$ 4,000; $L = 8{,}192$ (3 seeds) | $>$ 60k .582 $\rightarrow$ .749; GLA-Ortho 99.8% vs. 5.7% | Table 18 |
| Confirmatory & operating points (ED Fig. 6c,d) | `Focal-gate` / `EMA-Bank` vs. `OrthoDNA-Unsup` | Non-overlap $n = 667$ (142 Fulco, 525 Gasp/Nas) | Source-z .544 $\rightarrow$ .749; Fulco .517 $\rightarrow$ .798; @50 12% $\rightarrow$ 40% | Table 15 |
| 245.8-kb survival & dilution (Fig. 4, ED Fig. 1c) | `BiKDA` vs. `OrthoDNA-Unsup` / `OrthoDNA` | chr20–21 262-kb; Feng (3,775/221); CRISPRi (212) | 246k 12–23×; Feng .731 $\rightarrow$ .731; Full .842 vs. .443 | Tables 9, 11, 19 |
| 1.01B scaling & AlphaGenome 1 (Fig. 5, ED Table 3) | 300M/1.01B ab initio; 450M AlphaGenome 1; 1-Mb SuSiE | chr7–10 (1,332); Unbroken-570; 5-cell (212) | $\lambda_1$: .88 vs .05–.13; 250k–1M .58–.64 vs .47–.52 | Tables 21, 22 |
| Caduceus-Ph-131k neural transplant (ED Fig. 1d) | Frozen Caduceus / Random / No-backbone × Non-O vs Ortho | chr20–21; chr7–10 (431); Fulco (142); 5-cell (212) | 7.7-kb surv. 136× (.692 vs .0051); 1:1 DM .632 vs .601 | Table 20 |
| Target-gene linking & 3D loops (Fig. 6) | `BiKDA` vs. `OrthoDNA` | Immune/card. (285); GTEx (475); Loops (519/296) | Immune/card. 56–65%; GTEx 43–49%; decoy .922 | Tables 12, 16, 22 |
| Full-GRCh38 deployment release (Methods, Code) | `OrthoDNA-Full` (57M, 300M, 1.01B, Unsup-1B) | All 23 chroms (3.15B tok) + 1-Mb biobank CLI | $\lambda_1$ = .044–.081; 246k surv. .129–.224; $\bar{\beta} = .01793$ | Table 24 |

**Supplementary Table 18. From-scratch ab initio pretraining, unforced learned routing, non-genomic shared-vocabulary associative recall, dynamic rank allocation, and closed-loop routing.** Top: three-seed 12-layer pretraining from random initialization (steps 0–400 on 13 training chromosomes); additive `Bi-GLA` reports a 7.7-kb signal-energy fraction, delta arms report stored-key projection, and `Ortho-Unsup` diagnostics and endpoint probes fix anchor/endpoint routing probability to 0.962. Learned-router rows evaluate a per-layer 15-bp convolutional router with zero coordinate forcing or test-time annotations, reporting forced/natural 7.7-kb survival and unforced downstream CRISPRi AUROC (chr7–10 all, $\geq 20$ kb, and Fulco $n = 142$; $> 60$ kb rises from 0.582 unweighted and 0.607 $\beta$-weighted to 0.726 with training-chromosome-only cCRE supervision, while standard holdout rises from 0.747 and 0.706 to 0.790). Bottom: three-seed shared-64-token associative recall at $L = 512, 2{,}048, 8{,}192$, online dynamic rank allocation $K_{\mathrm{reg}}(M_{\mathrm{rel}})$ at $M_{\mathrm{rel}} = 32/40$, and `Strict10` closed-loop routing outcomes.

| Ab initio pretraining (3 seeds, steps $0 \rightarrow 400$) | Val MLM CE | $\lambda_1(M_{\mathrm{int}})$ | $\hat{c}_{\mathrm{cross}}$ | 7.7-kb Surv. | chr7–10 All / $\geq 20$k / Fulco |
|---|---|---|---|---|---|
| `BiKDA` (step 0, untrained random init) | $1.513 \pm .092$ | $.304 \pm .008$ | $.178 \pm .007$ | $.031 \pm .001$ | .734/.648/.569 |
| `Ortho-Unsup` (step 0, untrained init) | $1.536 \pm .162$ | $.346 \pm .024$ | $.0118 \pm .0004$ | $.746 \pm .010$ | .769/.688/.674 |
| `BiKDA` (converged 4,000 steps, 131M nt) | $1.321 \pm .014$ | $.675 \pm .172$ | $.520 \pm .219$ | $.095 \pm .108$ | .738/.668/.648 |
| `Ortho-Unsup` (converged 4,000 steps) | $1.350 \pm .001$ | $.119 \pm .025$ | $.0034 \pm .0004$ | $.828 \pm .024$ | **.811**/**.778**/**.777** |
| `BiKDA` (400-step scratch, random init) | $1.357 \pm .001$ | $.643 \pm .166$ | $.445 \pm .228$ | $.039 \pm .016$ | .743/.672/.655 |
| `Bi-GLA` (400-step scratch, additive) | $1.375 \pm .003$ | $.524 \pm .025$ | $.342 \pm .020$ | $.002 \pm .001$ | .768/.734/.759 |
| `Ortho-Unsup` (400-step scratch) | $1.362 \pm .002$ | $.148 \pm .036$ | $.0043 \pm .0007$ | $.802 \pm .056$ | .820/.777/.761 |
| Learned router (unweighted, unforced) | $1.352 \pm .000$ | $.088 \pm .013$ | $.0173 \pm .0031$ | .035/.023 | .736/.675/.728 |
| Learned router ($\beta$-weighted, unforced) | $1.354 \pm .002$ | $.102 \pm .025$ | $.0191 \pm .0026$ | .357/.157 | .735/.673/.691 |
| Learned router (train-cCRE + $\beta$-w., unforced) | $1.357 \pm .001$ | $.106 \pm .014$ | $.0178 \pm .0013$ | .460/.048 | .786/.754/.756 |

| Shared-vocab (3 seeds) | $L = 512$ | $L = 2{,}048$ | $L = 8{,}192$ | Dyn. rank ($M = 32/40$) | Closed-loop `Strict10` |
|---|---|---|---|---|---|
| `Delta` / `EMA` | 2.1/14.6% | 1.2/14.2% | 1.2/9.2% | Fixed $K = 16$: .562/.512 | `EMA` T1: $-.044 \rightarrow -.020$ |
| `Foc` / `Ortho` | 99.7/99.7% | 100/100% | 92.7/99.8% | Fixed $K = 24$: .625/.579 | `BiKDA` AUC: $.794 \rightarrow .814$ |
| `GLA+NonOrtho` | $98.0 \pm .2\%$ | $66.6 \pm 4.2\%$ | $5.7 \pm 4.1\%$ | Dynamic: .691/.654 | Conf. 667: $.850 \rightarrow .865$ |
| `GLA+Ortho` | $99.7 \pm .3\%$ | $99.8 \pm .2\%$ | $99.8 \pm .3\%$ | Gain $+.075$ at $M = 40$ | Cross-dom. $r = .31$–$.32$ |

**Supplementary Table 19. Strict blind single-sequence ($B = 1$) $2 \times 2$ factorial ablation separating orthogonal memory partitioning from readout geometry.** Three seeds per arm ($n = 9$ H100 runs; maximum write-budget error $1.49 \times 10^{-8}$; zero write locking or coordinate forcing). Evaluates held-out Feng et al. (2025) candidate causal eQTLs ($n = 221$) from 2 kb to 131 kb and five-cell ENCODE CRISPRi ($n = 212$, 256-bp enhancer silencing) under both window mean-pooling and target-site recurrent transport readout.

| Memory arm $\times$ Readout (3 seeds, $B = 1$) | Feng 2 kb | Feng 8 kb | Feng 32 kb | Feng 131 kb | 5-Cell CRISPRi ($n = 212$) |
|---|---|---|---|---|---|
| `BiKDA` $\times$ Window mean-pool | $.533 \pm .065$ | $.521 \pm .055$ | $.533 \pm .060$ | $.534 \pm .051$ | $.695 \pm .026$ |
| `BiKDA` $\times$ Target-site transport | $.538 \pm .036$ | $.543 \pm .033$ | $.548 \pm .025$ | $.530 \pm .041$ | $.716 \pm .025$ |
| `Sym-Ortho` $\times$ Window mean-pool | $.553 \pm .041$ | $.589 \pm .035$ | $.608 \pm .031$ | $.606 \pm .018$ | $.692 \pm .018$ |
| `Sym-Ortho` $\times$ Target-site transport | $.541 \pm .036$ | $.543 \pm .033$ | $.546 \pm .043$ | $.550 \pm .048$ | $.719 \pm .012$ |
| `Asym-Ortho` $\times$ Window mean-pool | $.567 \pm .087$ | $.611 \pm .032$ | $.625 \pm .032$ | $\mathbf{.632 \pm .035}$ | $.707 \pm .007$ |
| `Asym-Ortho` $\times$ Target-site transport | $\mathbf{.612 \pm .047}$ | $\mathbf{.632 \pm .039}$ | $\mathbf{.630 \pm .045}$ | $\mathbf{.628 \pm .050}$ | $\mathbf{.730 \pm .008}$ |

**Supplementary Table 20. Full-sequence neural $3 \times 2$ transplant onto frozen Caduceus-Ph-131k versus randomly initialized Caduceus and no-backbone controls (zero surrogates).** Each arm trains an identical 2-layer 64-dimensional delta memory head (2.24M parameters, matched write budget $\bar{\beta} = 0.01793$, 1,200 steps on train_13) over full-length hidden states without 64-bp crops or analytic decay formulas. Reports held-out chr20–21 key spectrum and 7.7-kb survival, held-out CRISPRi AUROC (chr7–10 all, 1:1 distance-matched, standard holdout, and Fulco $n = 142$), and strict zero-shot $B = 1$ five-cell transport AUROC ($n = 212$; raw frozen Caduceus alone scores 0.425).

| Backbone × 2-Layer 64d Head | $\lambda_1/\hat{c}_{\text{cross}}$ | 7.7-kb Surv. | chr7–10 All / DM | Std Holdout | Fulco 142 | $B = 1$ 5-Cell Transp. |
| --- | --- | --- | --- | --- | --- | --- |
| Pretrained Caduceus × Non-Ortho | .766/.649 | .0051 | .749/.601 | **.724** | **.728** | .380 |
| Pretrained Caduceus × Ortho | **.046**/**.0018** | **.6921** | **.750**/.632 | .710 | .702 | .496 |
| Random Caduceus × Non-Ortho | .602/.432 | .0244 | .681/.622 | .550 | .522 | .548 |
| Random Caduceus × Ortho | .065/.0021 | .7117 | .747/.643 | .634 | .609 | .588 |
| No Backbone (1-hot) × Non-Ortho | .502/.316 | .0315 | .615/.547 | .564 | .516 | **.612** |
| No Backbone (1-hot) × Ortho | .056/.0018 | .6985 | .747/**.705** | .615 | .509 | .594 |

**Supplementary Table 21. Ab initio parameter scaling across 32M, 300M, and 1.01B parameters trained from scratch on GRCh38 `train_13`.** 32M models ($n = 3$ seeds, 4,000 steps, 131M tokens, $L = 4{,}096$); 300M models ($n = 2$ seeds, 16 layers, $d = 1{,}024, H = 16, K = 64$, 2,600 steps, 2.05B tokens, $L = 8{,}192$); 1.01B models ($n = 2$ seeds, 24 layers, $d = 1{,}536, H = 24, K = 64$, 4,000 steps, 2.10B tokens, $L = 8{,}192$ with Hopper Triton `chunk_kda` kernels). Standard unpartitioned `BiKDA` collapses further into a directional cone as scale increases ($\lambda_1 : 0.675 \to 0.825 \to 0.882$), whereas `OrthoDNA-Unsup` and `OrthoDNA` eliminate collapse natively and preserve 7–9× higher 246-kb survival. At this $\sim 2.1$ tokens-per-parameter budget, `OrthoDNA-1B` exhibits modest seed-to-seed variance (two-seed mean MLM CE 1.260 $[1.271, 1.249]$, mean 246-kb survival 0.162 $[0.111, 0.212]$) and lower unforced Fulco tiling than `OrthoDNA-Unsup-1B` (0.641 versus 0.809) because the learned 1-bp cCRE router is still converging whereas the deterministic 65-bp sequence-novelty signal immediately captures 256-bp CRISPRi enhancer blocks.

| Scale & Model (Seeds) | Val MLM CE | $\lambda_1(M_{\text{int}})$ | $\hat{c}_{\text{cross}}$ (f) | 7.7-kb Surv. | 246-kb Surv. | Fulco 142 | $B = 1$ 5-Cell | Unbroken-570 $B = 1$ |
| --- | --- | --- | --- | --- | --- | --- | --- | --- |
| 32M `BiKDA` ($n = 3$) | 1.321 | $.675 \pm .172$ | .520 | .095 | – | .647 | .409 | – |
| 32M `OrthoDNA-Unsup` ($n = 3$) | 1.350 | **$.119 \pm .025$** | **.0034** | **.828** | – | **.777** | **.642** | – |
| 300M `BiKDA` (S42 / S43) | 1.260/1.256 | .788/.861 | .601/.766 | .163/.123 | .050/.025 | .484/.540 | .526/.516 | .453/.451 |
| 300M `OrthoDNA-Unsup` | 1.268/1.261 | .112/.110 | **.0023**/**.0020** | **.768**/**.818** | **.144**/**.177** | **.791**/.548 | .539/**.591** | .505/.469 |
| 300M `OrthoDNA` (cCRE) | **1.257**/**1.253** | **.046**/**.048** | .0089/.0091 | .618/.734 | .099/.125 | .701/.584 | .555/.552 | **.521**/**.500** |
| 1.01B `BiKDA` (S42 / S43) | 1.270/1.269 | .826/.938 | .703/.886 | .140/.054 | .032/.024 | .662/.716 | .542/.514 | .470/.501 |
| 1.01B `OrthoDNA-Unsup` | 1.264/1.265 | .122/.138 | **.0025**/**.0028** | **.835**/**.832** | **.215**/**.203** | **.778**/**.839** | **.623**/.513 | .461/.477 |
| 1.01B `OrthoDNA` (cCRE) | 1.271/**1.249** | **.062**/**.044** | .0093/.0086 | .642/.791 | .111/**.212** | .625/.657 | .560/.481 | .493/**.572** |

**Supplementary Table 22. Direct H100 evaluation of pretrained AlphaGenome 1 (`google/alphagenome-all-folds`, 450.45M parameters) and held-out $> 100$-kb clinical disease loci.** Top: AlphaGenome 1 (distilled across all four GRCh38 genomic folds plus mouse; distinct from the newly released single-cell AlphaGenome 2 preprint, which was not directly benchmarked) evaluated zero-shot on our held-out GRCh38 spans across 524-kb and 1-Mb windows (CAGE max/L2 across 546 tracks, RNA-seq max/L2 across 667 tracks, DNase at TSS and at variant across 305 tracks); by contrast, all benchmark OrthoDNA checkpoints trained strictly on 13 GRCh38 autosomes so all evaluated chromosomes were unseen. Bottom: three-seed 12-layer unbroken-span perturbation $\|\Delta t_{\text{accum}}\|_2$ and five-gene Top-1 ranking on strictly held-out $> 100$-kb disease loci.

| AlphaGenome 1 (450.45M) Cohort | Window | CAGE TSS max | RNA TSS max | DNase TSS L2 | DNase Var L2 | `OrthoDNA` (seq / +chr) |
|---|---|---|---|---|---|---|
| Feng candidate causal eQTL ($n = 221$) | 16k–1M | **.777**–**.787** | .734–.779 (L2) | – | .748–.753 | .73 ($B = 1$: .63) |
| 5-Cell CRISPRi ($n = 212$) | 524 kb | .789 (.741 eq.) | .746 (.740 eq.) | .707 | .526 | **.78**/**.84** (unseen **.85**/**.97**) |
| chr7–10 SuSiE 0–2 kb (134) | 524 kb | **.776** | .775 | .723 | .738 | .68/.69 |
| chr7–10 SuSiE 2–10 kb (200) | 524 kb | **.652** | .666 | .657 | .671 | .56/.62 |
| chr7–10 SuSiE 10–250 kb (600) | 524 kb | .604–.645 | .494–.578 | .551–.671 | .586–.746 | .59/.63 |
| chr7–10 SuSiE 250–500 kb (202) | 1.05 Mb | .466 | .523 | .406 | .618 | **.58**/**.62** |
| chr7–10 SuSiE 500k–1 Mb (196) | 1.05 Mb | .520 | .492 | .487 | .653 | **.58**/**.64** |
| Unbroken-570 Immune/Cardiac (570) | 524 kb | .518 (100k: .454) | .589 (100k: .580) | .504 | .679 | **.623**/**.662** |
| Held-Out $> 100$-kb Disease Locus | Split / Dist. | `BiKDA` $\|\Delta t\|$ | `Sym-readout` | `OrthoDNA` $\|\Delta t\|$ | Bypassed Gene | Top-1 Gene (`OrthoDNA`) |
| `chr8` 8q24 `rs6983267` → *MYC* | Fresh / 334.4 kb | .142 | .015 | **.871** (6.1×) | *POU5F1B* (13.2 kb) | ***MYC*** (seq & +chr) |
| `chr10` Atrial → *BMPR1A* | Fresh / 112.0 kb | .138 | .020 | **1.389** (10.1×) | *MMRN2/SNCG* (89 kb) | ***BMPR1A*** (seq & +chr) |
| `chr17` LV → *RASD1* | Std / 119.2 kb | .122 | .016 | **1.002** (8.2×) | *NT5M/MED9* (74 kb) | *NT5M/COPS3* (miss) |

**Supplementary Table 23. Frozen out-of-sample predictive interference diagnostic (`Strict10`, `PureGeom14`, and `FullMech14`) across held-out ($n = 1{,}124$, 400 gene clusters) and confirmatory ($n = 667$) CRISPRi cohorts.** Predictors were fitted exclusively on development records ($n = 2{,}018$) using baseline-only (`BiKDA` / `Focal-gate`) features and evaluated frozen on per-locus paired Brier ($\Delta$Brier) and log-loss ($\Delta\ell$) benefit of `OrthoDNA-Unsup` over `Focal-gate` and `EMA-Bank`, under both class-balanced Platt calibration ($w_1 = 3.2444, w_0 = 0.5911$) and unweighted prevalence calibration ($w_1 = w_0 = 1.0$). Values report Pearson $r$ [1,000-draw gene-cluster bootstrap 95% CI], Spearman $\rho$, and high-minus-low tertile spread against the simpler distance-plus-local baseline (`Simple`).

| Feature tier, calibration & target | Split ($n$) | Pearson $r$ [95% CI] | Spearman $\rho$ | High−Low spread | `Simple` $r$ |
|---|---|---|---|---|---|
| `Strict10` (bal.) $\Delta$Brier vs. `Focal-gate` | Held-out (1,124) | 0.3281 [0.242, 0.414] | 0.3184 | +0.1276 | 0.2219 |
| `Strict10` (bal.) $\Delta\ell$ vs. `Focal-gate` | Held-out (1,124) | 0.3558 [0.265, 0.441] | 0.3309 | +0.3493 | 0.2573 |
| `Strict10` (bal.) $\Delta$Brier vs. `EMA-Bank` | Held-out (1,124) | 0.3455 [0.265, 0.420] | 0.3160 | +0.1558 | 0.2509 |
| `Strict10` (bal.) $\Delta\ell$ vs. `EMA-Bank` | Held-out (1,124) | **0.3740** [0.290, 0.454] | 0.3245 | +0.4133 | 0.2839 |
| `Strict10` (bal.) $\Delta$Brier vs. `Focal` / `EMA` | Confirmatory (667) | 0.1693/0.1861 | 0.216/0.196 | +0.048/+0.060 | 0.069/0.094 |
| `Strict10` (bal.) $\Delta\ell$ vs. `Focal` / `EMA` | Confirmatory (667) | 0.1638/0.2236 | 0.279/0.258 | +0.134/+0.176 | 0.069/0.108 |
| `PureGeom14` (bal.) $\Delta$Brier vs. `Focal` / `EMA` | Held-out (1,124) | 0.3216/0.3473 | 0.311/0.318 | +0.133/+0.153 | 0.222/0.251 |
| `FullMech14` (bal.) $\Delta$Brier vs. `Focal` / `EMA` | Held-out (1,124) | 0.3438/0.3409 | 0.405/0.312 | +0.142/+0.151 | 0.222/0.251 |
| `FullMech14` (bal.) $\Delta$Brier vs. `Focal` | Confirmatory (667) | **0.4798** [0.299, 0.663] | **0.7053** | +0.1288 | 0.0690 |
| `Strict10` (unweighted) $\Delta$Brier vs. `Focal` | Held-out (1,124) | 0.1999 [0.075, 0.314] | 0.0796 | +0.0363 | 0.1697 |
| `Strict10` (unweighted) $\Delta$Brier vs. `EMA` | Held-out (1,124) | 0.2267 [0.107, 0.345] | 0.1200 | +0.0382 | 0.1909 |

**Supplementary Table 24. Companion full-GRCh38 deployment checkpoints (`OrthoDNA-Full`) trained across all 23 chromosomes (chr1–22, X; 3.03 Gb, 3.15B tokens each with 50% reverse-complement augmentation).** These companion deployment checkpoints mirror AlphaGenome 1's fold-specific versus all-folds convention and are designed for downstream biobank and clinical variant scoring (e.g. UK Biobank and *All of Us*); all manuscript benchmarks, figures and tables use the 13-autosome `OrthoDNA-Bench` checkpoints strictly held out from test chromosomes. Accompanying full-genome 32-track functional router (`func32_gate_all_grch38.pt`, 16,100 ENCODE sites across 23 chromosomes, zero eQTL labels) reaches 0.7412 mean 32-track AUROC, 0.7568 cCRE AUROC and 0.7706 CTCF AUROC on 2,300 disjoint sites.

| `OrthoDNA-Full` Model (all 23 chroms) | Params | MLM CE | $\lambda_1(M_{\text{int}})$ | $\hat{c}_{\text{cross}}$ | $\bar{\beta}$ | 7.7-kb Surv. | 246-kb Surv. |
|---|---|---|---|---|---|---|---|
| `OrthoDNA-57M-Full` (12L, $K = 64$) | 56.61M | 1.2533 | **0.0437** | 0.0114 | 0.017931 | 0.7208 | 0.1290 |
| `OrthoDNA-300M-Full` (16L, $K = 64$) | 299.83M | 1.2574 | 0.0441 | 0.0098 | 0.017931 | **0.8110** | **0.2241** |
| `OrthoDNA-1B-Full` (24L, $K = 64$) | 1,005.65M | **1.2516** | 0.0572 | 0.0102 | 0.017931 | 0.7808 | 0.1908 |
| `OrthoDNA-Unsup-1B-Full` (24L, 0 labels) | 1,005.21M | 1.2649 | 0.0814 | **0.0019** | 0.017930 | 0.8081 | 0.1563 |

### 3 Supplementary Figures

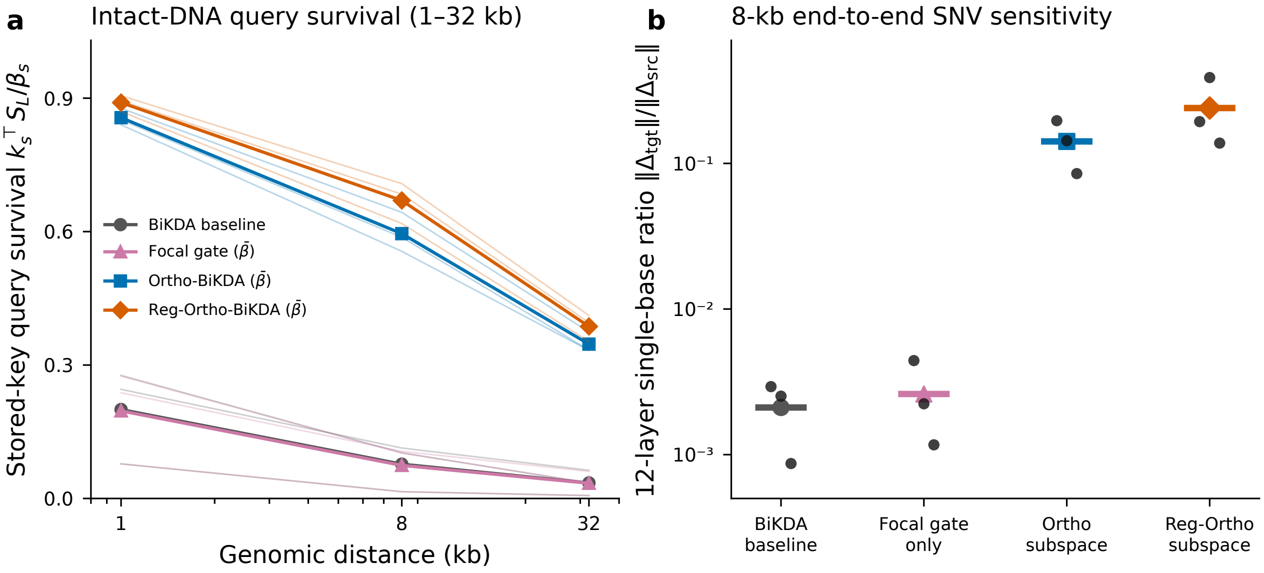


**Supplementary Fig. 1. Intact-DNA query survival ($1$–$32$ kb) and 12-layer single-base sensitivity ($8$ kb) at matched write budget ($\bar{\beta} = 0.01793$). a**, Stored-key query survival $k_s^\top S_L/\beta_s$ across 32 intact human genomic windows on chr20–21 at 1, 8, and 32 kb ($n = 3$ seeds per arm). **b**, Twelve-layer single-base perturbation ratio $\|\Delta h_{\text{target}}\|_2/\|\Delta h_{\text{source}}\|_2$ across eight 8-kb windows.

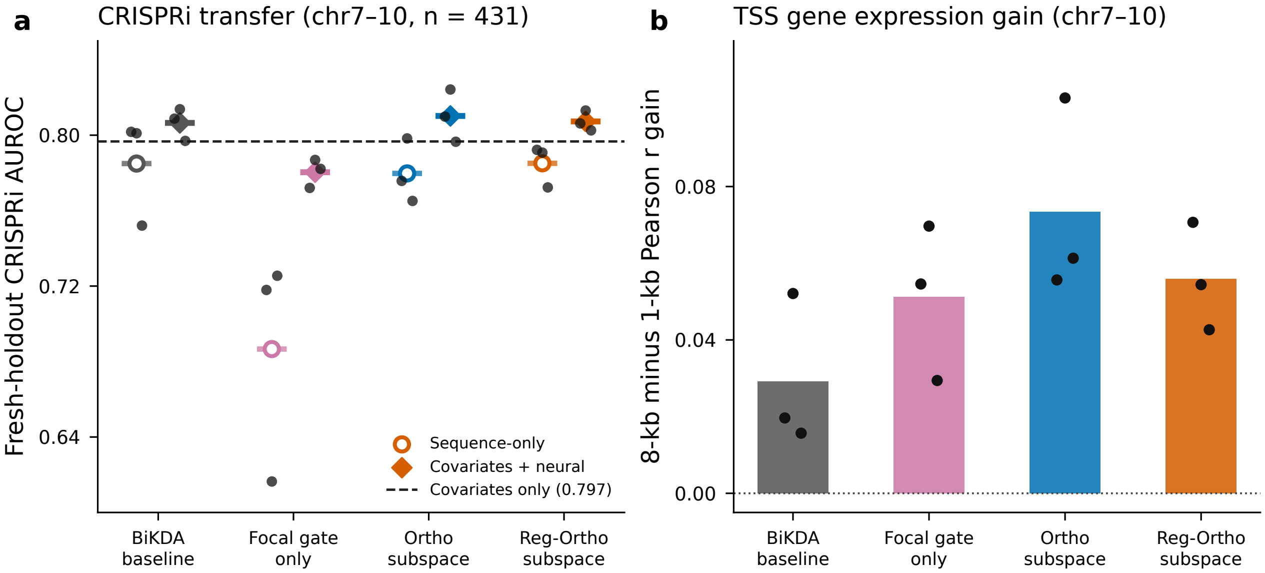


**Supplementary Fig. 2. Biological evaluation on held-out chromosomes (chr7–10) at 8-kb continuation. a**, ENCODE CRISPRi enhancer–promoter AUROC on chr7–10 ($n = 431$ pairs, 90 positives, 158 gene clusters) for sequence-only neural probes (open circles with mean ticks) and validation-calibrated stacking with genomic covariates (filled diamonds; dashed line shows covariates alone). **b**, Long-range context gain (8-kb minus 1-kb Pearson $r$) on TSS-centered gene expression ($n = 320$ held-out protein-coding genes on chr7–10).

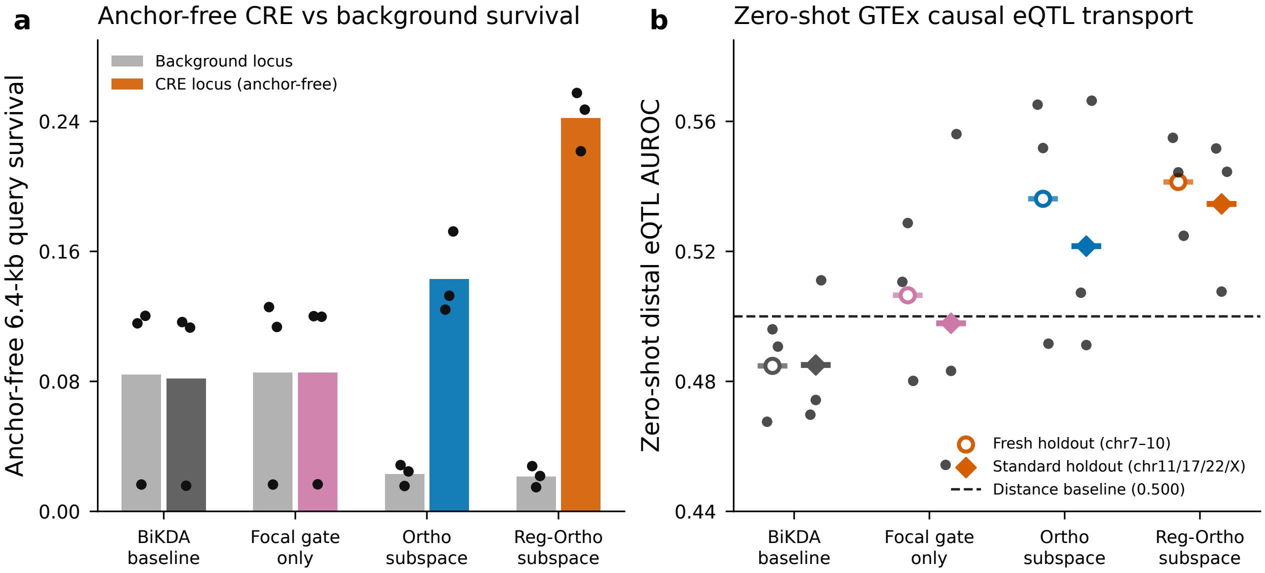



**Supplementary Fig. 3. Anchor-free cis-regulatory routing and proximal-to-mid-range GTEx candidate causal eQTL transport. a**, Anchor-free 6.4-kb stored-key query survival on held-out chr20–21 windows for perturbations placed in annotated ENCODE cis-regulatory elements (colored bars) versus background DNA (gray bars). **b**, Zero-shot GTEx candidate causal eQTL AUROC (1.0–7.6 kb, 1:1 distance-matched; dashed line marks the 0.500 distance baseline) on chr7–10 ($n = 400$; open circles) and chr11, 17, 22, X ($n = 400$; filled diamonds).

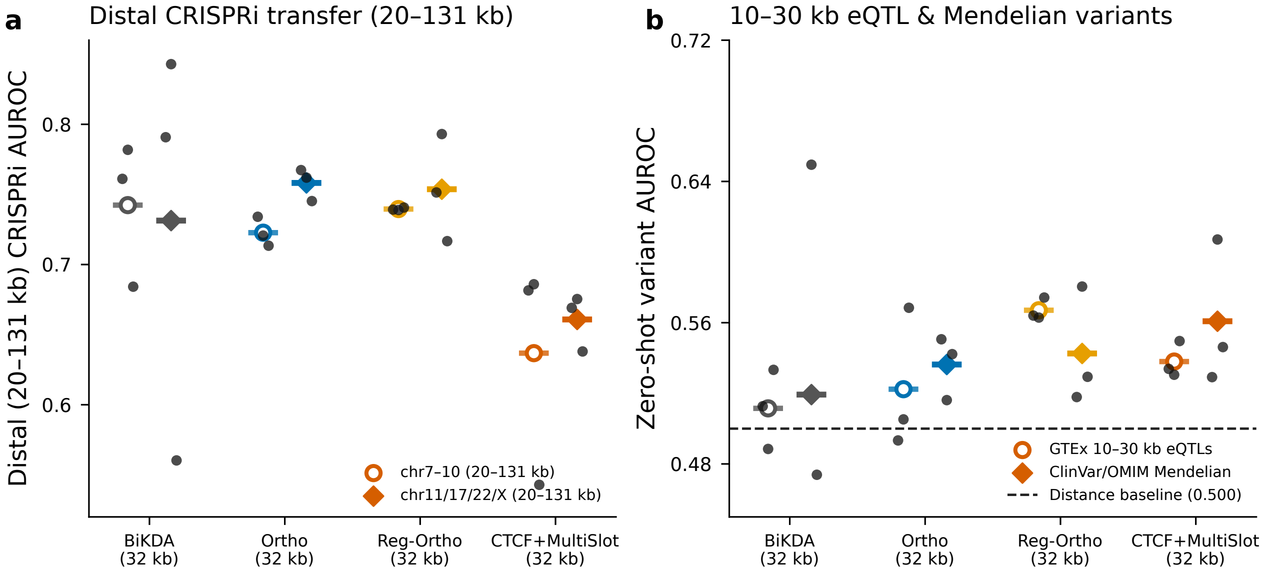



**Supplementary Fig. 4. 32-kb (**$32{,}768$**-bp) continuation summary across three seeds per arm (**$n = 12$ **runs). a**, Distal (20–131 kb) ENCODE CRISPRi enhancer–promoter AUROC on held-out chr7–10 (open circles) and chr11, 17, 22, X (filled diamonds). **b**, Zero-shot variant AUROC on 1:1 distance-matched 10–30 kb GTEx SuSiE candidate causal eQTLs (1,360 variants; open circles) and 0.5–31 kb ClinVar/OMIM Mendelian non-coding variants (288 variants across 48 loci; filled diamonds; dashed line marks the 0.500 baseline).

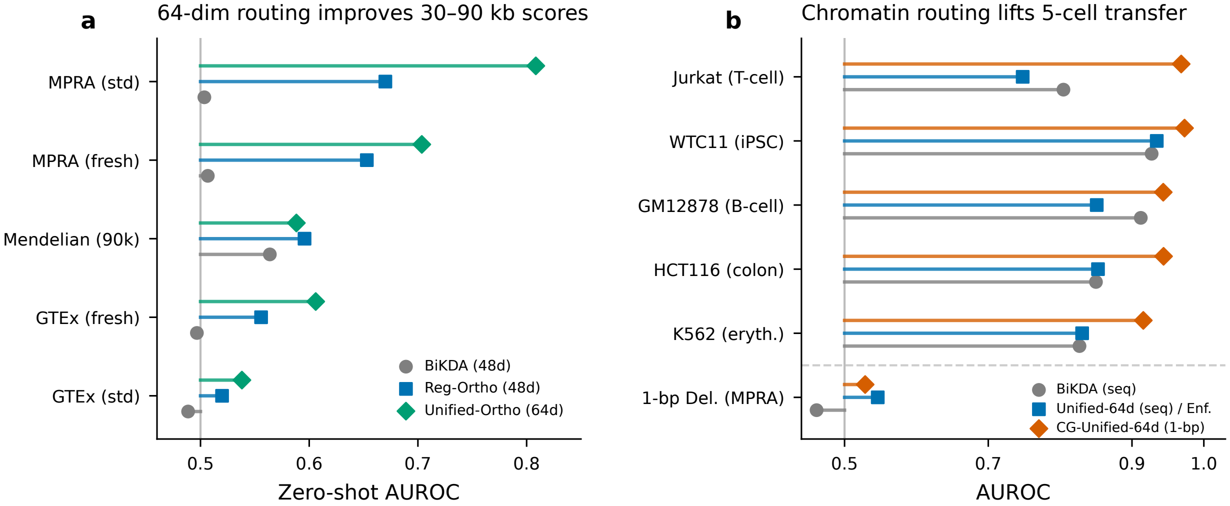


**Supplementary Fig. 5. Unified 64-dimensional ($24 \oplus 16 \oplus 24$) routing, cross-cell-type enhancer–promoter transfer, and 1-bp deletion resolution.** **a**, Zero-shot AUROC of 48-dimensional `BiKDA` and `Reg-Ortho-BiKDA` versus 64-dimensional `Unified-Ortho-BiKDA` across 30–90 kb GTEx candidate causal eQTLs, 0.5–90 kb ClinVar/OMIM Mendelian variants, and 30–90 kb Kircher/CAGI5 MPRA cohorts. **b**, Held-out enhancer–promoter AUROC across five human cell types (K562, HCT116, GM12878, WTC11 iPSC, and Jurkat T cells) and unfiltered within-element 1-bp deletions in Kircher MPRA on held-out chromosomes ($n = 148$ deletions across 74 matched pairs).

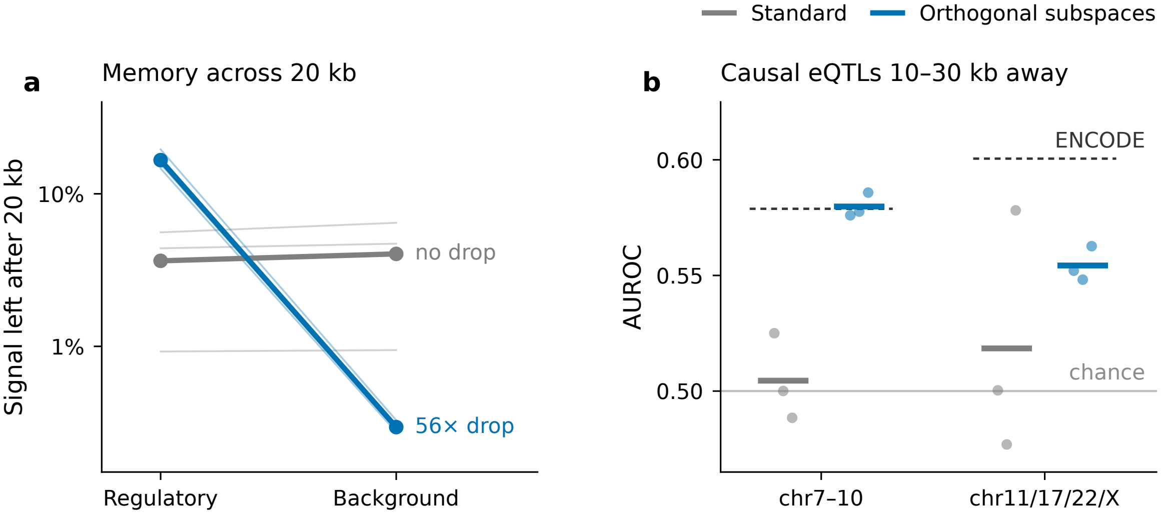


**Supplementary Fig. 6. Standard versus orthogonal subspaces at 32 kb.** **a**, Anchor-free signal remaining after 20.5 kb on held-out chr20–21 windows for perturbations in annotated cis-regulatory elements versus background DNA ($56.3\times$ selectivity in `Reg-Ortho-32kb` versus $1.03\times$ in `BiKDA-32kb`). **b**, Zero-shot AUROC on 10–30 kb fine-mapped GTEx candidate causal eQTLs versus 1:1 distance-matched controls on chr7–10 and chr11, 17, 22, X compared against measured ENCODE DNase $\cap$ TFBS overlap.

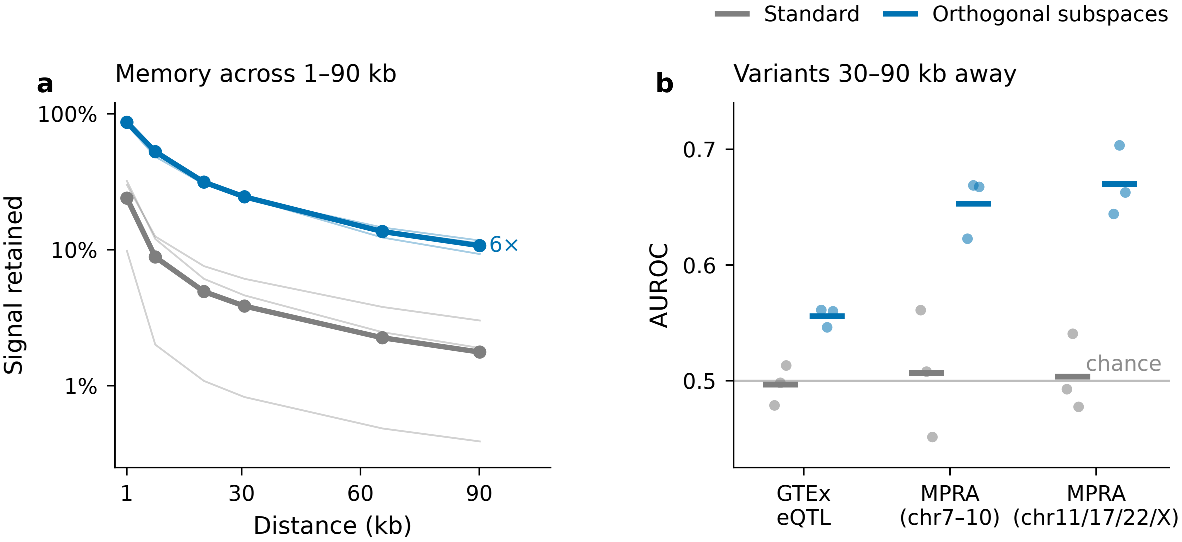


**Supplementary Fig. 7. Standard versus orthogonal subspaces at 100 kb (**98,304 **bp). a**, Stored-key query survival across 1–90.1 kb on held-out chr20–21 windows (6.1× higher survival at 90.1 kb in `Reg-Ortho-100kb`). **b**, Zero-shot AUROC on 30–90 kb 1:1 distance-matched GTEx candidate causal eQTLs and Kircher/CAGI5 saturation mutagenesis MPRA variants on held-out chromosomes.

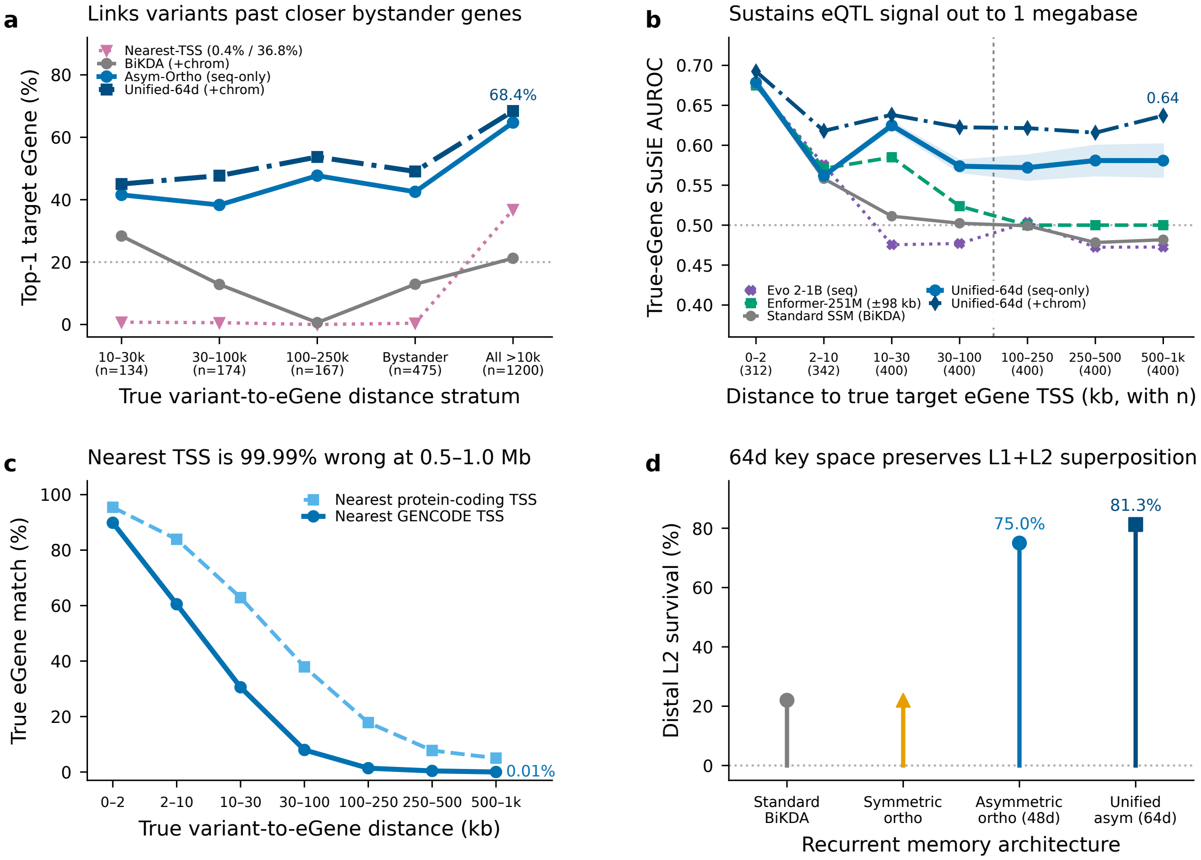



**Supplementary Fig. 8. Target-gene (V2G) linking, 7-bin megabase (**0–1,000 **kb) distance-decay, nearest-TSS decay, and multi-enhancer superposition.** **a**, Five-candidate target-eGene Top-1 recall on 475 held-out bulk GTEx bystander-misassigned loci ($n = 134$ at 10–30 kb, $n = 174$ at 30–100 kb, $n = 167$ at 100–250 kb) and across all unfiltered $> 10$-kb bulk GTEx loci ($n = 1{,}200$). **b**, Seven-bin (0–1,000 kb) SuSiE candidate causal eQTL AUROC across 2,654 held-out 1:1 distance-matched pairs ($n = 312$ at 0–2 kb, $n = 342$ at 2–10 kb, and $n = 400$ per bin across 10–30, 30–100, 100–250, 250–500, and 500–1,000 kb), comparing sequence-only and chromatin-conditioned `OrthoDNA` (`Unified-64d-Asym`) with Enformer-251M and Evo 2-1B (complementing the chr7–10 Evo 2-7B and AlphaGenome 1 comparison in main Fig. 5b). **c**, Empirical rate at which the nearest GENCODE TSS or nearest protein-coding TSS matches the regulated eGene from 0–2 kb to 500–1,000 kb. **d**, Multi-enhancer ($L_1 + L_2$) distal signal retention and vector-sum cosine similarity in 4-sequence 12-layer forward passes when a proximal variant co-activates with a distal variant.

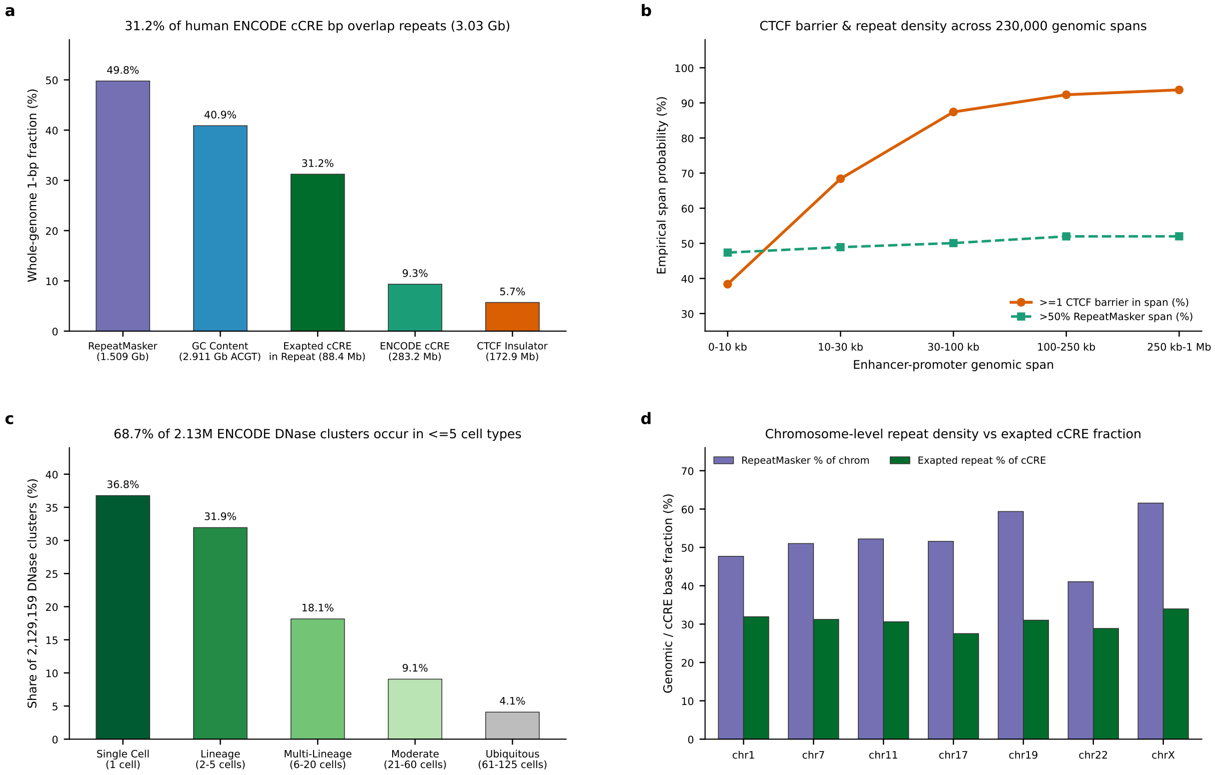


**Supplementary Fig. 9. Whole-genome $3.03$-Gb 1-bp ENCODE cCRE, CTCF, and RepeatMasker census and 125-cell DNase breadth.** **a**, Genome-wide 1-bp coverage across chr1–22, X (3,031,042,417 bp) for RepeatMasker repeats (49.77%, 1.509 Gb), GC content (40.88%), ENCODE cCREs (9.34%, 283.2 Mb), CTCF insulators (5.70%, 172.9 Mb), and ENCODE cCRE nucleotides overlapping repeats (31.23%, 88.44 Mb). **b**, Empirical probability that an enhancer–promoter span crosses $\geq 1$ CTCF barrier (38.37% at 0–10 kb to 93.70% at 250 kb–1 Mb) or contains $> 50\%$ RepeatMasker sequence across 230,000 spans. **c**, Cell-type breadth distribution across 2,129,159 ENCODE DNase I clusters (125 cell types), with 68.71% active in $\leq 5$ cell types (36.77% in a single cell type). **d**, Per-chromosome RepeatMasker coverage versus fraction of ENCODE cCRE nucleotides inside repeats.
